# AnchorMap preserves neighborhoods and global relationships in biological data

**DOI:** 10.64898/2026.12.20.775673

**Authors:** Jacob Gildenblat, Jens Pahnke

## Abstract

Dimensionality reduction is widely used to visualize biological data, yet published critiques show that maps can separate cell types or populations while misrepresenting relationships between them. We introduce AnchorMap, which combines a t-SNE neighborhood objective with distance constraints from random landmarks and multiscale cluster means. We review 25 published concerns about dimensionality reduction and evaluate how far AnchorMap addresses them across 36 biological datasets. Across 33 datasets with sufficient groups, mean correlation of intergroup distances increases from 0.62 for t-SNE to 0.87 for AnchorMap. The maps better preserve relationships between biological groups, which we show on literature examples from human ancestry to brain cells. On 71 public datasets, AnchorMap has the highest mean local and global scores of 13 methods compared: neighbor retention and distance correlation. AnchorMap helps researchers see both distinct biological groups and their relationships, while our evaluation identifies which interpretations the maps can support.

**Teaser:** AnchorMap improves distances between biological groups while retaining local neighborhoods.

## Introduction

A map of cells invites two questions: which cells are alike, and how are the groups related? The first concerns local neighborhoods; the second concerns global structure. Both matter when comparing cell types, following developmental states or interpreting genetic variation. Yet a map that separates individual types can still misrepresent the relationships between them. Readers naturally interpret proximity, separation and apparent bridges even when the embedding objective does not directly preserve those features.

This mismatch has prompted a sustained debate about dimensionality reduction in biology. t-SNE and UMAP emphasize neighborhoods and can reveal biologically informative groups, but distances between well-separated groups need not reflect their distances in the input data (*1,2,3*). Chari and Pachter illustrated the problem by forcing single-cell data into an elephant-shaped embedding that matched or exceeded t-SNE and UMAP on selected distance-based scores (*4*). Lause, Berens and Kobak showed that these scores miss the neighborhood and cell-type preservation that make the conventional maps useful (*5*). Together, these studies motivate a constructive question: can a map preserve more of the relationships between groups while retaining the local information that makes it useful?

### Local and global structure

A map can be right in two ways. It preserves *local* structure if points that are close in the data are close on the map: a cell lies among cells of its own type, and a rare type forms a group of its own. It preserves *global* structure if the arrangement at long range is right as well: related types lie near each other, unrelated types lie far apart, and larger families can be recognized.

One can be had without the other. A map may draw every cell type as a clean island and scatter the islands at random; the types are then visible, but not how they are related. Conversely, the first two principal components often place the major classes correctly and pile dozens of types on top of each other within them. On the biological datasets below, t-SNE keeps 0.37 of the ten nearest neighbors and principal components 0.11, whereas the correlation of group distances is 0.62 for t-SNE and 0.80 for principal components. Biology needs both: the types, and the lineage, hierarchy or geography that connects them.

Each kind of structure has its own measures. Local structure is measured by the share of each point’s nearest neighbors that remain its nearest neighbors on the map, also in a version corrected for chance (LCMC) (*6*). Trustworthiness asks whether neighbors on the map are true neighbors, and continuity whether true neighbors have stayed together (*7*). Global structure is measured by comparing distances: between random pairs of points, as in the diagram introduced by Shepard and used by Kruskal (*8*); between the means of known groups (*4, 3, 9*); or along the data, from neighbor to neighbor, as in DEMaP (*10*). No single number covers both, so we report a local and a global measure beside the main maps.

### From principal components to anchored maps

Let *x*_1_, …, *x_n_* be the data and *y*_1_, …, *y_n_* their positions on the map. Principal component analysis (PCA) (*11, 12*) projects the data on the directions of greatest variance. Multidimensional scaling (*8*) targets the pairwise distances, and Isomap (*13*) the distances along a neighborhood graph. The large distances dominate these objectives, and small neighborhoods are easily superimposed in two dimensions.

t-SNE (*14*) (for fast versions see (*15, 16*)) starts from the neighbors instead. Each point assigns its neighbors a probability *p_ij_* that falls off with distance, and the map is asked to reproduce these probabilities with heavy-tailed affinities,

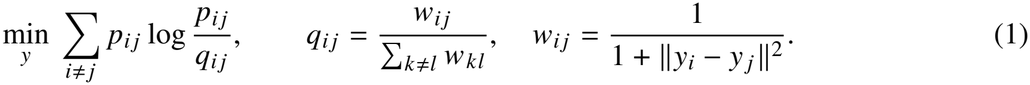

UMAP (*1, 17*) matches a weighted neighbor graph *v_ij_* to *u_ij_* = (1 + *a* || *y_i_* − *y _j_*||^2^*^b^*)^−1^ by a cross-entropy,

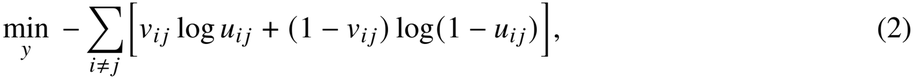

whose second part is estimated from a few random pairs. Attraction is stronger relative to repulsion than in t-SNE, so clusters contract and the space between them grows (*18, 19*). In both methods, two points that are not neighbors mainly repel each other, whether their types differ a little or a lot. The objective therefore says little directly about how far apart two groups should be.

Several methods add this information in part. Starting from principal components carries much of the large-scale order into the map (*3, 20*). TriMap uses triplets of points, PHATE diffusion geometry, UMATO representative hubs and DREAMS a pull toward the principal components (*21, 10, 22, 23*); densMAP addresses the distortion of density (*24*). PaCMAP (*25*) distinguishes near (NB), mid-near (MN) and further (FP) pairs and, with *d̃_ij_* = || *y_i_* − *y _j_* ||^2^+ 1, minimizes

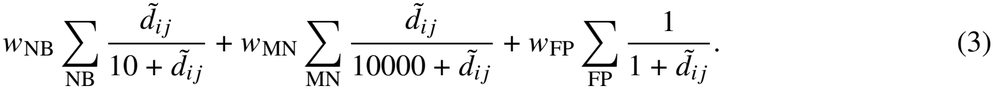

LocalMAP (*26*) continues from there and adjusts the graph during optimization, so that clusters separate more clearly.

In earlier work (*27*) we introduced two objectives that can be added to a map. The landmark Mantel correlation (LMC) asks that the distances from all points to a small set of landmarks *l* correlate between data and map. Multiresolution cluster supervision (MiCS) clusters the data at several resolutions *k* and asks that the cluster *c_i_^(k)^* of a point can be predicted from its map position by a small classifier ℎ*_k_* :

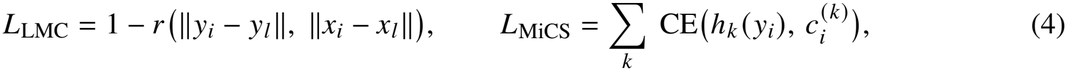

with *r* the Pearson correlation and CE the cross-entropy.

Here we introduce AnchorMap, which couples a t-SNE neighborhood objective to distance constraints at two scales. Random point landmarks constrain the arrangement of individual neighborhoods; means of clusters at several resolutions constrain their larger organization. The method builds on LMC and MiCS, replacing the classifier with correlations of cluster-mean distances and incorporating both constraints into a scalable neighbor embedding. All anchors and cluster assignments are derived from the input features; biological annotations are used for evaluation, not to fit the map.

We review concerns about dimensionality reduction raised in the biomedical literature and translate them into explicit tests of AnchorMap and comparison methods. The collection contains 25 concerns from 23 papers and 36 datasets: 28 associated with published critiques or evaluation tests, and eight additional annotated datasets. We test neighborhood retention, group distances, distance ordering and measures drawn from the cited studies. A separate benchmark covers 71 general datasets. We begin with human population genetics, where geography supplies an interpretable external comparison before introducing the AnchorMap objective. The aim is to improve the fidelity of biological exploration while identifying which visual interpretations remain unsupported.

## Results

Throughout the results, “neighbors kept” denotes the fraction of the ten nearest input neighbors retained on the map; “group distances” denotes the Pearson correlation of intergroup distances in the evaluation reference and on the map. A value of 1 indicates perfect agreement for that measure, not fidelity in every respect. The Methods section defines the reference spaces and the remaining metrics.

### Genomes on a world map

Human population genetics illustrates the distinction between separating groups and preserving their relationships. Diaz-Papkovich and colleagues used 1000 Genomes data to demonstrate UMAP’s utility while cautioning against interpreting large map distances as genetic differences (*28, 29*). In our 3,450-sample representation, t-SNE and UMAP separate populations but differ substantially in their relative placement (Fig. 1, F to H). AnchorMap retains local population structure and more closely reproduces distances between population means: the correlation is 0.94, compared with 0.61 for t-SNE and 0.24 for UMAP. These distances describe the supplied genetic representation; they do not define discrete or homogeneous human groups.

**Figure 1:**
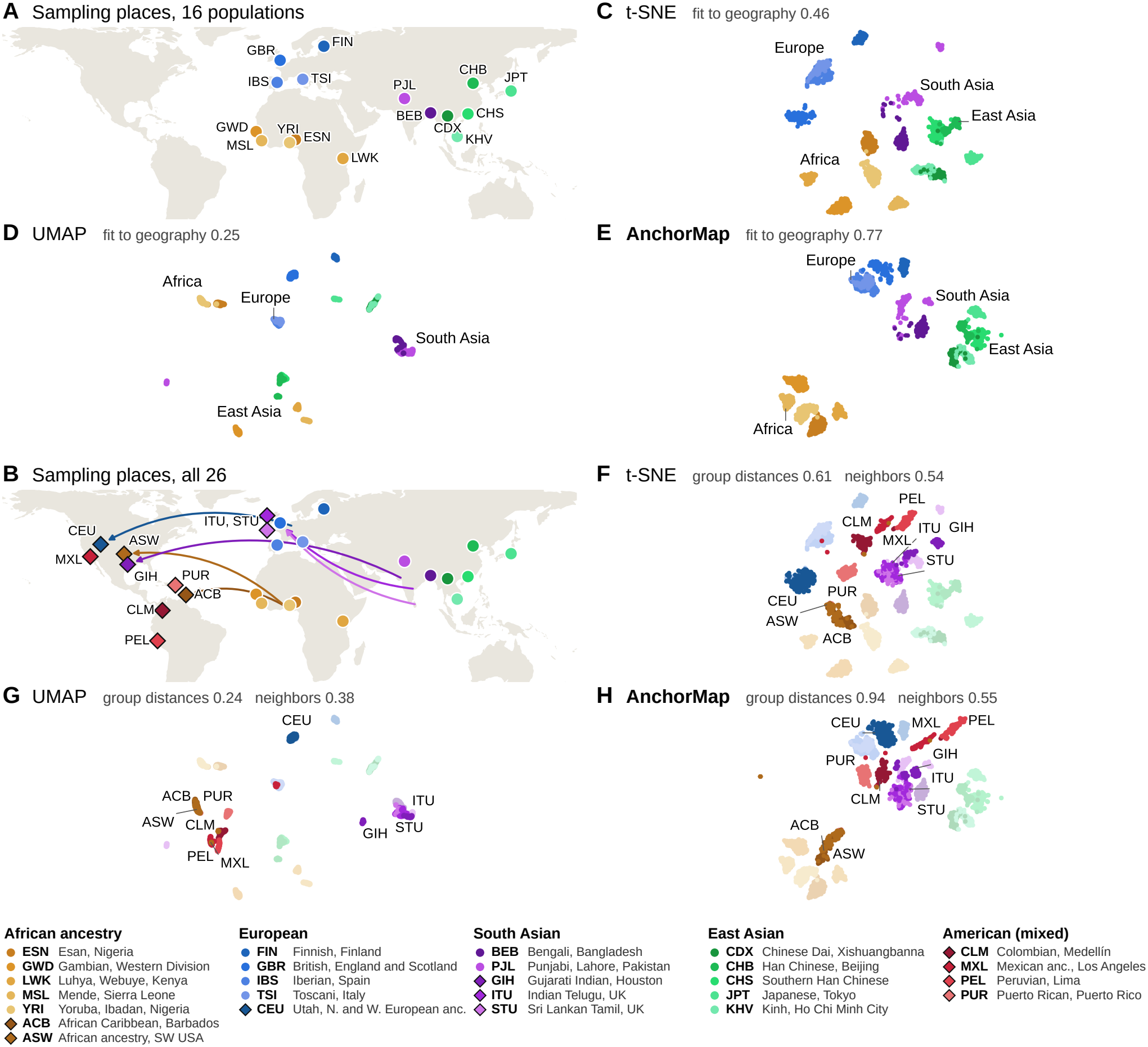
Genetic relationships and geographic concordance. 3,450 people from 26 populations of the 1000 Genomes Project (*29*); the key gives the population codes. Hue shows the continent of ancestry, shade the population. Upper block, the 16 populations sampled in their ancestral region; lower block, all 26. (**A** and **B**) Sampling places. Diamonds mark the ten populations sampled elsewhere or with recent ancestry from several continents; arrows lead from the approximate ancestral region of six of them. (**C** to **E**) Three maps of the genomes. “Fit to geography” is the Spearman correlation between population distances on the map and over the globe. (**F** to **H**) The same maps; the ten are in full color, the 16 pale. Each map was computed once from all genomes, without geographic information, then turned or mirrored as a whole. Coastline from Natural Earth.

Geography provides external metadata that were not used to fit any embedding. Geographic and genetic variation are related at broad scales (*30, 31*), although migration and admixture preclude a one-to-one correspondence. For an illustrative comparison, we selected 16 of the 26 populations, excluding ten for which sampling location is a poor proxy for ancestral geography (Fig. 1, A and C to E; see Methods section). Each map is turned or mirrored as a whole so that its populations lie as close as possible to their directions on the globe. The Spearman correlation between interpopulation map distances and great-circle distances is 0.77 for AnchorMap, 0.46 for t-SNE and 0.25 for UMAP; it is 0.69 for PaCMAP, 0.60 for LocalMAP and 0.73 for two-component PCA. The 15-component input representation yields 0.74. This subset analysis supports geographic concordance, but is not a held-out prediction of location: the orientation of the maps uses all 16 population centers.

The ten excluded populations provide a further test (Fig. 1, B and F to H). Six of them live far from their ancestral region, among them Utah residents of northern and western European ancestry, Gujarati Indians in Houston and African Caribbeans in Barbados. A map of genomes should place them by ancestry and not by address. All methods put each of the six nearest to a population of its ancestral region (LocalMAP in two of three runs). The methods differ in how they arrange the regions. With the six at their sampling places, the correlation with great-circle distance over these 22 populations is 0.47 for AnchorMap, 0.26 for t-SNE and 0.09 for UMAP. With the six at approximate ancestral places, it rises to 0.73, 0.54 and 0.44, against 0.70 in the input representation. The other four populations, from Colombia, Mexico, Peru and Puerto Rico, have recent ancestry from several continents, and the 16 include no Indigenous American reference. On the AnchorMap, Puerto Ricans lie nearest to Iberians, while Mexicans and Peruvians form an arm of their own. Over all 26 sampling places the correlations fall below 0.35 for every method and for the genotype reference, which illustrates the limits of sampling location as a validation target. Movie S1 moves every person from the sampling place to the position on the AnchorMap.

### A neighborhood embedding with anchors at two scales

AnchorMap combines three terms (Fig. 2):

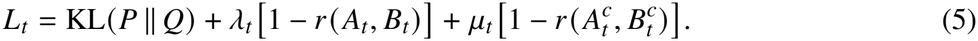

**Figure 2:**
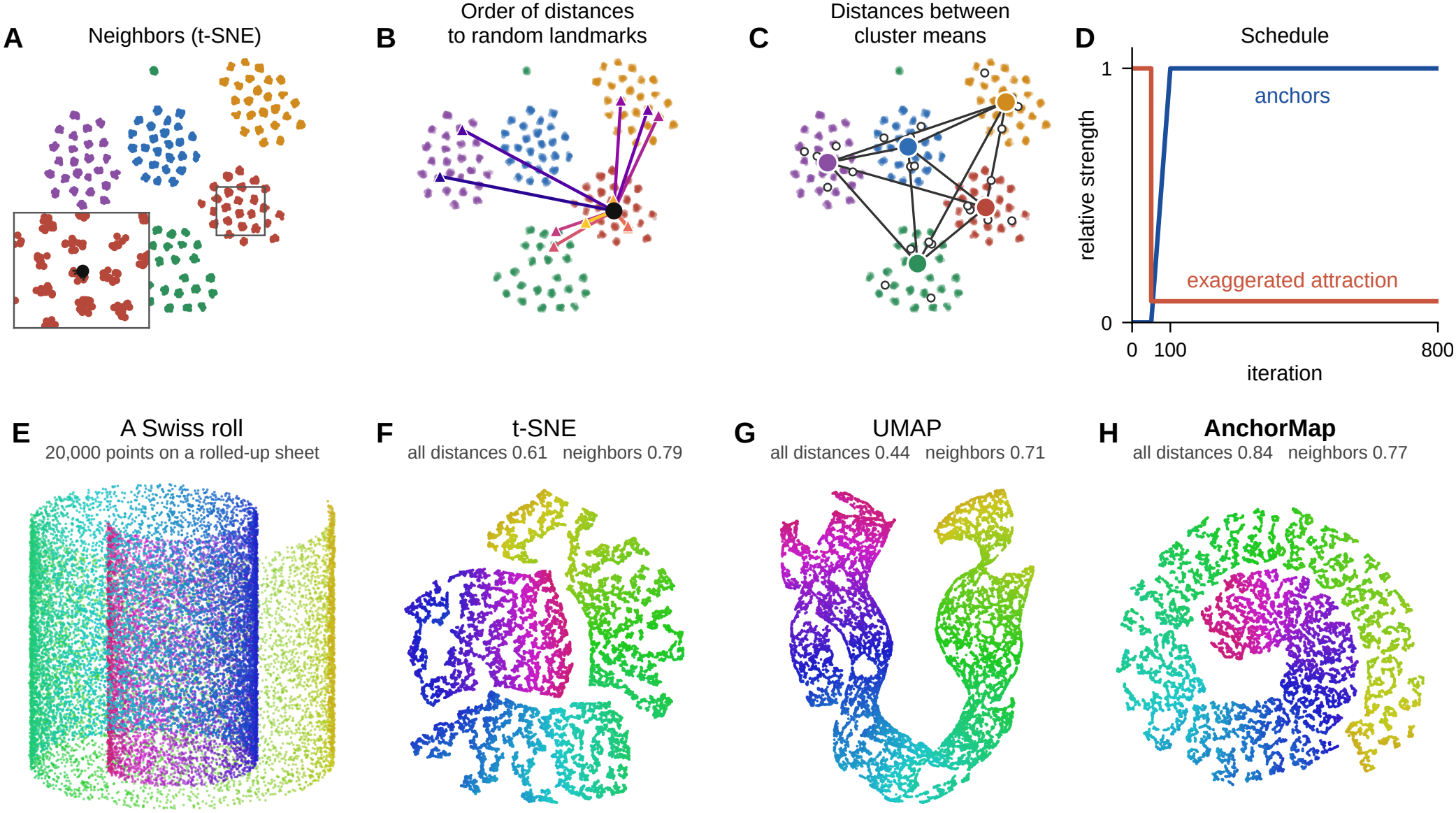
What holds a point in place, and what follows from it. (**A** to **D**) The simulated hierarchy of Huang et al. (*9*), 125 groups in five clans (colors). (**A**) t-SNE pulls each point towards its nearest neighbors. (**B**) A point and eleven landmarks; line color gives the order of their distances in the data, from near (yellow) to far (blue), which the map is asked to reproduce. AnchorMap draws 64 new landmarks every few iterations. (**C**) The distances between cluster means are matched at several resolutions, here 25 families and the five clans. (**D**) The anchors (B and C) rise once the clusters have formed. (**E** to **H**) A Swiss roll, a sheet rolled up in three dimensions, and three maps of it. Color follows the sheet from its inner to its outer end. “All distances” is the rank correlation between the distances of random pairs of points in the data and on the map, “neighbors” the share of the 10 nearest neighbors kept. Maps were rotated and mirrored only.

Here *P* encodes input neighborhoods, *Q* encodes affinities on the map, and *r* is Pearson correlation over the entries of the indicated arrays. The first term is the t-SNE Kullback–Leibler divergence, using a mixture of perplexity-based and UMAP-type input affinities. The landmark term correlates square-root-transformed map distances with the ranks of input distances to 64 randomly sampled landmarks. The cluster term correlates square-root-transformed distances between cluster means in the input and embedding spaces, cycling through 16 clusterings at different resolutions. The Methods section gives the transformations, sampling and gradients explicitly.

The neighborhood term gives little direct information about input distances between pairs with negligible affinity. The anchors supply that information: their contribution depends on the input distance even when the two points are not neighbors. They are sampled data points and feature-derived clusters, not fixed positions or known biological classes. Unlike a constraint toward one prescribed two-dimensional projection, the distance terms allow the layout to adapt while favoring agreement with the input geometry.

Optimization begins from a layout of approximately 1,000 micro-centers. The anchor weights are zero during the first 50 iterations, rise over the next 50, and then remain at *λ* = 6 and *μ* = 0.5 until iteration 800. Half of each sampled point’s landmark-gradient contribution is shared through its micro-center. This update encourages nearby points to move together while the anchors reorganize the larger layout.

The target geometry matters, as a Swiss roll shows (Fig. 2, E to H). UMAP opens the roll into a band and t-SNE tears it into pieces. AnchorMap draws the roll as it looks from its end: each turn lies inside the next, as in the data. The correlation of all distances is 0.84, against 0.61 for t-SNE and 0.44 for UMAP, with 0.77 of the neighbors kept (t-SNE 0.79, UMAP 0.71). AnchorMap follows straight-line distances and does not unroll the sheet. Distances along the sheet are better served by UMAP (0.74 by the DEMaP measure, against 0.55 for t-SNE and 0.39 for AnchorMap). Thus, improved global structure refers to a specified geometry, not to a universal notion of a correct map.

### Published concerns define distinct evaluation targets

Table 1 summarizes 25 published concerns about dimensionality reduction from 23 papers; table S1 links the individual quotations to datasets and tests. They fall into eight classes. Six concern aspects of the arrangement beyond individual neighborhoods: distances between groups that carry no meaning, positions that depend on chance, continua cut into islands, scattered hierarchies, a particular neighbor in the wrong place, and large distances that all come out alike. They have had consequences for how maps are used. Authors caution against interpreting intercluster distances and sometimes add a tree to show hierarchical relationships (*32*), and guidelines ask that no result rest on the map alone (*33*).

**Table 1:** Eight classes of concern require different tests. Synthesis of 25 concerns from 23 papers. Values below summarize the specified test, not the prevalence of a problem or proof that it has been resolved. The complete quotations, sources and representative comparisons are in table S1; per-case results are in the Supplementary Materials.

| Concern | Evidence with AnchorMap | Interpretation boundary |
|---|---|---|
| Distances between groups | Mean group-distance correlation 0.87, versus 0.62 for t-SNE, across 33 datasets | Better average fidelity does not validate every pair |
| Unstable relative positions | Mean agreement between runs 0.97; PCA-initialized t-SNE already reaches 0.96 | Reproducibility of a layout is distinct from its accuracy |
| Fragmented continua | Organoid point-distance correlation improves; early developmental stages remain misordered | Distance preservation does not establish a trajectory |
| Scattered hierarchies | Simulated clan-neighbor retention rises from 61% to 88%; family retention remains 37% | Broad organization improves more than every finer level |
| A misplaced named neighbor | Bone-marrow progenitors remain fourth or fifth neighbors rather than first | A favorable global score can conceal a biologically important error |
| Compression of large distances | Rank-distance plots show stronger agreement across the distance range | Rank agreement does not calibrate metric distances |
| Misleading size or density | Group-spread ordering improves from 0.28 to 0.53 versus t-SNE | Density preservation and reliable map-based clustering are not established |
| Information lost in two dimensions | Mean ten-neighbor retention is 0.37, as for t-SNE | Most exact neighbors are still lost; velocity distortion is untested |

The strongest improvements concern distance preservation; they do not resolve every concern in the table. The correlation of group distances improves across nearly all eligible datasets. A useful baseline is already supplied by PCA-initialized t-SNE, whose group distances are highly reproducible across runs (agreement of group distances between runs 0.96, AnchorMap 0.97, UMAP 0.78, and as low as 0.13 on one dataset). The remaining concerns involve density and information loss. The area of a cluster on a t-SNE follows the number of its cells more than their variability (*24*). AnchorMap has no term for density, and orders groups by their spread better than t-SNE (0.53 against 0.28) but not well. Two-dimensional maps also lose much of the exact neighborhood structure in these datasets. A classifier that sees only the map can lose information available in the data (*4*), velocities drawn on it are distorted (*34, 35*), and clusters should be computed on the data and not on the map (*36*). The distance improvements reported here do not establish a remedy for these limitations.

### Distances on the map follow the data

Zhou and Sharpee described distance plateaus: beyond a certain input distance, map distances on t-SNE or UMAP can become weakly related to input distances (*37*). Figure 3 makes this visible for their data, samples from regions of the human brain (*38*), and for three others. Each panel ranks 200,000 random pairs of points by their distance in the data and on the map. A diagonal distribution indicates agreement in distance ordering. For t-SNE, UMAP and PaCMAP, the relationship broadens substantially beyond the shortest distances: similar map distances can correspond to a wide range of input distances. AnchorMap concentrates the pairs closer to the diagonal across the range. This is evidence of improved ordering, not a calibration of map length in units of expression or genetic distance. The rank correlations lie between 0.88 and 0.96, against 0.46 to 0.61 for t-SNE, 0.28 to 0.64 for UMAP and 0.61 to 0.71 for PaCMAP.

**Figure 3:**
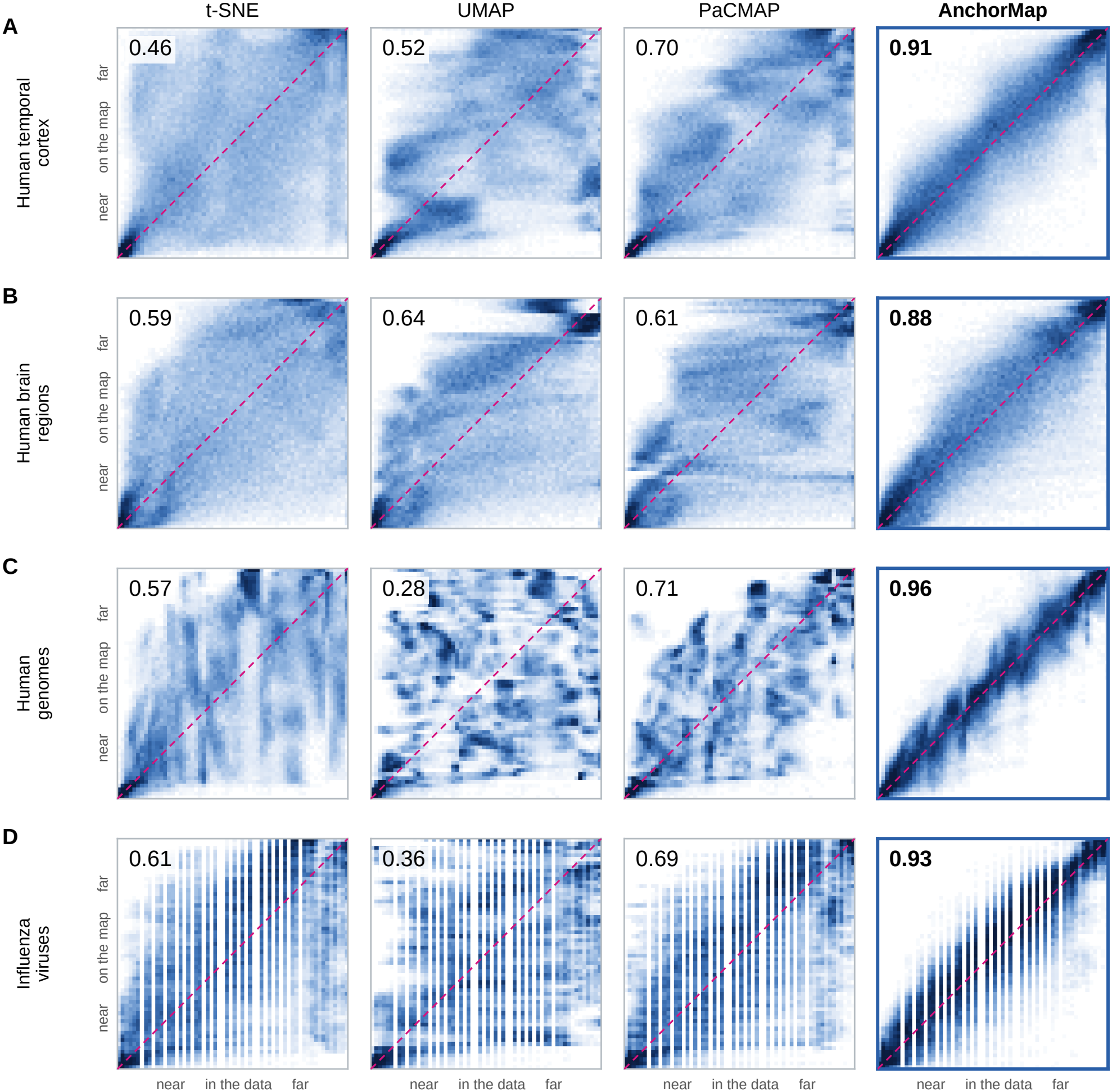
Do distances on the map follow the data? Each panel ranks 200,000 random pairs of points by their distance in the data (across) and on the map (up); darker blue, more pairs. Perfect rank agreement would place the pairs on the dashed diagonal. Numbers, rank correlation. (**A**) Human temporal cortex, 15,603 nuclei (*39*). (**B**) 893 samples from regions of the human brain (*38*), the data on which Zhou and Sharpee described the plateau (*37*). (**C**) 3,450 human genomes (*29*). (**D**) 1,523 influenza viruses (*40*); stripes arise because genetic distances are whole numbers of mutations.

### A hierarchy whose answer is known

Huang and colleagues built a simulation to expose this weakness (*9*): 125 small groups, which form 25 families of five, which in turn form five large clans. They concluded that “t-SNE, UMAP and TriMap do not perform well, since micro clusters from the same meso clusters are not placed together”, and judged PaCMAP to be better. Figure 4 repeats their test and joins every group to the center of its family. Short lines mean that a family has stayed together.

**Figure 4:**
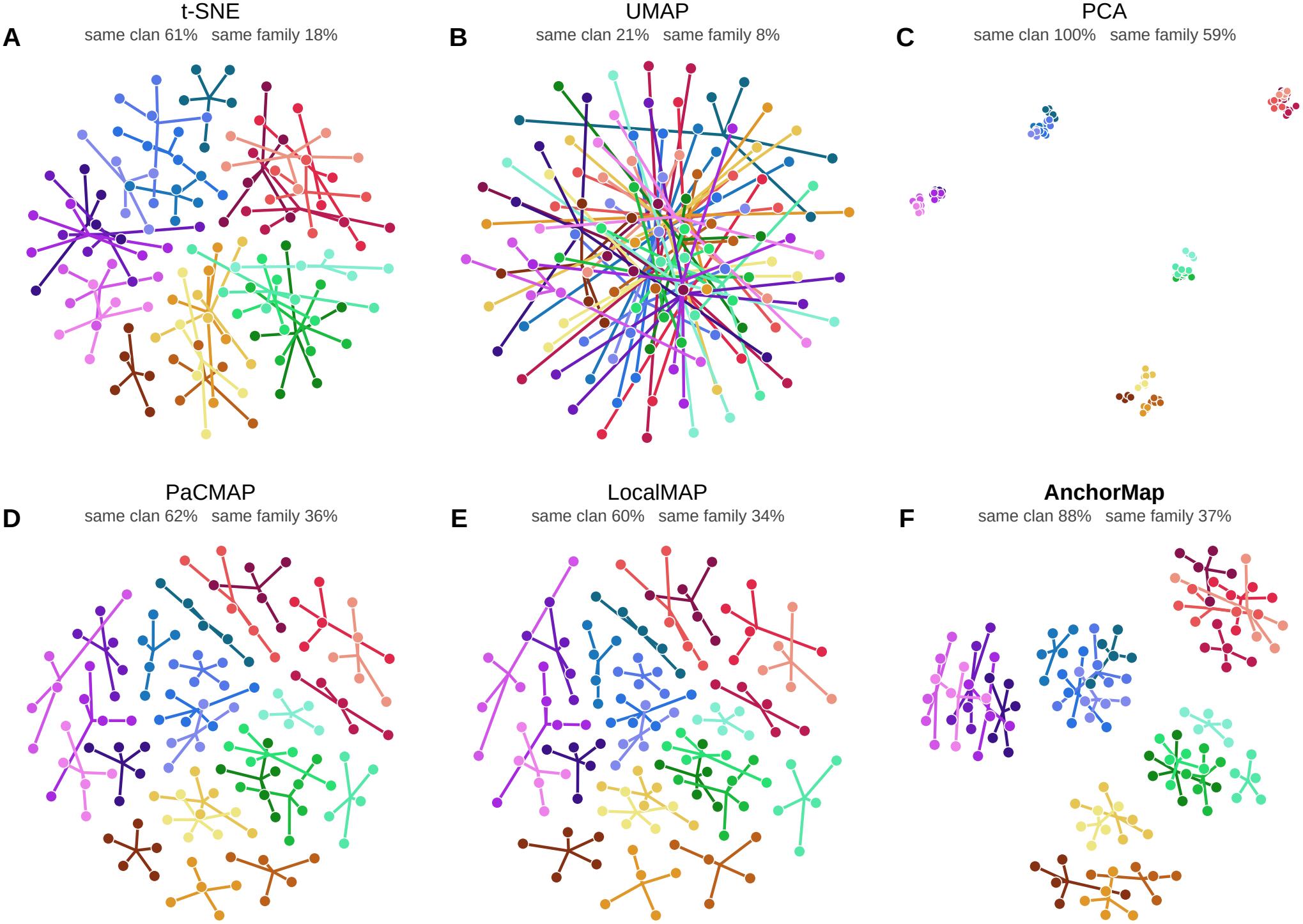
A simulated hierarchy, built by Huang et al. to test such maps (***9***). 62,500 points in 125 groups (dots), joined by lines to the center of their family; families of one clan have shades of one color. On a faithful map the lines are short and the five colors separate. The percentages give how many of the nearest groups belong to the same clan (nearest 24) and the same family (nearest 4); in the data both are 100%. Maps were rotated and mirrored only. One of three AnchorMap runs is shown; in another, one group lies away from its clan.

On the UMAP the lines cross the whole map: of the 24 groups nearest to a group, 21% belong to its clan, hardly more than by chance (19%). t-SNE, PaCMAP and LocalMAP keep clans side by side (61%, 62% and 60%) but provide less visual separation between the five clans. Principal components separate the five clans but overlap many constituent groups. AnchorMap shows the five clans and the groups within each (88%). Families are the harder level. Of the four nearest groups, 37% come from the same family, about as many as with PaCMAP (36%) and twice as many as with t-SNE (18%), but fewer than with principal components (59%).

### Relative proximity improves but individual errors remain

Most readers of a map ask whether group A lies closer to B or to C, the reading that Wattenberg and colleagues warned against (*2*). Figure 5 tests this relative ordering in three datasets. Lines run from the largest group to all others, and their color gives the distance in the data, from near (pink) to far (blue). On a faithful map the short lines are pink and the long ones blue, and the two strips of color below it agree.

**Figure 5:**
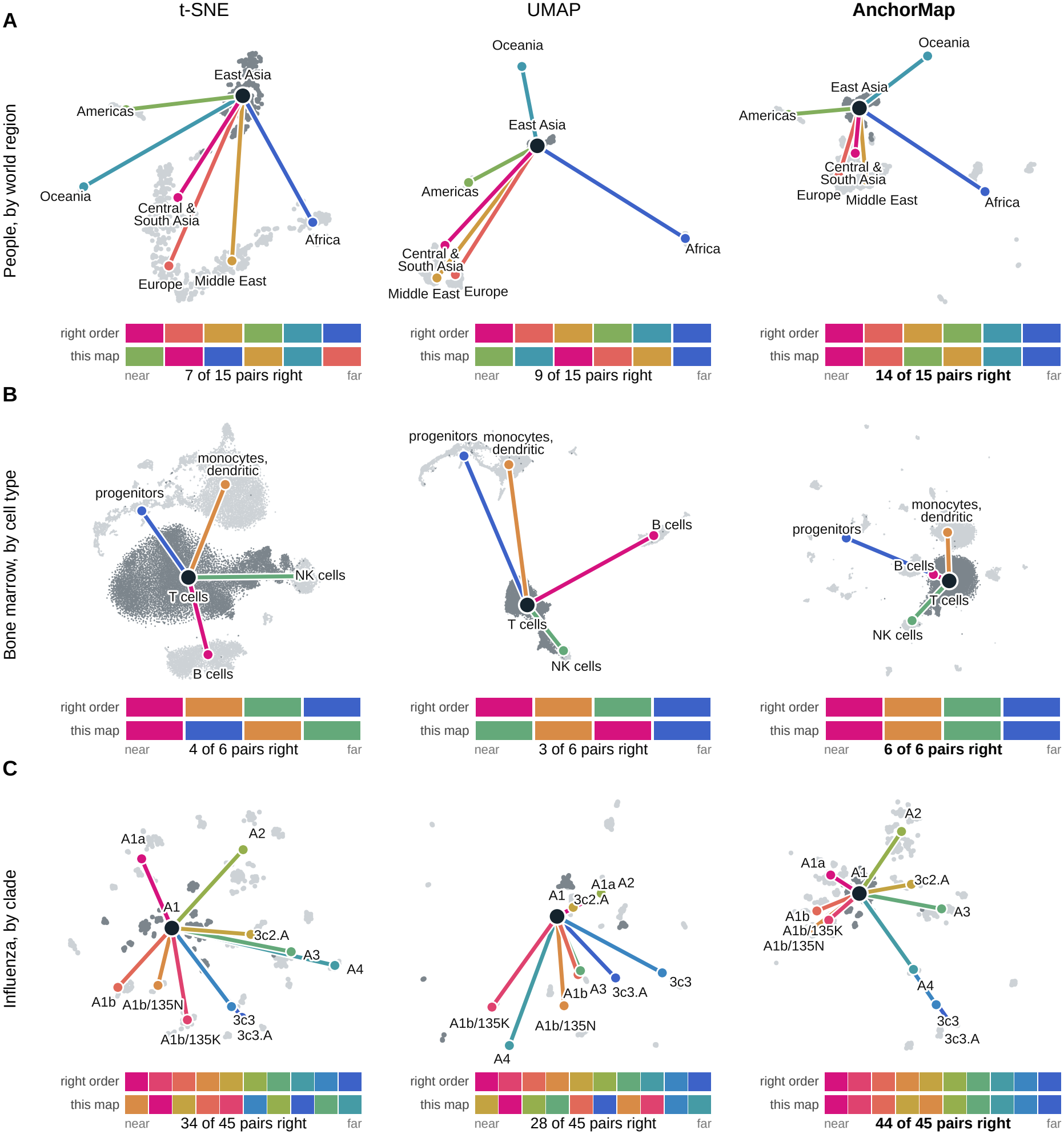
Can you trust which groups look close? Lines from the largest group (black) to the centers of all others, colored by the rank of the distance in the data, from near (pink) to far (blue). Of the two strips under each map, the upper shows the colors in the right order, from the nearest to the farthest group in the data; the lower shows them in the order of the map. On a faithful map the two are the same. Below them, the number of pairs of groups for which the map shows correctly which of the two is closer to the black group. (**A**) 929 people from seven world regions (*41*). (**B**) 30,672 cells of human bone marrow (*42*). (**C**) 1,523 influenza H3N2 viruses of the years 2016 to 2018 (*40*).

In the representation of people from seven world regions (*41*), the East Asian group mean is closest to the Central and South Asian mean and farthest from the African mean. The t-SNE map puts the Africans at a middle distance, nearer than the Europeans. In human bone marrow (*42*), the T-cell group mean is closest to the B-cell mean and farthest from the progenitor means; on the UMAP, B cells are nearly as far away as the progenitors. Among influenza viruses (*40*), the old clades 3c3 and 3c3.A are the farthest from clade A1, but on t-SNE and UMAP others take their place. AnchorMap has the farthest group right in all three. Of all pairs of groups that can be compared from these starting points, it orders 64 of 66 correctly, t-SNE 45 of 66 and UMAP 40 of 66. The improvement also holds when averaging over starting groups: averaged over every possible start, the share is 92, 80 and 86% for AnchorMap, 69, 70 and 68% for t-SNE and 75, 73 and 58% for UMAP in the three datasets. Over all 33 cases with at least four groups, the rank correlation between the two orders is 0.82 for AnchorMap, 0.63 for t-SNE and 0.55 for UMAP.

### Neurons of the mouse and human cortex

Tasic and colleagues (*43*) sorted 23,822 cells of the mouse cortex into 133 types, which fall into three classes: excitatory neurons, inhibitory neurons and non-neuronal cells. Kobak and Berens, who worked with such data, warned that the position of a cluster on a t-SNE “is almost arbitrary” unless the start is chosen with care (*3*). Even with a careful start, t-SNE, UMAP, PaCMAP and LocalMAP show the types as islands, and without the colors the classes would be hard to find (Fig. 6). The first two principal components separate the broad classes but overlap many of their constituent types. AnchorMap shows both levels, and the correlation of type distances rises from 0.49 with t-SNE to 0.90. Seen from the largest type, the excitatory neurons of layer 5, it puts 214 of 231 pairs of types in the right order, t-SNE 176 and UMAP 154: blood-vessel and immune cells are farthest away, as measured in the reference representation, and no longer mixed among the neurons. It draws the gap between the classes wider than it is. In the data, types of different classes lie 1.8 times as far apart as types of the same class, on the AnchorMap 2.7 times (t-SNE 1.7, principal components 7.0).

**Figure 6:**
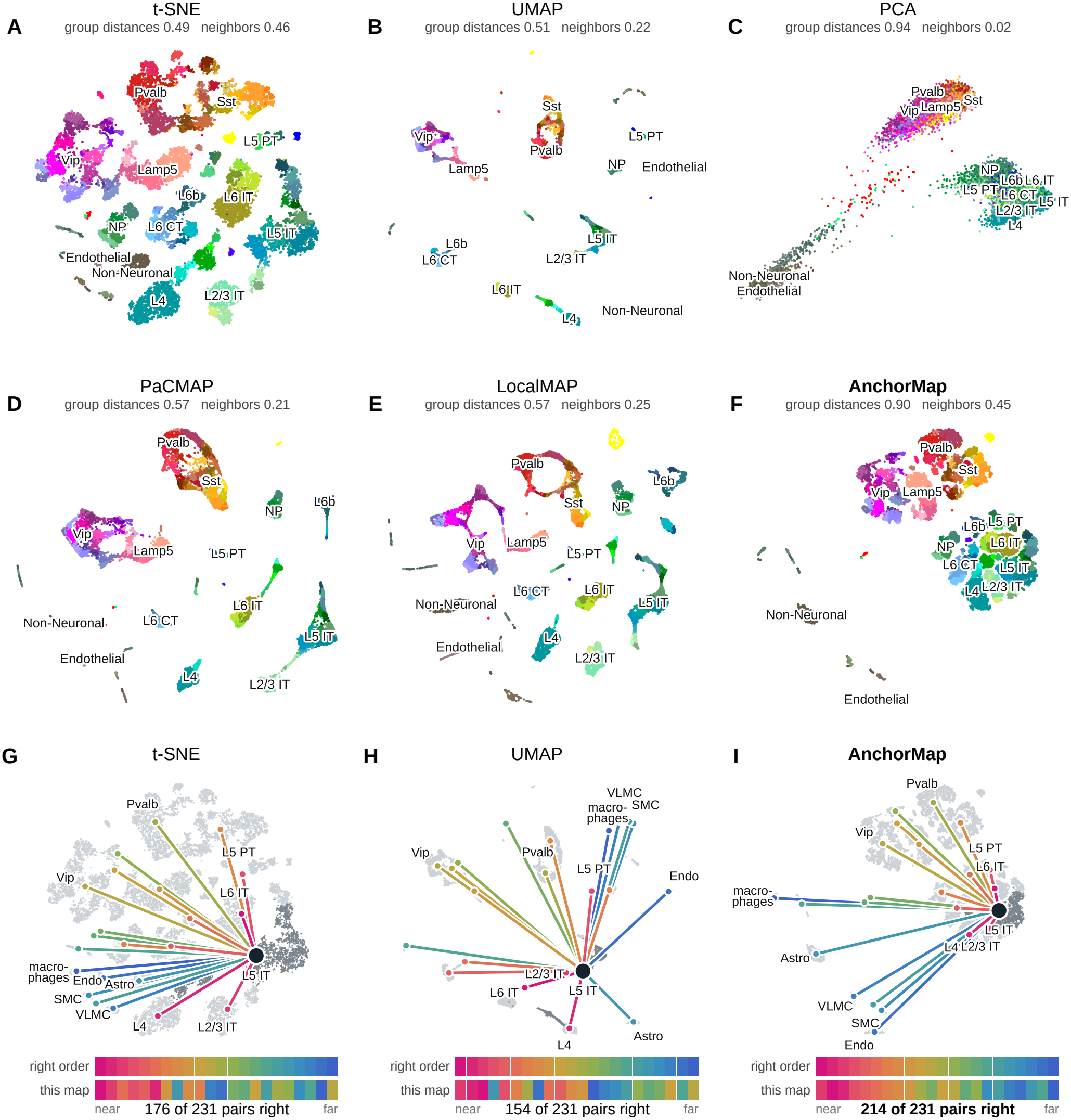
Cell types of the mouse cortex. 23,822 cells in the colors of the original study (*43*). (**A** to **F**) Six maps. Pvalb, Sst, Vip and Lamp5 are inhibitory types; names beginning with L are excitatory types named after their cortical layer, as are the near-projecting (NP) cells. (**G** to **I**) Lines from the largest type to all others, drawn as in Fig. 5. Group distances, correlation of the distances between cell types in the data and on the map; neighbors, share of the 10 nearest neighbors kept. Maps were rotated and mirrored only.

A related pattern appears in human neurons. In the temporal cortex (*39*) (Fig. 7), the excitatory RORB neurons are close to other excitatory neurons, farther from inhibitory neurons, and farthest from glia. On the UMAP astrocytes and microglia lie nearer to them than several inhibitory types do, and on the t-SNE the glia sit at the rim at the same distance as the neurons. AnchorMap draws the three steps in order, with 108 of 120 pairs right against 82 for t-SNE and 71 for UMAP, and keeps the same share of neighbors as t-SNE.

**Figure 7:**
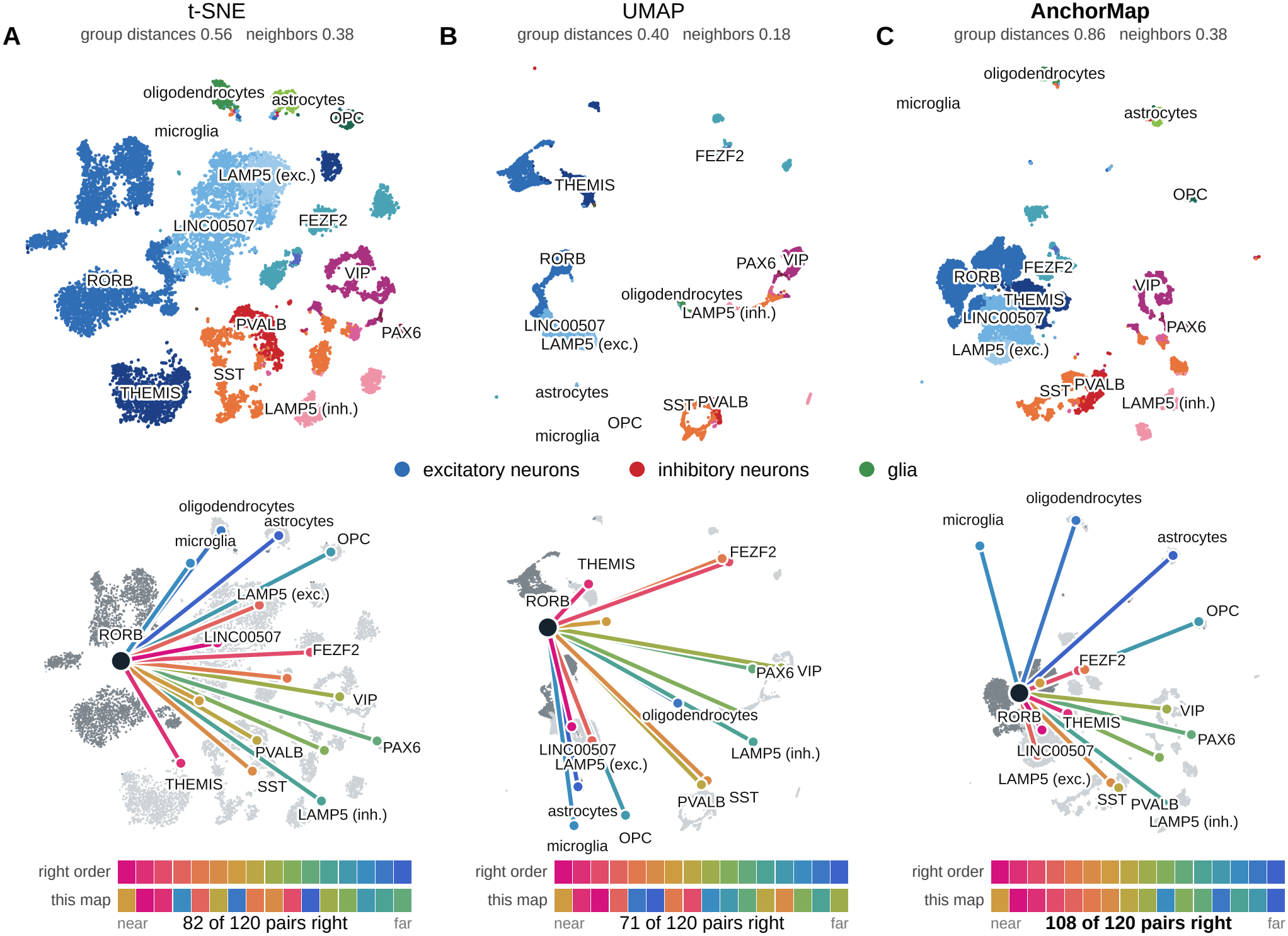
Cell types of the human temporal cortex. 15,603 nuclei (*39*). (Top) Three maps; blue, excitatory neurons; red to purple, inhibitory neurons; green, glia. Types are named after their marker genes; exc., excitatory; inh., inhibitory; OPC, oligodendrocyte precursor cells. (Bottom) Lines from the largest type, the excitatory RORB neurons, to all others, drawn as in Fig. 5.

Yao and colleagues extended this taxonomy to the whole cortex and the hippocampus (*32*). They showed a tree beside the map, because trees “highlight the dominant hierarchical relationships which are less clear in UMAP representations”. Figure S1 shows 73,347 of their cells in three colors only. With t-SNE and PaCMAP the classes touch or break into separate pieces, and the correlation of type distances is the lowest of all cases for t-SNE. AnchorMap gathers the excitatory neurons in one region and the inhibitory neurons in another. Of the types nearest to a type, 86% belong to its own class, against 66% with t-SNE, 69% with UMAP and 79% in the data themselves; like principal components (97%), AnchorMap draws the classes somewhat cleaner than they are.

### Development, tumors and blood

Development introduces an additional criterion: a useful display should help distinguish continuity and branching from artificial fragmentation. Böhm and colleagues found that a map either kept the trajectory or kept the neighbors, depending on the strength of attraction (*18*).

In brain organoids sampled from the stem cell to the fourth month (*44*), the correlation of point distances rises from 0.66 with t-SNE to 0.90, at the same share of neighbors. The improvement in distance fidelity does not recover the complete temporal ordering. The later months follow one another, but stem cells and embryoid bodies lie side by side, and neuroectoderm and neuroepithelium change places (fig. S2). The distance between two stages follows the number of steps between them with a rank correlation of 0.80, against 0.76 for t-SNE and 0.89 in the data.

The methylation classes of brain tumors (*45*) were introduced with a t-SNE map. Neuro-oncologists caution that on such maps distances between clusters mean less than distances within them (*46*). Here the correlation of class distances rises from 0.57 to 0.82 at the same label accuracy (fig. S3).

In mouse bone marrow (*47*), Szubert and colleagues found hardly any relation between population distances on a t-SNE and in the data (a correlation of 0.14) (*48*). Started from principal components, t-SNE does better, and AnchorMap better still (0.54 / 0.38 / 0.81 for t-SNE, UMAP and AnchorMap; fig. S4).

### Evaluation across the literature-derived collection

Table 2 compares six methods across the full collection, including the eight added datasets. AnchorMap used one fixed configuration across cases; comparator settings and preprocessing are specified in Methods. Figure 8 shows all 36 cases, and tables S2 to S6 list the values. 33 of them have enough groups to compare distances. AnchorMap kept group distances better than t-SNE in 32 of these, and better than UMAP, PaCMAP and LocalMAP in all of them. Principal components come second on distances but keep only 0.11 of the neighbors. t-SNE and AnchorMap both keep 0.37, the three other methods 0.24 to 0.26. Across datasets, the paired gain in group-distance correlation has a median of 0.246 and an interquartile range of 0.098 to 0.360 (table S7). Similar mean neighbor retention masks variation: AnchorMap gains more than one percentage point in 7 datasets, loses more than one point in 10, and differs by at most one point in 19. These summaries describe the observed cases rather than population-level uncertainty.

**Figure 8:**
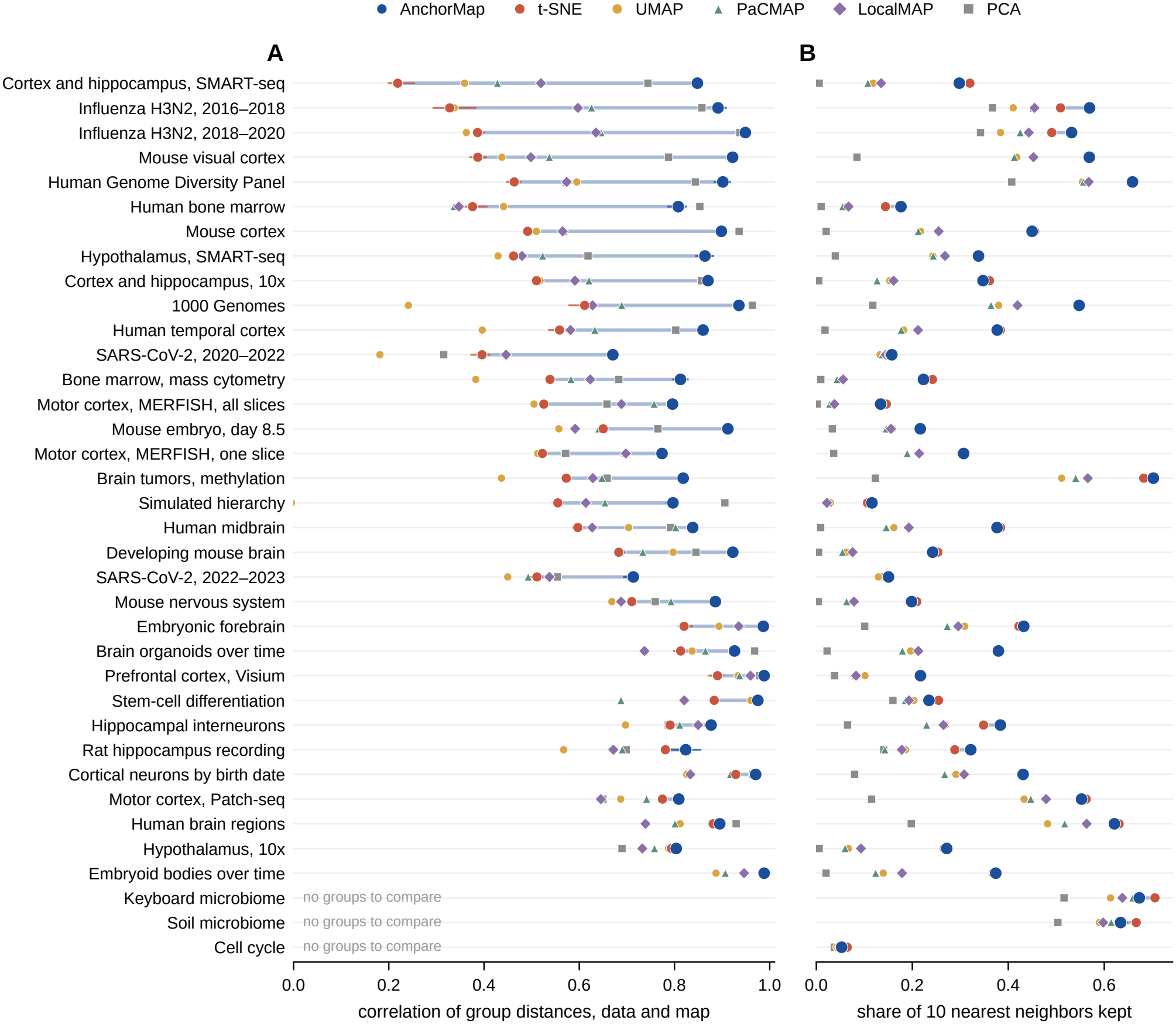
All 36 cases. (**A**) Correlation between group distances in the data and on the map. (**B**) Share of the 10 nearest neighbors kept. Blue bars join the mean scores of t-SNE and AnchorMap; thin horizontal whiskers show the minimum and maximum across their three runs. These ranges describe optimization variability, not biological uncertainty. Cases are sorted by the difference in A; three have too few groups for this measure. Means of 3 runs.

**Table 2:** Benchmark on the literature cases. Means over the cases for which a measure is defined (number in brackets), three runs each. The first three measures describe the arrangement at long range, the last two the neighborhoods. The last column counts the cases in which AnchorMap keeps group distances better than the method. Best value in bold; values per case are in tables S2 to S6.

|  | Group distances (33) | Group order (33) | Point distances (36) | Neighbors kept (36) | Label accuracy (35) | AnchorMap better, group distances |
|---|---|---|---|---|---|---|
| t-SNE | 0.62 | 0.63 | 0.56 | **0.37** | **0.83** | 32 of 33 |
| UMAP | 0.57 | 0.55 | 0.52 | 0.24 | 0.81 | 33 of 33 |
| PaCMAP | 0.68 | 0.69 | 0.62 | 0.24 | 0.81 | 33 of 33 |
| LocalMAP | 0.66 | 0.66 | 0.58 | 0.26 | 0.82 | 33 of 33 |
| PCA | 0.80 | 0.77 | 0.77 | 0.11 | 0.52 | 25 of 33 |
| AnchorMap | **0.87** | **0.82** | **0.83** | **0.37** | 0.82 | – |

The gain is not universal. Distances between the main regions of the human brain were already well kept by t-SNE, and AnchorMap adds next to nothing there (0.88 / 0.81 / 0.90 for t-SNE, UMAP and AnchorMap), although distances between single samples improve. On the embryoid bodies the two are level. t-SNE also remains slightly better at keeping labels together (label accuracy 0.83 against 0.82). In one named case AnchorMap is worse. Huang and colleagues pointed out that two progenitors in human bone marrow, Prog_RBC and Prog_MK, belong side by side (*9*). t-SNE, UMAP, PaCMAP and LocalMAP all place them so on our input, while on the AnchorMap they are only the fourth or fifth nearest. And on 288 cells in three phases of the cell cycle, AnchorMap separates the phases less well than t-SNE.

The measures defined by the critics themselves give a mixed answer (table S8). We re-implemented 72 combinations of measure and dataset from 13 papers. Against t-SNE, AnchorMap is better by more than 0.01 in 31, worse in 18 and level in the rest. The gains are in the measures of distance: the correlations between cell types used by Chari and Pachter (*4*), for instance on the slice of mouse motor cortex on which they based part of their argument (fig. S5), the fit of map distance to genetic distance in influenza (*40*) and the Shepard correlation of Zhou and Sharpee (*37*). The losses are in measures of compactness. The silhouette and the agreement of density-based clusters with the known classes are highest for t-SNE or UMAP on all four datasets tested (*5*), and on the coronavirus genomes clusters found on the map match the clades less well than with t-SNE (*40*). The correlation of distances within a cell type, for which two principal components were best in the original comparison, remains better with principal components on three of four datasets. On 421 cells in the first three days of differentiation (*49*) t-SNE and UMAP order the time points better (*50*).

### General benchmark and speed

The literature-derived collection intentionally emphasizes settings in which visual interpretation has been questioned. To assess broader performance, we also evaluated 13 methods and implementations at their default settings on 71 public datasets of images, text and image embeddings, single-cell profiles, measurement tables and synthetic shapes (fig. S6, tables S9 to S12). Averaged over these sets, AnchorMap has similar mean neighbor retention to t-SNE (0.476 versus 0.471 of the ten nearest), and its map distances correlate better with the data (0.771 against 0.501; 0.519 for PaCMAP, 0.490 for LocalMAP, 0.446 for UMAP). On both measures it has the highest mean in this 13-implementation comparison; the small mean difference in neighbor retention should not be interpreted as uniform superiority. Set by set, it keeps more neighbors than t-SNE in 35 of 71 and more than UMAP in 71; its distances are better than those of t-SNE in 71, of UMAP in 70 and of principal components in 49. Trustworthiness is highest for t-SNE and continuity for UMAP in the TorchDR version (table S9).

Speed decides whether a map is made once or explored. On a desktop computer (Nvidia RTX 5070 Ti, Intel Core i9-14900K) the 70,000 images of MNIST (*51*) take 0.85 s on the graphics card and 7.6 s on the processor, against 58 s for openTSNE, 26 s for UMAP and for LocalMAP and 24 s for PaCMAP on the same processor. These are warm-run timings, not a controlled comparison of hardware-independent algorithmic speed; the first run in a new session on the graphics card takes one to two seconds longer because its kernels are loaded.

## Discussion

AnchorMap addresses a specific and recurring limitation of biological embeddings: a map can retain recognizable groups while misrepresenting how those groups relate. Combining a neighborhood objective with point-level and multiscale cluster-level distance constraints yields substantially better agreement with input group distances in the evaluated datasets. Across the 33 cases with sufficient groups, mean intergroup-distance correlation rises from 0.62 for t-SNE to 0.87, while mean ten-neighbor retention remains 0.37 across the full collection. The contribution is therefore a better measured balance between local and global fidelity, rather than a claim that a two-dimensional map can preserve every biological relationship.

This result connects two sides of the debate over single-cell visualization. Distance-based criticism identifies a real limitation of interpreting the arrangement of cell types (*4*); neighborhood-based evaluation explains why t-SNE and UMAP remain useful despite that limitation (*5*). Neither criterion subsumes the other. AnchorMap improves the former while largely retaining the latter, but its weaker silhouette and density-clustering scores show that more faithful distances do not always produce more isolated islands. Compactness can be useful for visually locating a type, yet it is not sufficient evidence that the gaps between types are faithful. Conversely, a high distance correlation can coexist with an incorrect local relationship, as the misplaced bone-marrow progenitors demonstrate. Evaluation should match the question a reader intends to answer. The distance-based metrics are also aligned with AnchorMap’s optimization target: they test whether the intended geometry is retained, rather than independently establishing its biological relevance. External metadata and annotations address complementary questions, subject to their own limitations.

The method also makes the choice of global geometry explicit. Landmark constraints approximate relative distances in the supplied feature representation; they do not estimate biological relatedness independently of that representation. Normalization, feature selection, batch correction and any preliminary PCA therefore determine which variation the anchors preserve. The Swiss roll makes the distinction concrete: preserving straight-line distances retains the rolled arrangement, whereas preserving geodesic distances favors unfolding. For developmental trajectories, similarity in expression is not interchangeable with elapsed time, direction of differentiation or lineage ancestry. The incomplete ordering of early organoid stages illustrates why distance fidelity alone cannot validate a developmental interpretation. Density preservation is a further objective, treated explicitly by methods such as densMAP (*24*), but not by AnchorMap’s loss.

Several limits remain even when the target representation is appropriate. Two dimensions cannot preserve arbitrary high-dimensional geometry: for example, four mutually equidistant group centers cannot all retain their distances in a plane. Correlation summarizes a collection of pairs and supplies neither an error bound nor a confidence interval for one pair. Group means can conceal within-group continua, rare populations and uneven distortion. The cortical examples also show that AnchorMap can exaggerate separation between broad classes. Published cell-type annotations help assess interpretability, but annotations derived from clustering the same expression data are not independent biological ground truth. Geographic metadata provide a complementary check, although the selected population subset limits generalization. The fitted display orientation does not affect the distance correlations.

The study design limits the scope of the performance claims. The literature collection is a targeted stress test, not a systematic estimate of how frequently embedding problems occur in biomedical research. Some concerns are tested on related datasets rather than the original study’s data, and some datasets share biological systems or sources. The 72 author-derived metric–dataset comparisons are likewise correlated evaluations, not independent replications. The mix of improvements and losses shows why a concern cannot be declared resolved from one favorable metric. Three runs assess optimization variability in the main collection; they do not measure uncertainty due to donors, sampling, preprocessing or annotation. The general benchmark uses one run and default settings, so it describes that operating point rather than the best attainable performance of every method. It should not be interpreted as a formal equivalence test for local fidelity or a universal ranking.

For biological practice, AnchorMap supports better-informed exploration of which groups are relatively near, how subtypes organize into broader families, and where a group departs from the rest. These remain hypotheses to check in the input representation and, where possible, with independent measurements. Clustering, differential analyses and trajectory inference should use representations and models appropriate to those tasks rather than treating the display as the measurement (*33*). Local reliability diagnostics such as scDEED offer a complementary way to identify dubious neighborhoods (*52*); extending such diagnostics to individual intergroup relationships would be valuable. Perturbing preprocessing, resampling observations and comparing seeds would further distinguish stable relationships from visually persuasive accidents.

The review and case collection are a second contribution. Linking published concerns to explicit tests shows which problems improve with AnchorMap, which remain, and which are not assessed by the reported metrics. Future work can use these cases to compare local–global tradeoffs, test alternative target geometries and assess uncertainty at the level of individual relationships. AnchorMap shows that a substantial part of the mismatch between readable neighborhoods and misleading large-scale layouts can be reduced. The remaining task is to make both the preserved structure and its uncertainty visible to the reader.

## Materials and Methods

### Local objective and input representation

Let *x_i_* denote the feature vector used to construct the embedding and *y_i_* ∈ R^2^ its map position. AnchorMap uses the t-SNE form of the local objective, *L*_local_, given in Eq. 1. The symmetric affinities *P* are constructed as described below. With *w_ij_* as defined there, the negative gradient is

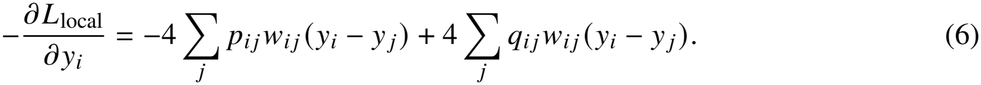

For pairs with negligible *p_ij_*, the direct interaction is dominated by repulsion determined by the current map, rather than their input distance. This does not imply that t-SNE has no global information: initialization, graph connectivity and indirect interactions can all affect the large-scale layout (*20, 18*). The anchor terms add an explicit distance-dependent contribution beyond the neighborhood graph.

### The AnchorMap objective

Equation 5 describes the local term and the two correlation penalties evaluated during optimization. For the GPU configuration used for the reported maps, each landmark sample contains *m* = min(*n*, max(16,384, ⌊*n*/2⌋)) points and 64 landmarks. Write *S_t_* for the sampled point indices and Λ*_t_* for the landmark indices. For (*i*, *l*) ∈ *S_t_* × Λ*_t_*,

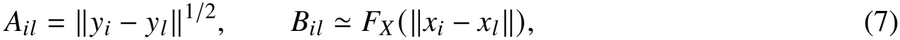

where *F_X_* is an empirical cumulative distribution of sampled input distances. The implementation approximates these pooled distance ranks using an interpolated lookup table, rather than ranking each landmark column separately. The point and landmark samples are refreshed every fourth iteration. Pearson correlation is computed after flattening the sampled arrays. This is a differentiable correlation of transformed map distances with input ranks. Spearman correlation would rank the map distances as well.

For a clustering *c*, let 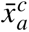 and 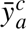 be the input and map means of its nonempty cluster *a*. Its penalty uses

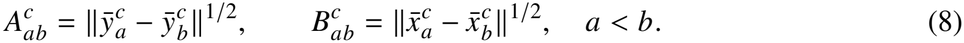

The algorithm cycles through 16 fixed, feature-derived clusterings, constructed by weighted clustering of the micro-centers. Cluster counts are sampled log-uniformly between 8 and 256, with these bounds reduced for small inputs. Each cluster-mean gradient is distributed to its member points with inverse cluster-size weighting. Biological labels play no part in these clusterings. The final weights are *λ* = 6 and *μ* = 0.5. Correlation is invariant to positive rescaling of either argument, although the balance with the local term and the optimization dynamics still depend on these weights.

To see how a landmark contributes, flatten *A* and *B* into vectors *a* and *b*, and define *â* = (*a* − *ā*)/|| a − *ā*|| and *b̂* = (*b* − *b̄*)/|| *b* − *b̄*||. For nonzero centered norms and noncoincident points,

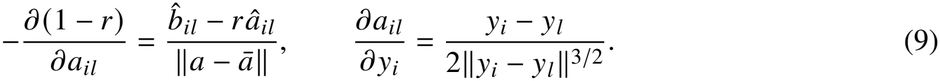

The coefficient depends on the input-distance target as well as the current map. At perfect positive correlation the correlation gradient vanishes; identical rank order alone does not suffice. Small numerical offsets regularize coincident points and vanishing denominators in the implementation. Sampling, early exaggeration and the gradient-sharing step below make the implemented updates an approximate, scheduled optimization of these terms, rather than exact descent on one fixed full-data loss.

### Affinities, initialization and schedule

Input affinities average equally weighted, row-normalized perplexity-30 affinities over 90 neighbors and UMAP-type affinities over the nearest 15. The strongest 30 entries of each row are retained and renormalized before symmetric averaging. Neighborhood sizes are reduced when the sample size requires it. The GPU implementation uses up to 256 principal components internally for distance calculations on higher-dimensional input; preprocessing and evaluation reference spaces are distinguished below.

Up to 1,024 micro-centers (at most ⌊*n*/4⌋) are obtained from the input. Their pairwise distances initialize a classical multidimensional scaling layout, refined by metric stress minimization; local offsets place individual points around their assigned center. Optimization uses adaptive gains and momentum following openTSNE (*16*). The first 50 iterations use attraction exaggeration 12 with both anchor weights zero. The weights rise approximately linearly over the next 50 iterations and remain at their final values for the remaining 700. The landmark update mixes equal parts of a point’s sampled gradient and its microcenter’s mean gradient. This sharing is an update rule intended to maintain neighborhood coherence, not an additional term in Eq. 5.

### Implementation

Repulsion is computed with a Fourier-transform grid (*15*), or over all pairs for small data. The landmark calculation costs *O*(64*md*) for input dimension *d* when its targets are refreshed, plus *O*(64*m*) for two-dimensional map distances. With fixed landmark and cluster counts, the anchor terms scale linearly in sample size at fixed feature dimension. This statement does not include preprocessing, neighbor search or grid construction; small-data exact repulsion is quadratic. The graphics-card version is written in PyTorch (*53*) with compiled kernels, the processor version in C++ with OpenMP; both are in the Python package anchormap (BSD license). The analyzed AnchorMap maps are identified as anchormap-T1 in the score files. The benchmark launch script identifies its source snapshot as public-repository commit 36de609; the configuration above refers to that snapshot, rather than to changing package defaults.

### Cases from the literature

We assembled a targeted literature collection, rather than a systematic review. We sought papers that report limitations of t-SNE or UMAP on biological data or define measures to evaluate those limitations. We used the original datasets where available and related datasets otherwise, as specified below. Table S13 lists the 36 resulting datasets. Twenty-eight are associated with a published concern or evaluation test; eight additional annotated datasets test whether groups that are close in the input representation remain close on the map. Wherever the authors published their processed matrix we used it; otherwise we repeated their preprocessing from the deposited counts or genotypes. Two further datasets were prepared and left out: a single-cell atlas of *Hydra*, whose labels we could not obtain from the public download, and the atlas of the whole mouse brain, whose 150 gigabytes exceeded our computer. Every quotation in Table S1 and on the case pages was checked against the text of the cited article. Where a complaint came without data we could obtain (*54, 55, 56, 24, 36*), we tested it on a similar dataset of the collection, named in the table.

### Compared methods

t-SNE was run with openTSNE (*16*) from a start on the first two principal components, with data of more than 50 dimensions first reduced to 50; UMAP with umap-learn (*17*) (15 neighbors, minimum distance 0.1); PaCMAP and LocalMAP with the pacmap package. All settings not mentioned are the defaults of the respective package. For the 36-case collection, stochastic methods were evaluated in three runs, indexed 0, 1 and 2, and their scores averaged within each dataset. The wrapper passes the run index as the random seed to t-SNE, PaCMAP, LocalMAP and AnchorMap; UMAP is called with random_state=None, so its repeated fits are not controlled by those indices. The 71-dataset benchmark uses one run per method, indexed 0. Author-derived measures and displayed embeddings use run 0, with resampling within individual evaluation procedures where specified by the metric. Headers reporting group distances and neighbor retention summarize the three runs. The 13 general-benchmark entries include distinct implementations of t-SNE and UMAP, not 13 unrelated objectives.

### Measures

*Neighbors kept* is the local measure. With *N_k_* (*i*) the *k* nearest neighbors of point *i* in the evaluation reference space and *M_k_* (*i*) those on the map,

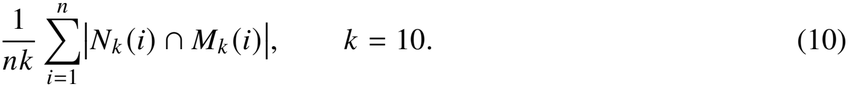

*Group distances* compares all pairs of groups *g* < ℎ. With *x̄*_*g*_ and *ȳ*_*g*_ the means of group *g* in the data and on the map, it is the Pearson correlation (not the rank correlation used for point distances)

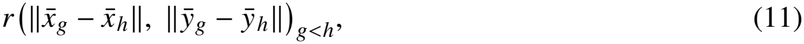

a measure used by Chari and Pachter (*4*). *Group order* takes each group in turn, ranks all others by their distance from it, and averages the Spearman correlations between data and map. The shares in Fig. 5 count, for a starting group, the pairs of other groups whose order of distance from it is the same in the data and on the map. *Point distances* is the Spearman correlation over two million random pairs of points. The spread of a group is the mean distance of its members from their mean. Agreement between runs is the correlation of the group distances of two runs with the same configuration, averaged over the three pairs of runs. *Label accuracy* is the leave-one-out accuracy with which the 10 nearest neighbors on the map predict a point’s label. Groups with fewer than five members are left out of the group measures. Where a study supplied a genetic-distance matrix, reference distances between groups are means over all pairs of members, whereas map distances are between group centroids. These two summaries need not agree even without dimensionality reduction and should be interpreted as a study-specific comparison.

The 71-set benchmark adds four measures. LCMC (*6*) is Eq. 10 minus *k*/(*n* − 1), the value expected for a random map. Trustworthiness (*7*) penalizes false neighbors by how far away they are in the data,

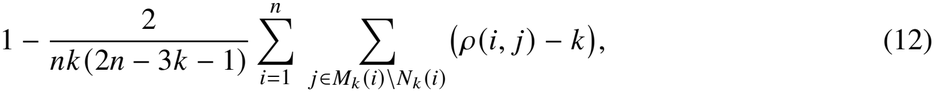

where *ρ*(*i*, *j*) is the rank of *j* among the neighbors of *i* in the data. Continuity is the same with data and map exchanged, and penalizes neighbors that were torn apart. The fourth is a score after DEMaP (*10*): the Spearman correlation between geodesic distances in the data and distances on the map. (The original DEMaP takes the geodesic distances from noise-free data, which real datasets do not have.) Class-center order is the Spearman correlation of the distances between class means. For LCMC, 5,000 points were compared with all others; for neighbors, trustworthiness, continuity, distances and DEMaP, sets with more than 10,000 points were represented by two random samples of 10,000, the same for every method.

### Aggregation and reference spaces

We first average scores over runs within a dataset and then weight datasets equally when reporting collection means. Group-distance and group-order summaries require at least four groups with five or more members; their denominator is 33 datasets. Neighborhood and point-distance means use all 36 datasets, and label accuracy uses the 35 annotated datasets. These are descriptive summaries; no null-hypothesis significance test or equivalence test is used. The threshold of 0.01 for the author-derived measures is a descriptive tolerance in each metric’s own units, not a common effect size or statistical significance threshold.

For the literature-case scores, the reference is the prepared feature matrix, except that the scoring script uses the available full-feature matrices for the three Chari–Pachter cases and the supplied genetic-distance matrices where available. Thus, embedding input and evaluation reference are not identical in every case. Rank correlations use average ranks for ties, which matter for discrete genetic distances. Distance preservation is always relative to the stated representation, not to unobserved biological truth.

### World map

The populations ACB, ASW, CEU, GIH, ITU, STU, CLM, MXL, PEL and PUR were left out because they were sampled away from their ancestral region or have recent ancestry from several continents. Map positions were averaged per population. For display, each map was turned or mirrored by the rotation or reflection of the similarity transformation (one rotation or reflection, one scale, one shift) that best fits the 16 population means to the longitudes and latitudes of their sampling places. The correlation uses great-circle distances and does not depend on this fit. Figure 1 and the correlations use run 0; this is an external-metadata illustration, not a cross-validated geographic prediction.

For the test with relocated populations, the ancestral places were set by hand from the population descriptions, as approximate centers: 51°N 5°E for CEU, 22.5°N 72°E for GIH (Gujarat), 16.5°N 79.5°E for ITU (Telugu speakers), 8°N 80.7°E for STU (Sri Lanka), and 7°N 1°E in West Africa for ACB and ASW, who also have European ancestry. CLM, MXL, PEL and PUR were not assigned a place. The nearest population is the one of the 16 whose mean on the map is closest.

## Acknowledgments

We thank the authors of the studies listed in table S13 for depositing their data and code.

## Author contributions

Conceptualization (J.G. and J.P.), Methodology (J.G. and J.P.), Software (J.G.), Validation (J.G. and J.P.), Formal analysis (J.G. and J.P.), Investigation (J.G. and J.P.), Resources (J.P.), Data curation (J.P.), Writing–original draft (J.G. and J.P.), Writing–review and editing (J.G. and J.P.), Visualization (J.G. and J.P.), Supervision (J.P.), Project administration (J.P.), Funding acquisition (J.P.).

## Data, code, and materials availability

The code of AnchorMap is available at https://github.com/jacobgil/anchormap and from the Python Package Index as anchormap; the analyzed configuration is identified in Methods. Analysis scripts, numerical result tables and figure-generation code accompany this manuscript. All source datasets are public; tables S13 and S12 identify the studies and repositories used. This study did not generate new materials.

## Supplementary Materials

### Supplementary Figures

**Figure S1:**
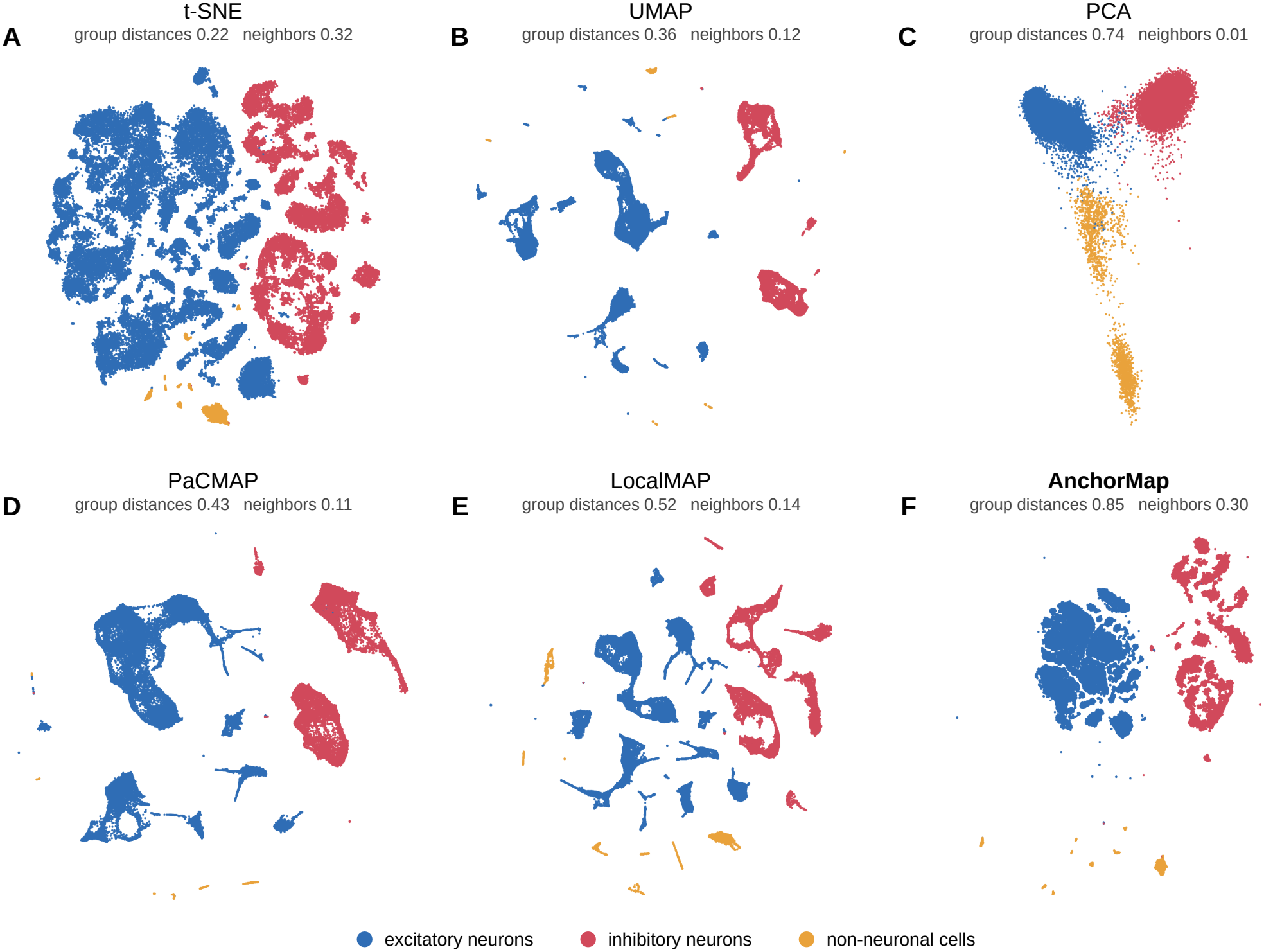
Neurons of the mouse cortex and hippocampus. 73,347 cells (*32*), colored by class. Group distances are computed between the cell types (subclasses) of the study. Maps were rotated and mirrored only.

**Figure S2:**
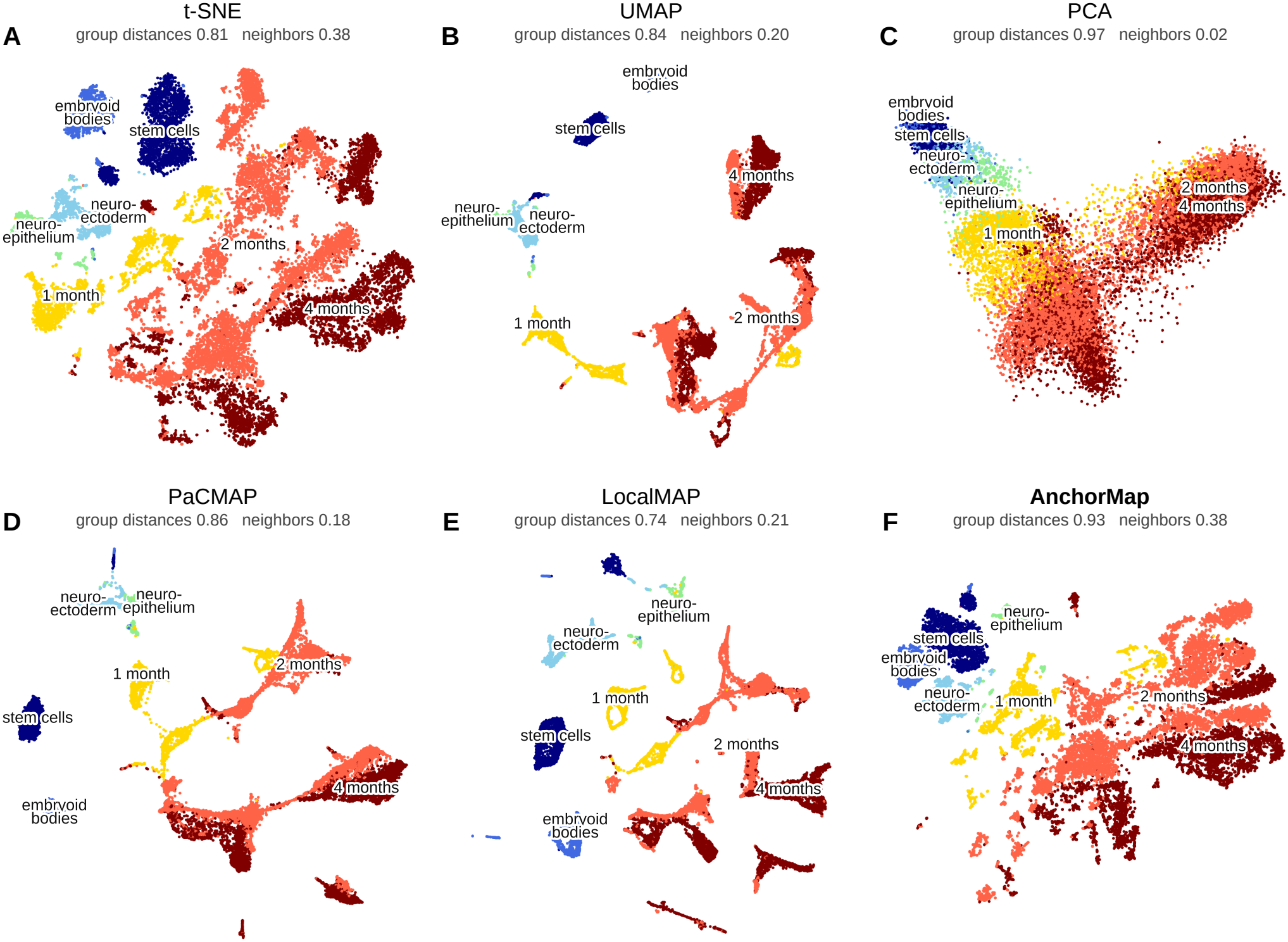
Four months in the development of brain organoids. 20,272 human cells (*44*), colored and labeled by the time of sampling, after Böhm et al. (*18*). Maps were rotated and mirrored only.

**Figure S3:**
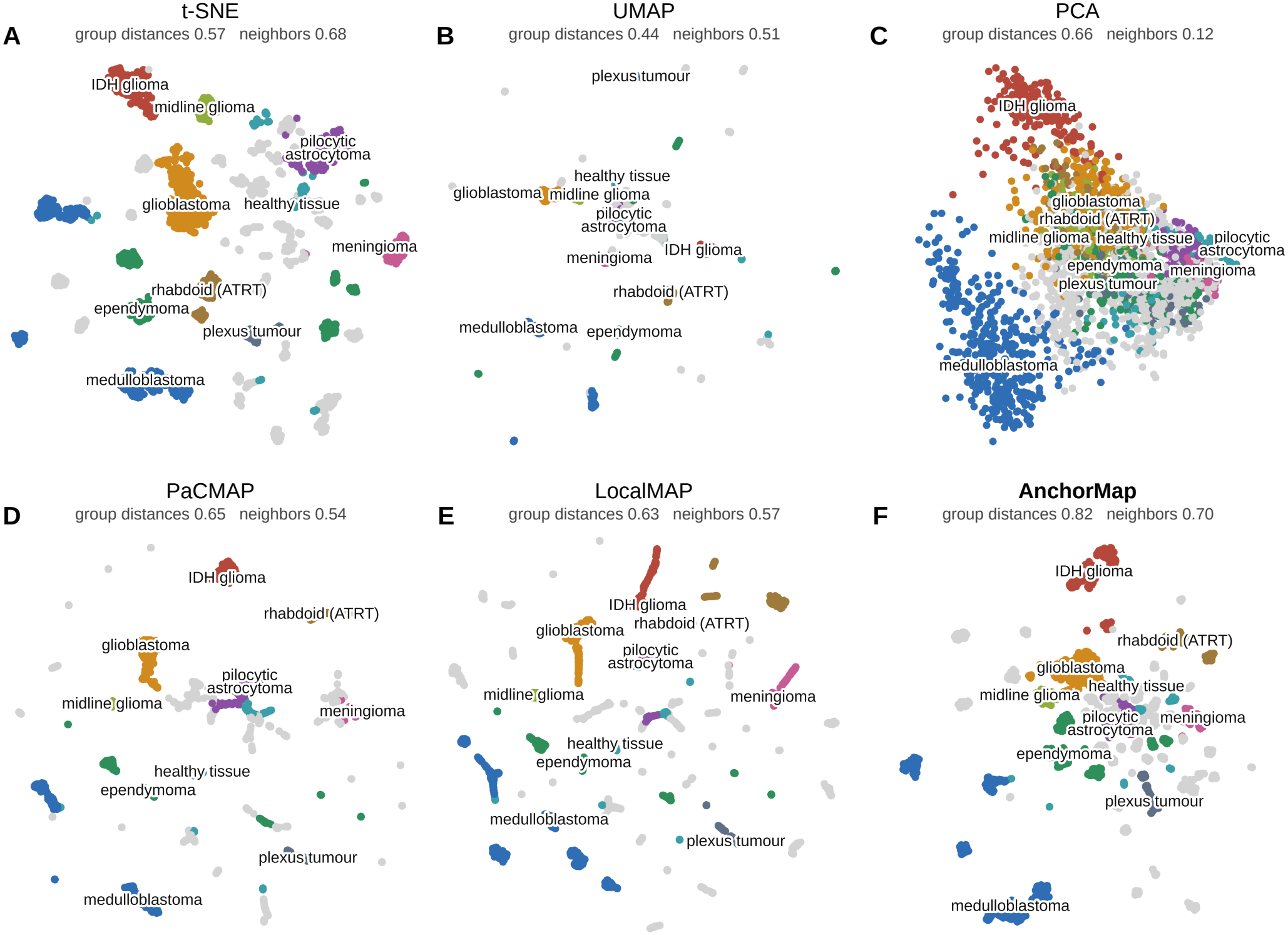
Methylation classes of brain tumors. 2,801 samples (*45*); nine large tumor families and healthy tissue are named, all other classes are gray.

**Figure S4:**
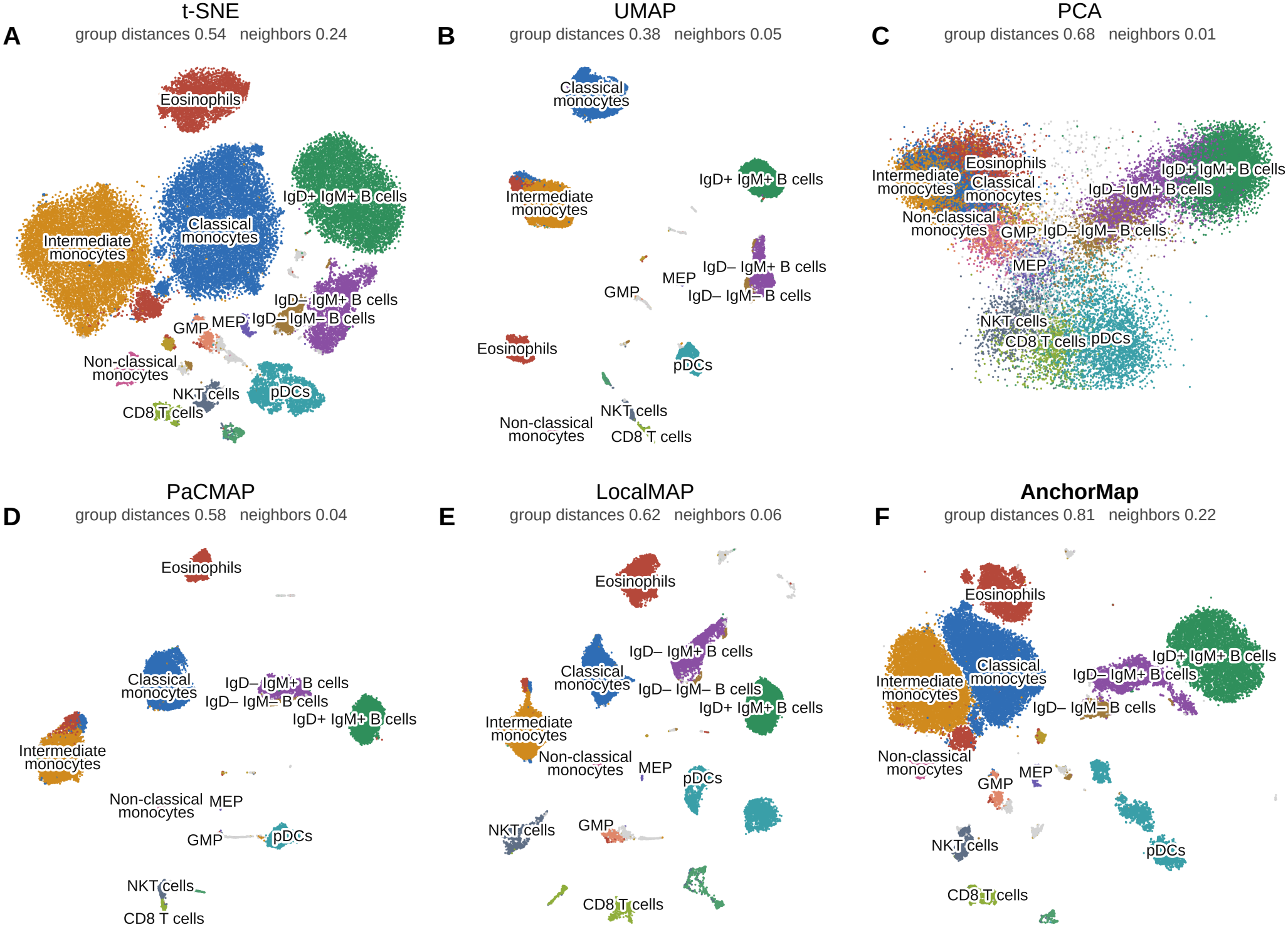
Mouse bone marrow by mass cytometry. 53,173 cells with their manually gated populations (*47*); populations outside the fourteen largest are gray. Each panel shows the window that holds the bulk of the cells; at most 0.7% of them lie outside it.

**Figure S5:**
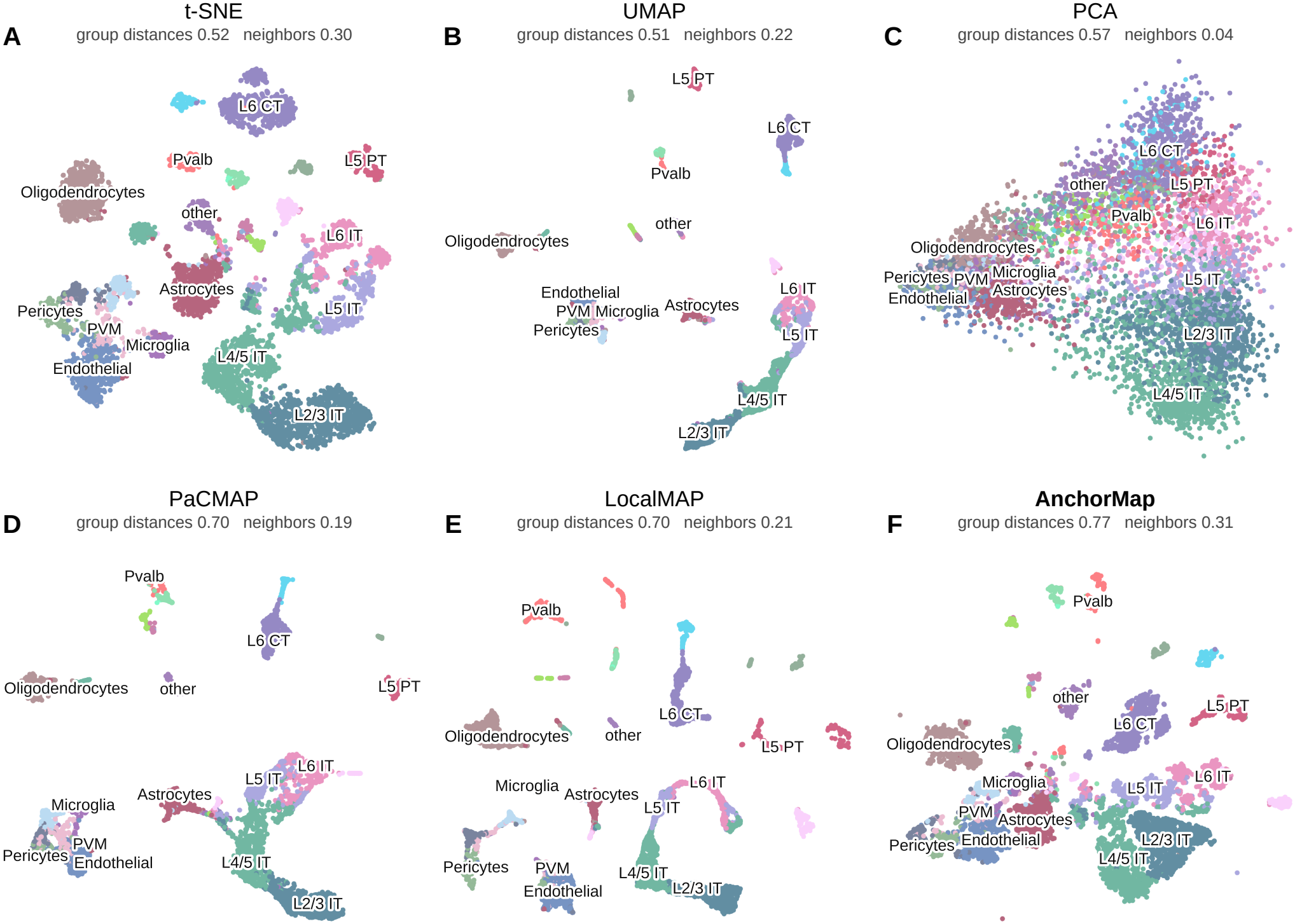
Mouse motor cortex. One slice, 6,963 cells (*57*), in the colors of Chari and Pachter (*4*), who based part of their argument on it.

**Figure S6:**
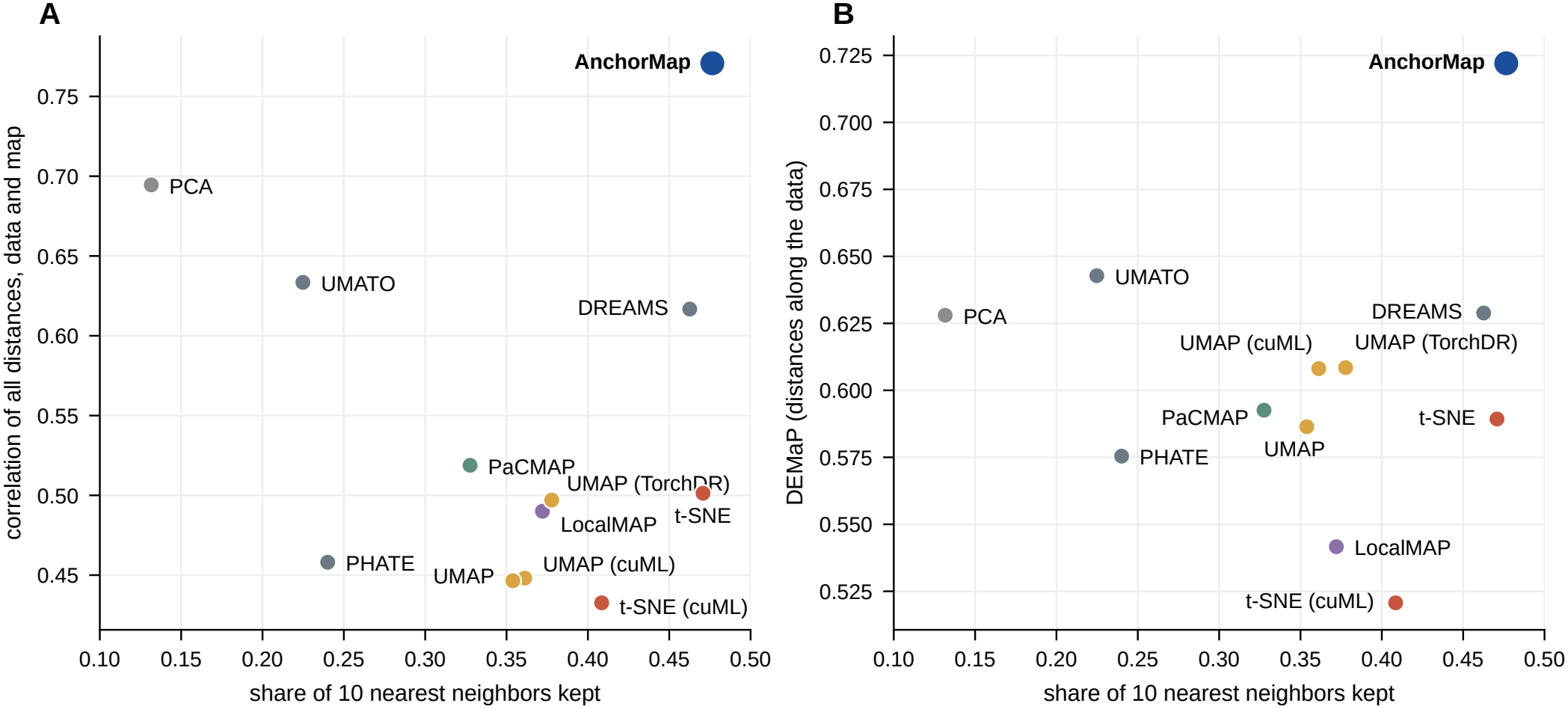
General benchmark. Means over 71 datasets, every method at its default settings. Upper right is better. (**A**) Share of the 10 nearest neighbors kept against the correlation of all distances. (**B**) The same against DEMaP, which measures distances along the data. The figure leaves out TriMap; its values are in table S9.

### The cases, one by one

Each case shows run-0 maps of t-SNE, UMAP and AnchorMap on the same prepared input, using the settings described in Methods. Cases with a quoted complaint come first. The tables give the measures of this paper for all six methods (means of three runs) and, where the cited authors defined measures of their own, those as well (run 0; an arrow marks measures for which lower is better). PaC., PaCMAP; Loc., LocalMAP; Anch., AnchorMap. Best values are bold. Maps were rotated and mirrored only.

**Case 1. 1000 Genomes.** 3,450 points (*29*), colored by continental group.

*The complaint.* “… points that are distant in UMAP space are not necessarily very different in the original data.” (*28*) Ancestry is continuous, but UMAP draws islands at arbitrary distances.

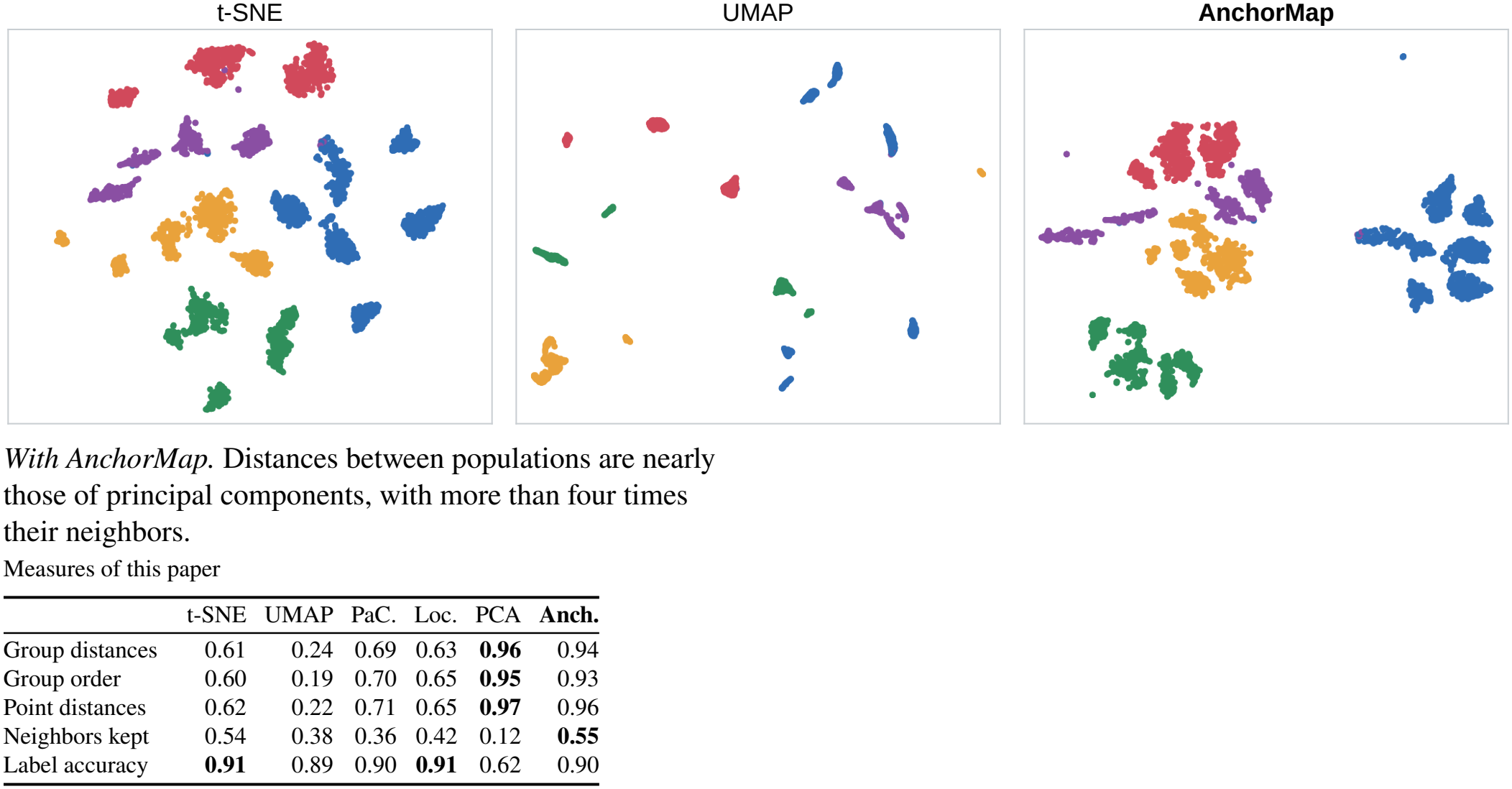

**Case 2. Brain organoids over time.** 20,272 points (*44*), colored by time of sampling, dark blue to dark red.

*The complaint.* “As in the other data sets, we found that stronger attraction (*ρ* = 30) better represented the developmental trajectory, whereas stronger repulsion (standard t-SNE) better represented the cluster structure…” (*18*) A map keeps either the course of development or the neighbors.

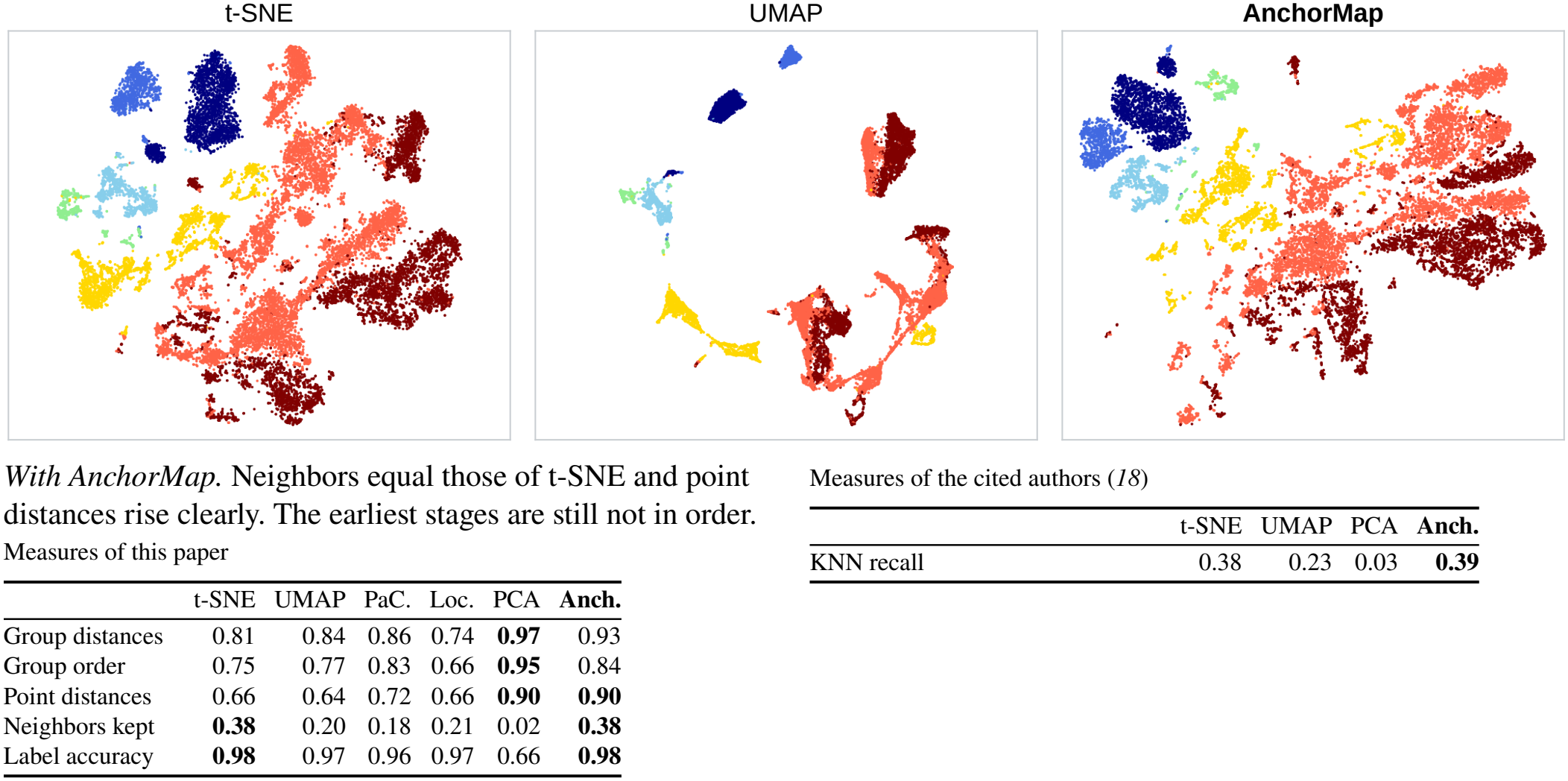

**Case 3. Brain tumors, methylation.** 2,801 points (*45*), colored by tumor family; small families in gray.

*The complaint.* “Finally, as a general rule, the distances between the observed clusters are not as meaningful as the distances within the clusters.” (*46*) The reference map of brain tumors separates the classes, but their positions are not to be interpreted.

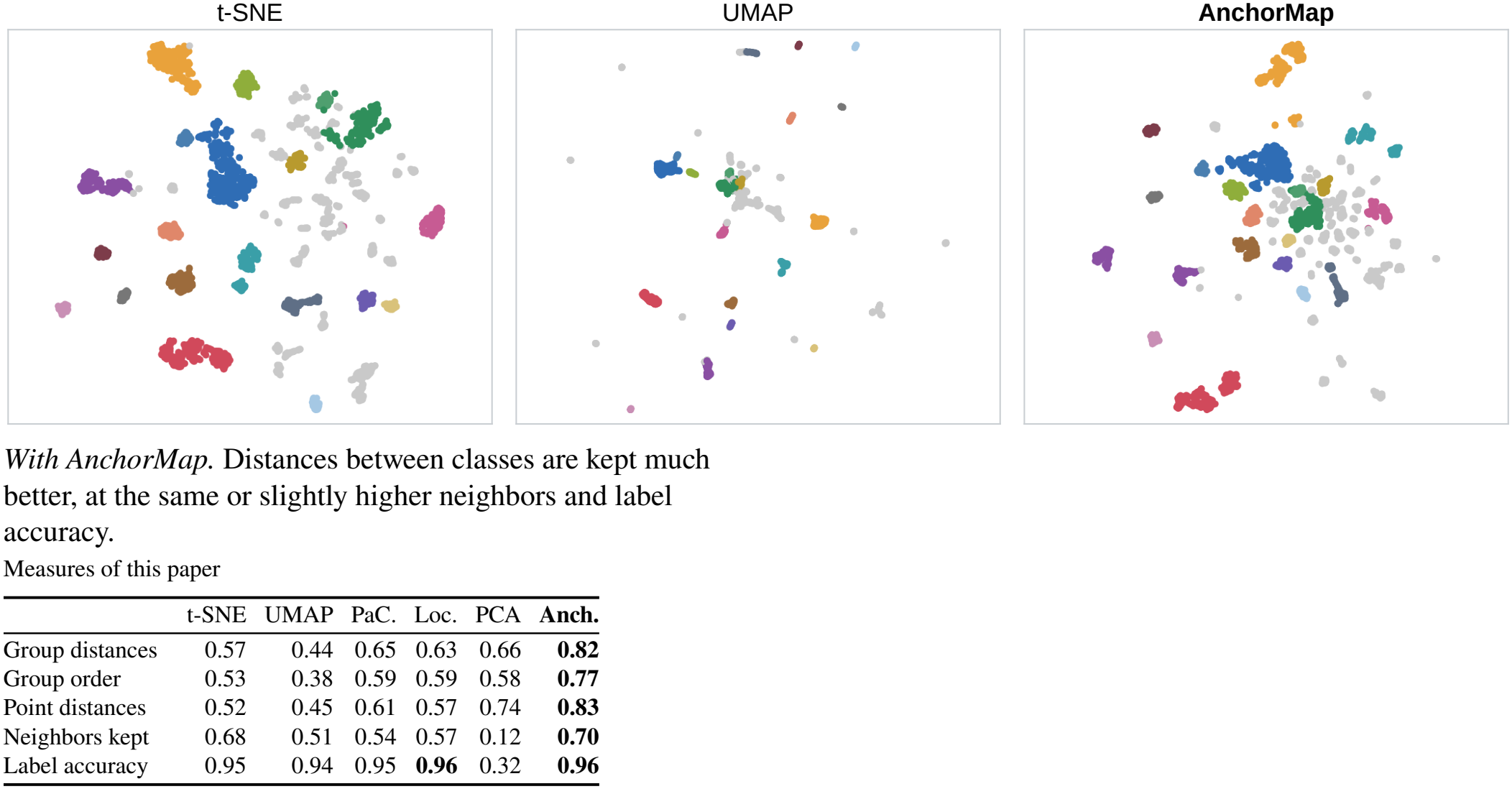

**Case 4. Cortex and hippocampus, 10x.** 98,554 points (*32*), colored by cell types, in the colors of the study.

*The complaint.* “… they highlight the dominant hierarchical relationships which are less clear in UMAP representations.” (*32*) The same taxonomy, second sequencing platform.

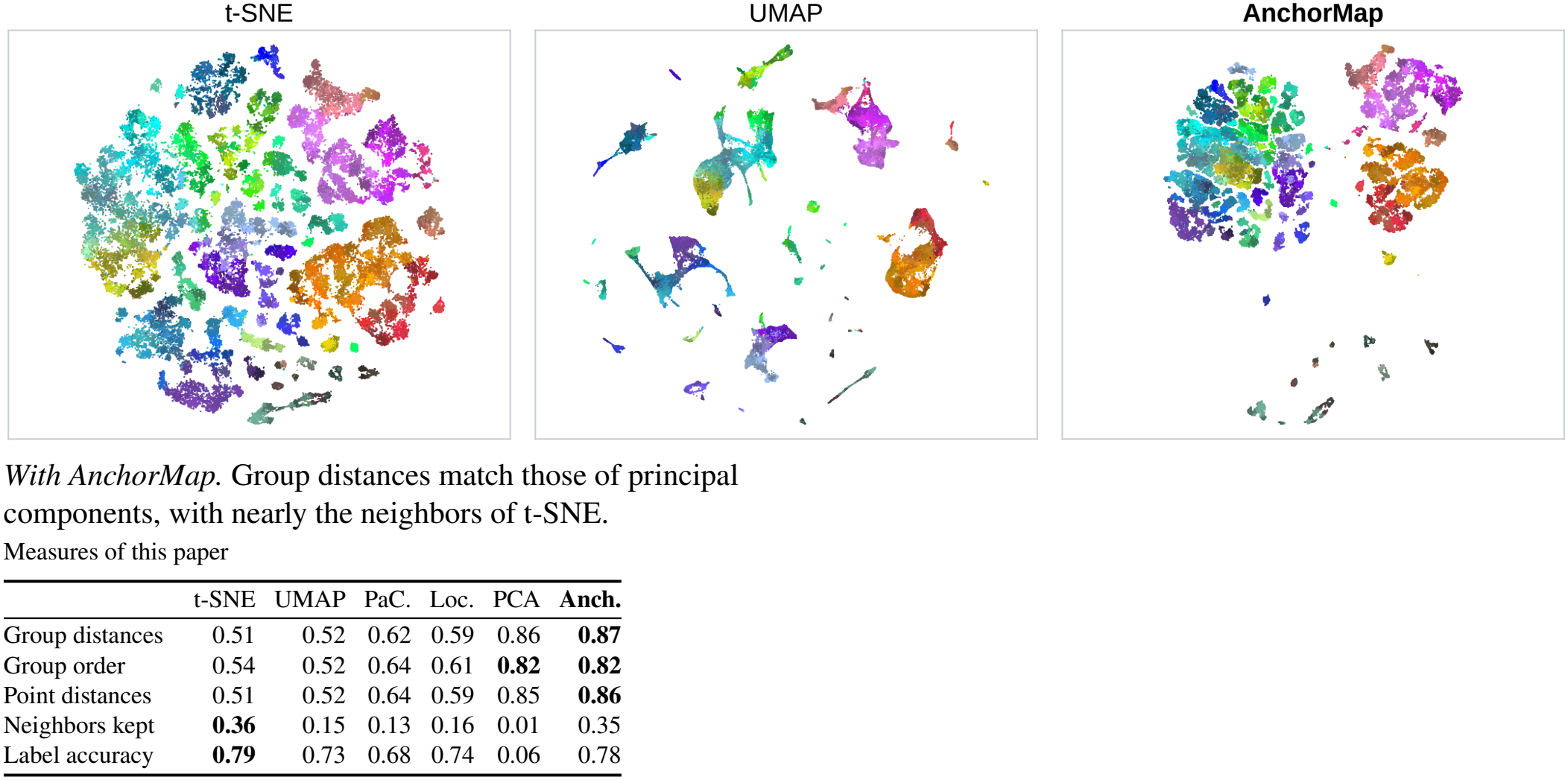

**Case 5. Cortex and hippocampus, SMART-seq.** 73,347 points (*32*), colored by cell types, in the colors of the study.

*The complaint.* “… they highlight the dominant hierarchical relationships which are less clear in UMAP representations.” (*32*) The tree of cell types cannot be read from the map.

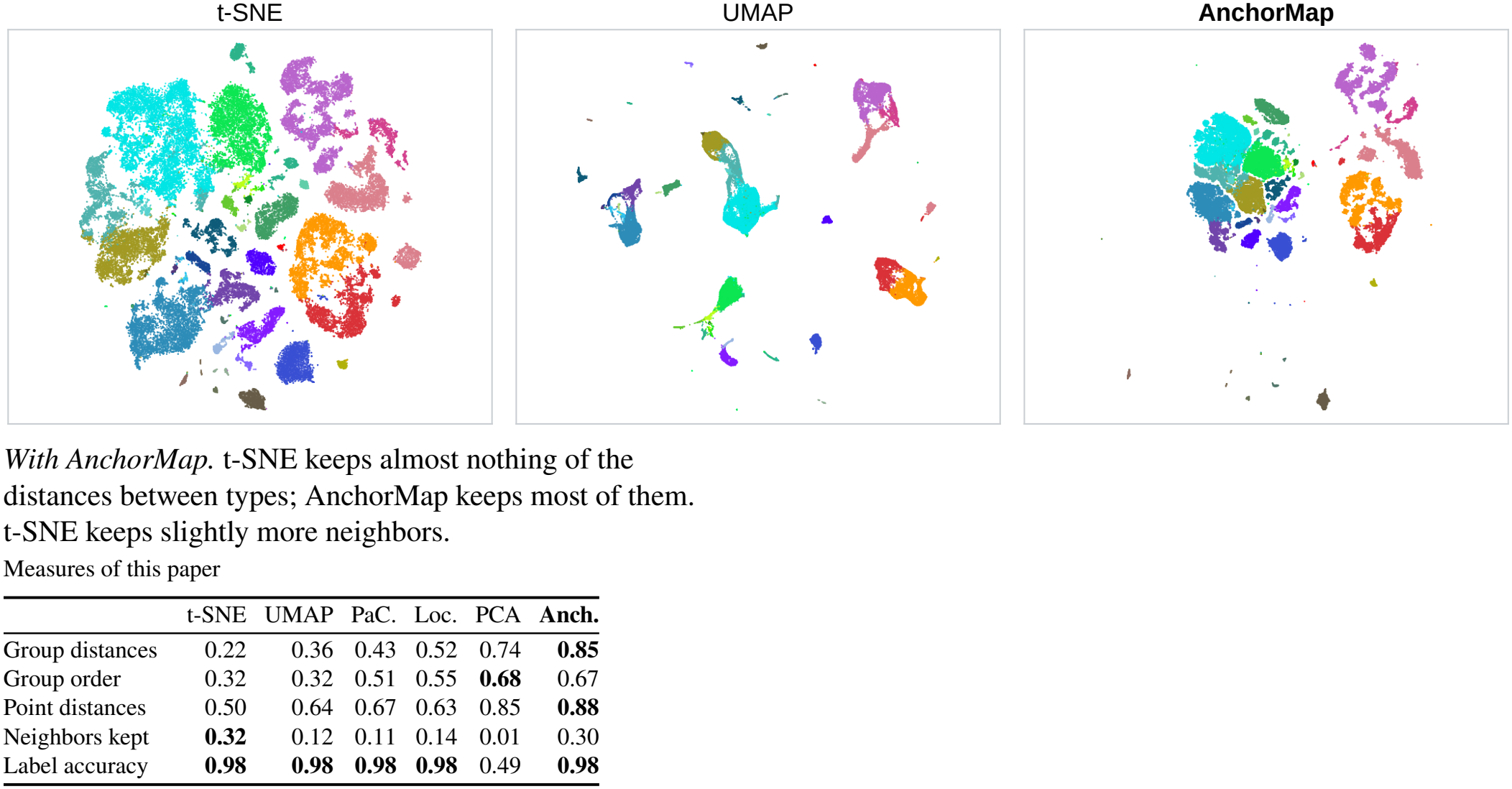

**Case 6. Developing mouse brain.** 117,531 points (*58*), colored by cell classes.

*The complaint.* “… the prediction of a cell’s label (cell type or condition) based on its neighbors is consistently worse in the 2D embedding space than in higher dimensional representations…” (*4*) The same complaint on a large atlas of the developing brain.

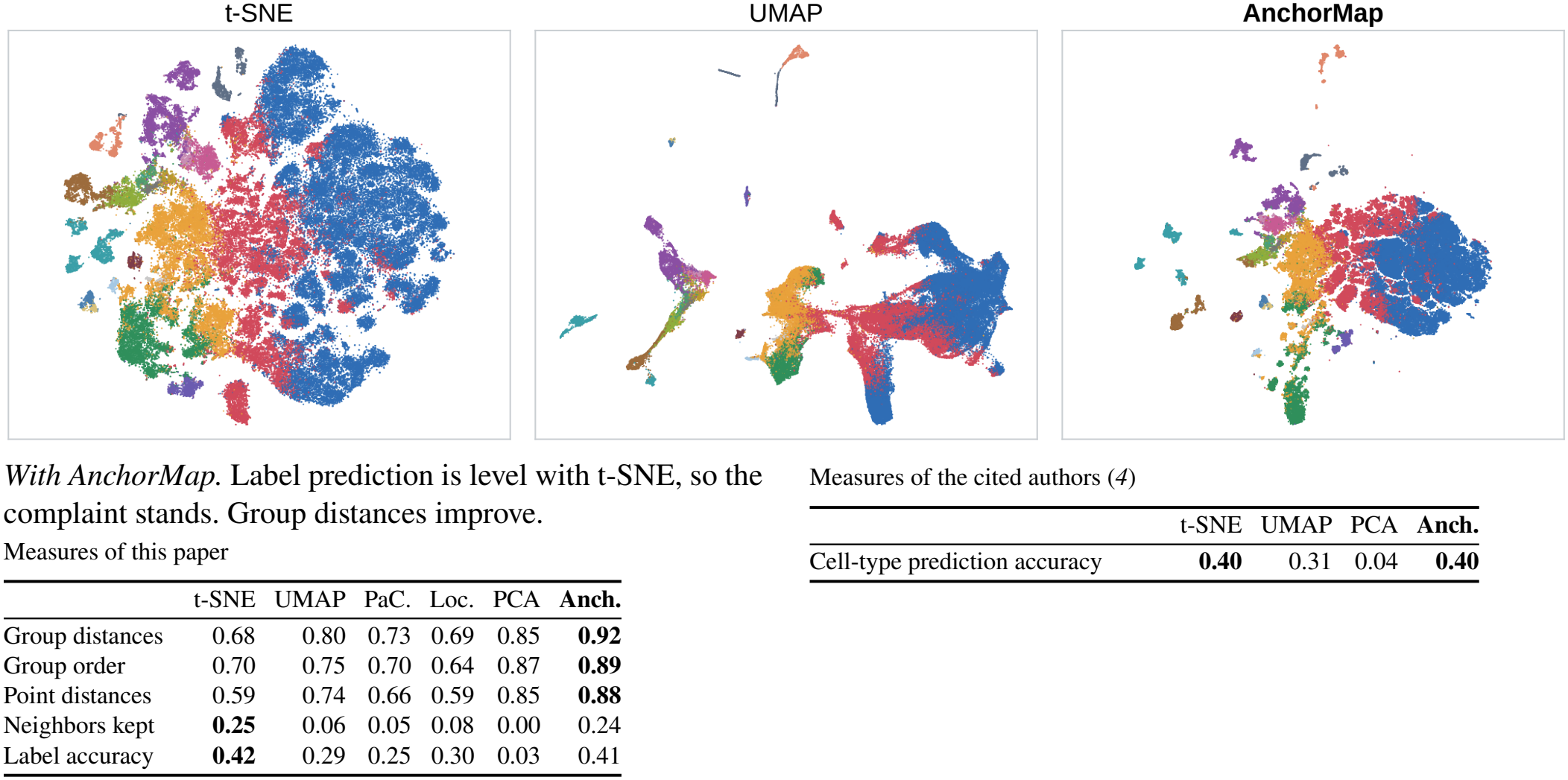

**Case 7. Embryonic forebrain.** 1,711 points (*59*), colored by stage of differentiation.

*The complaint.* “Both linear (PCA) and nonlinear (t-SNE/UMAP) methods exhibit these distortions, and warp existing cell-cell relationships or suggest new ones not present in the underlying data…” (*34*) Neighborhoods are lost on the way to two dimensions, and velocity arrows drawn on the map inherit the loss.

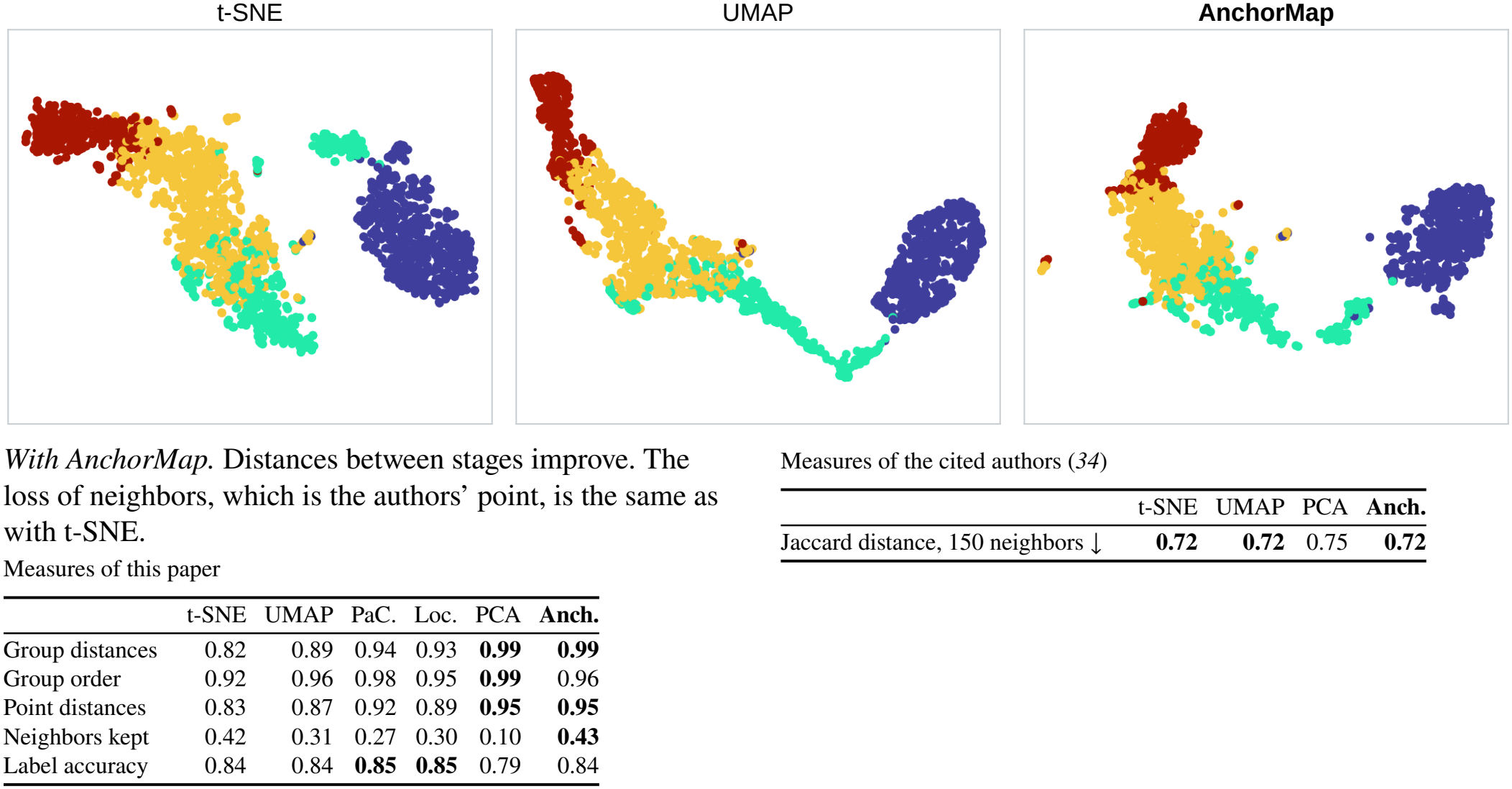

**Case 8. Hippocampal interneurons.** 3,663 points (*60*), colored by cell class.

*The complaint.* “Such methods exhibit local optima, raising the possibility that apparent continuity only occurs for particular initialization conditions.” (*60*) These interneurons form a continuum, and a bridge on the map may be an accident of the run.

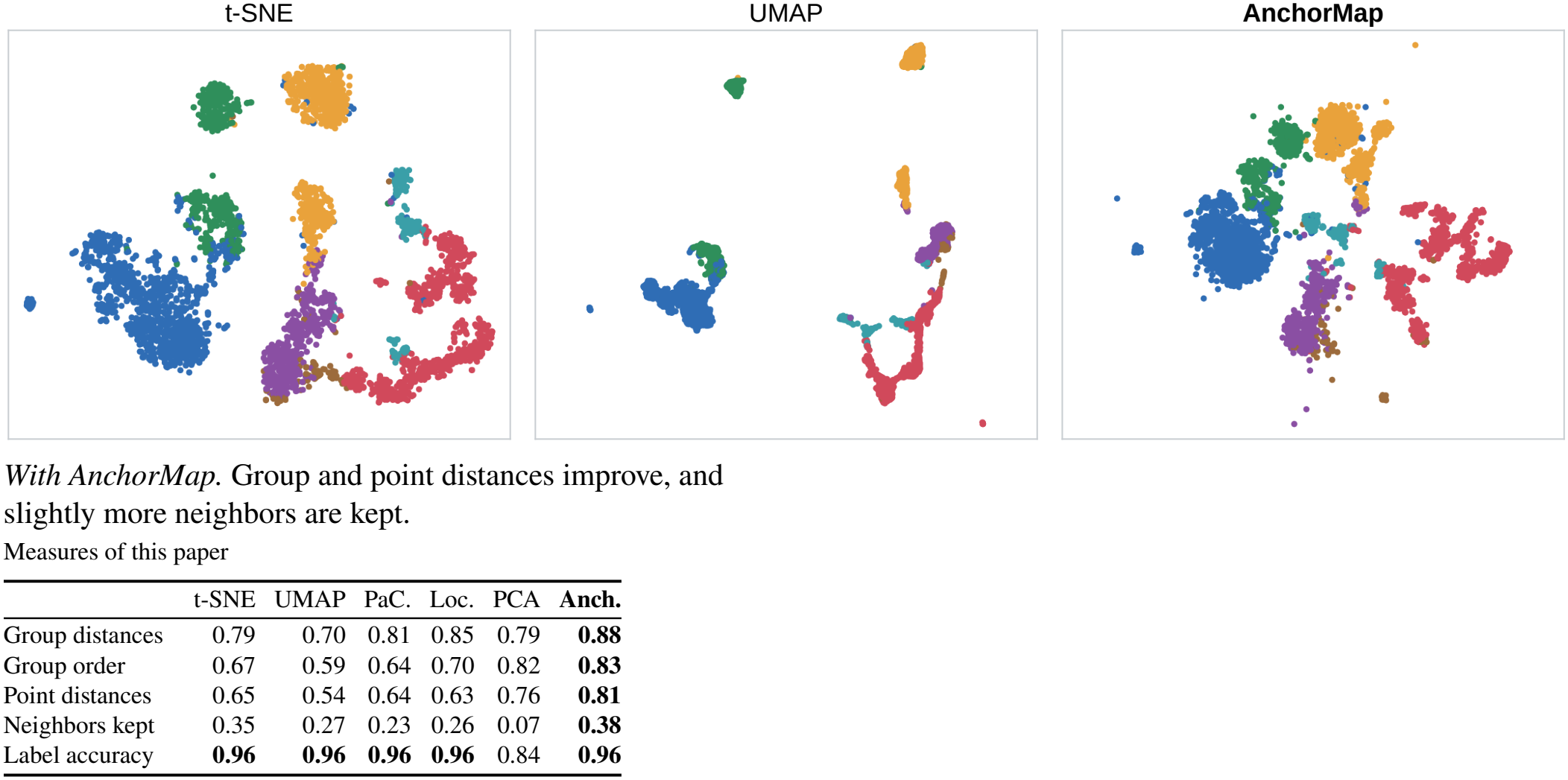

**Case 9. Human Genome Diversity Panel.** 929 points (*41*), colored by world region.

*The complaint.* “However, global geometry appeared to be poorly preserved in t-SNE and UMAP latent spaces.” (*61*) Distances on a map of genomes should follow geography.

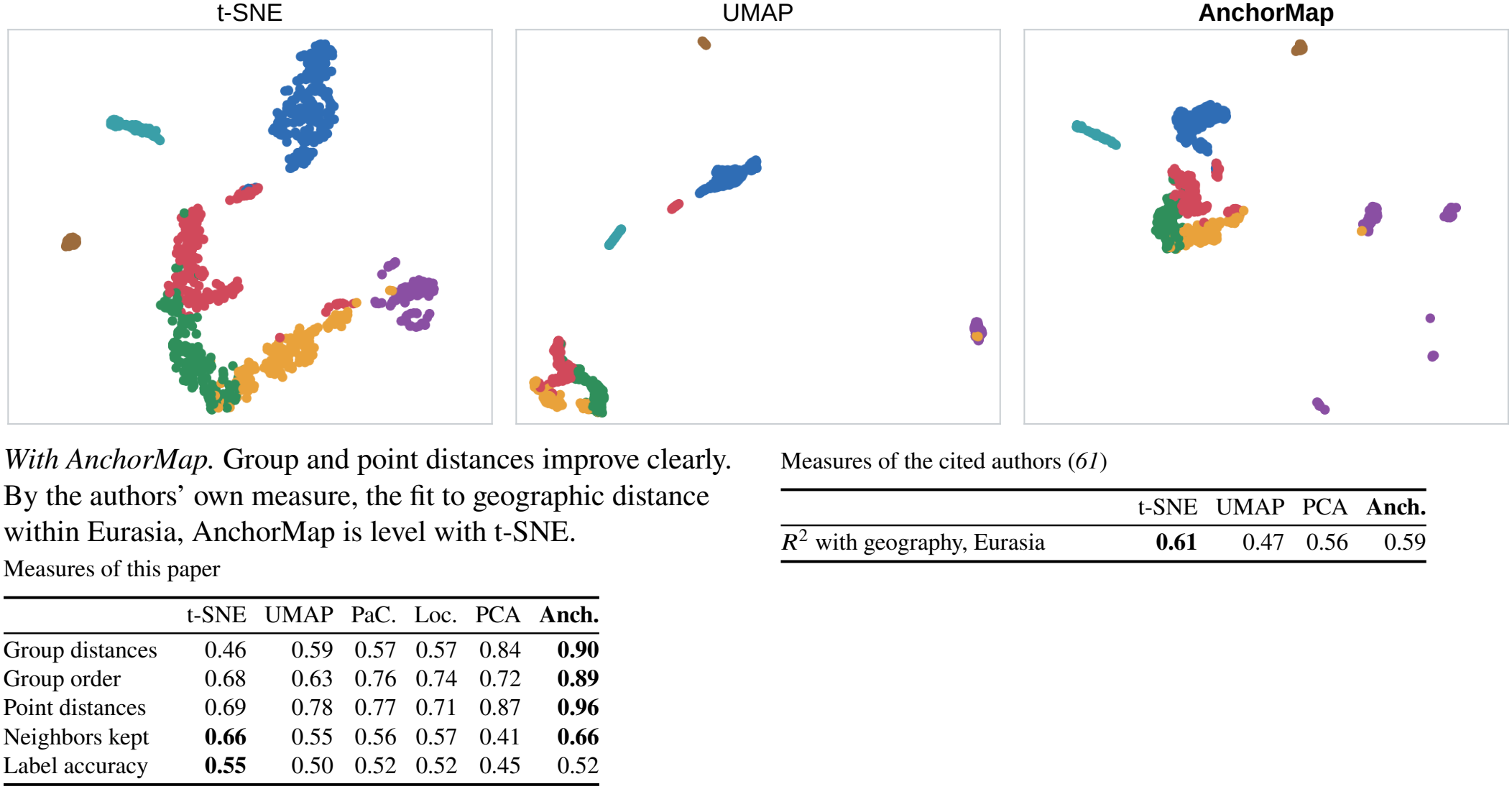

**Case 10. Human bone marrow.** 30,672 points (*42*), colored by cell type.

*The complaint.* “For this dataset, cell types Prog_RBC and Prog_MK should be close to each other, but UMAP with 50 PCs places points belonging to these two cell types far away from each other.” (*9*) Two related progenitors are drawn apart.

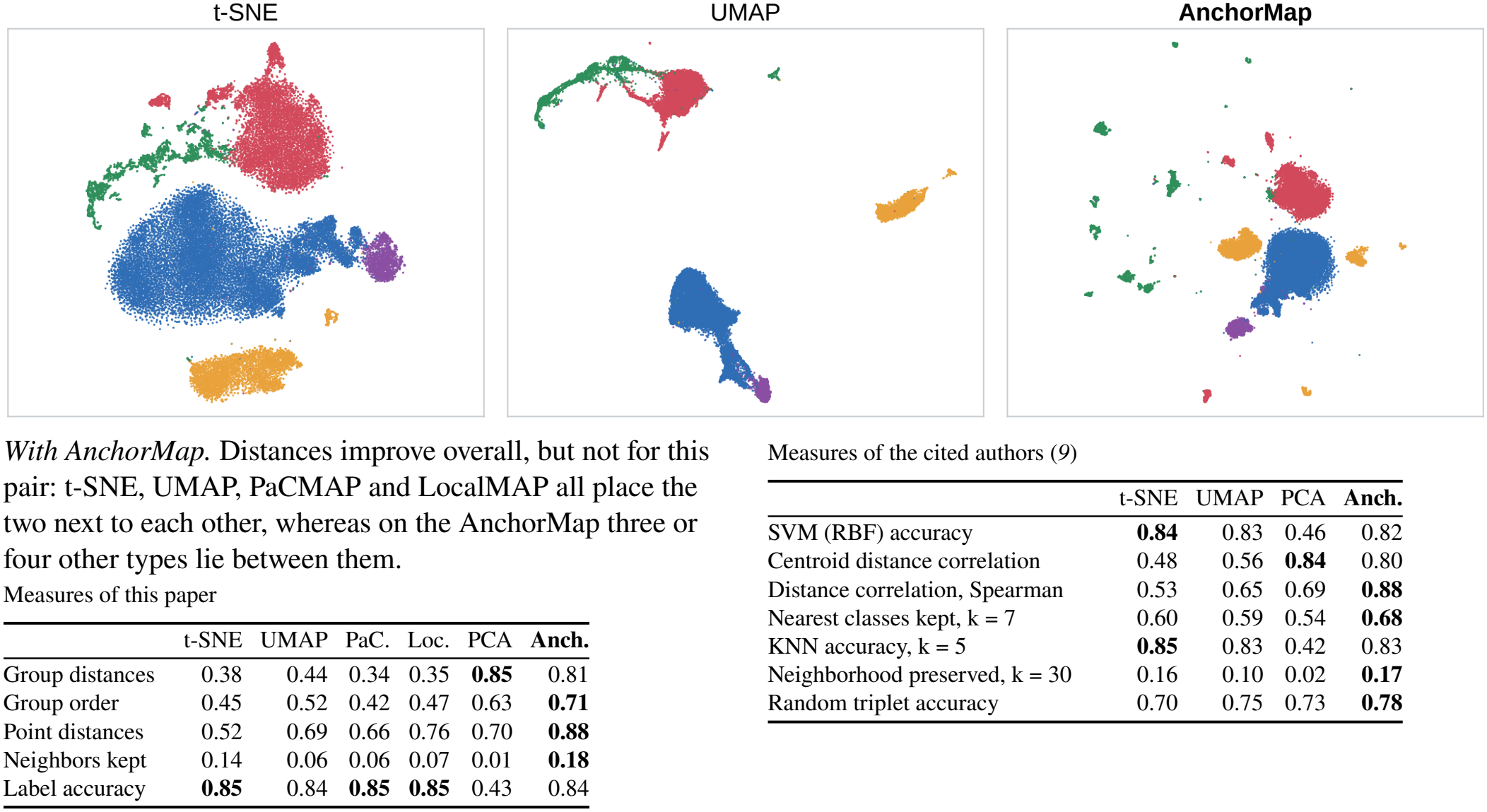

**Case 11. Human brain regions.** 893 points (*38*), colored by brain division.

*The complaint.* “The low correlations in the t-SNE and UMAP embeddings result from the plateaus in large distances, which indicates that the global structures of data are not well preserved.” (*37*) Beyond a certain distance everything looks equally far.

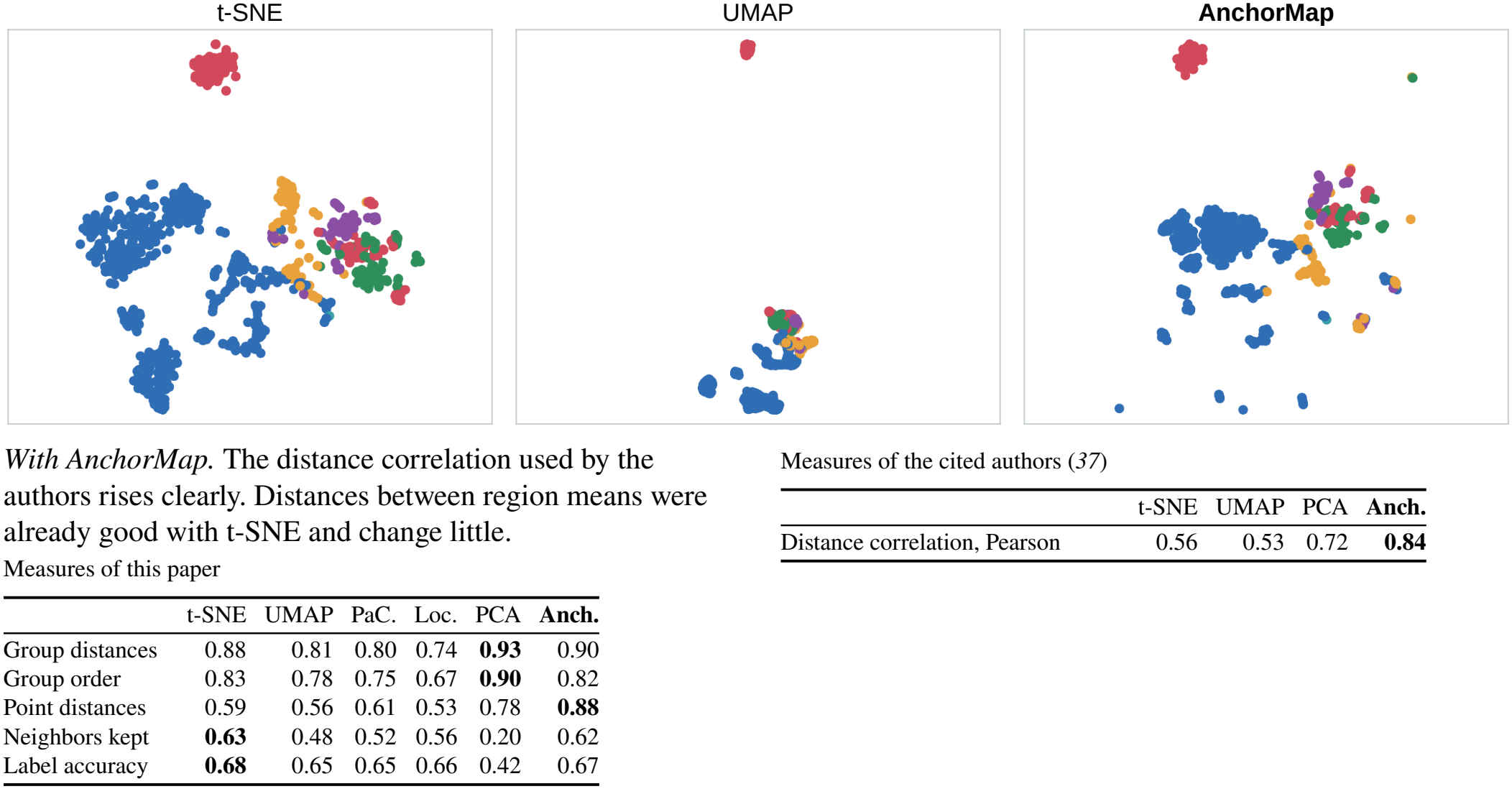

**Case 12. Hypothalamus, 10x.** 41,580 points (*62*), colored by cell types.

*The complaint.* “… the prediction of a cell’s label (cell type or condition) based on its neighbors is consistently worse in the 2D embedding space than in higher dimensional representations…” (*4*) Labels are predicted worse from a map than from the data.

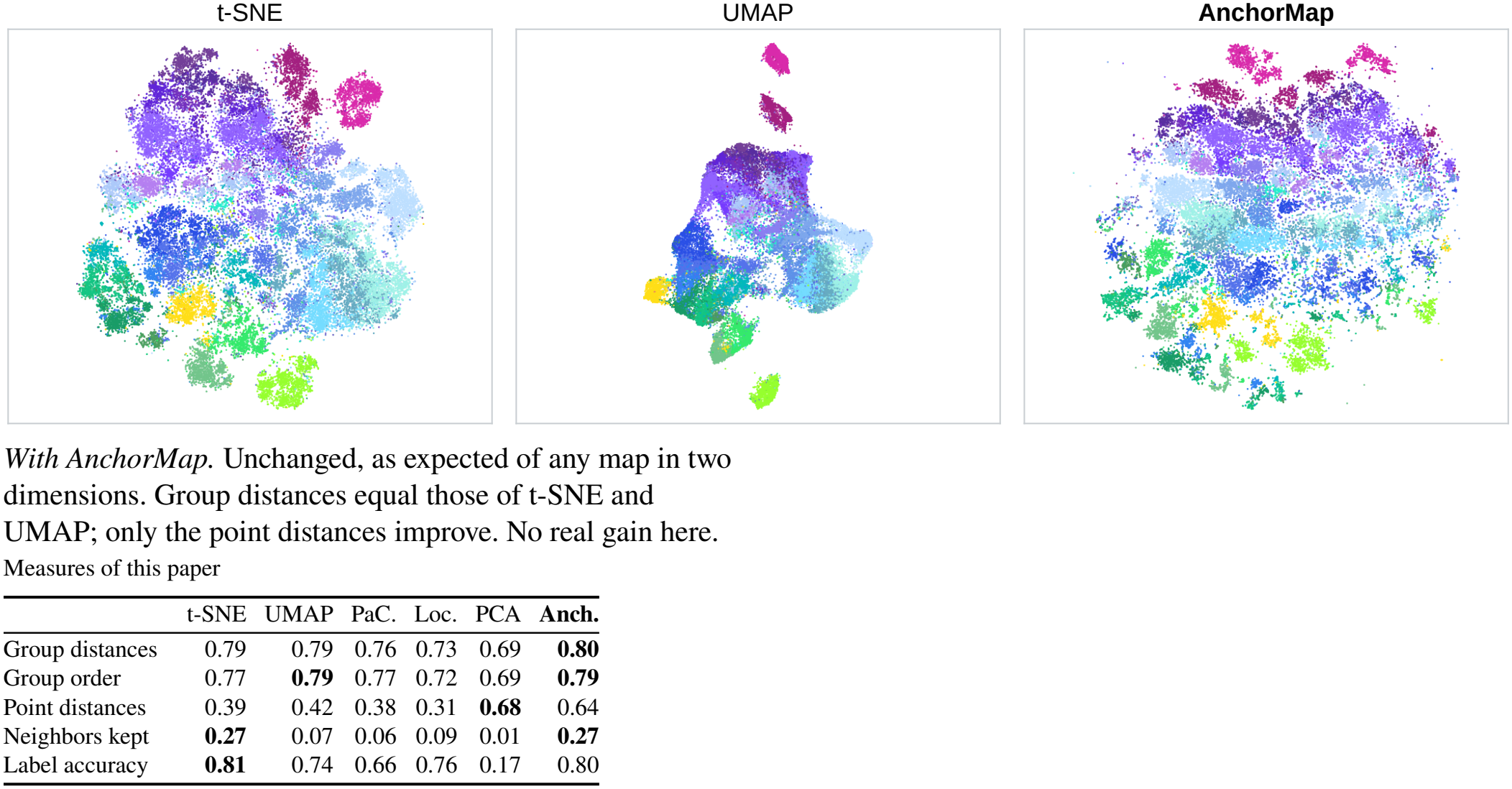

**Case 13. Hypothalamus, SMART-seq.** 3,850 points (*62*), colored by cell types.

*The complaint.* “Thus, Picasso can quantitatively represent these visually inferred characteristics similarly to, or better than, the respective t-SNE/UMAP embeddings, while producing arbitrary shapes.” (*4*) The same complaint on the third dataset, neurons of the hypothalamus.

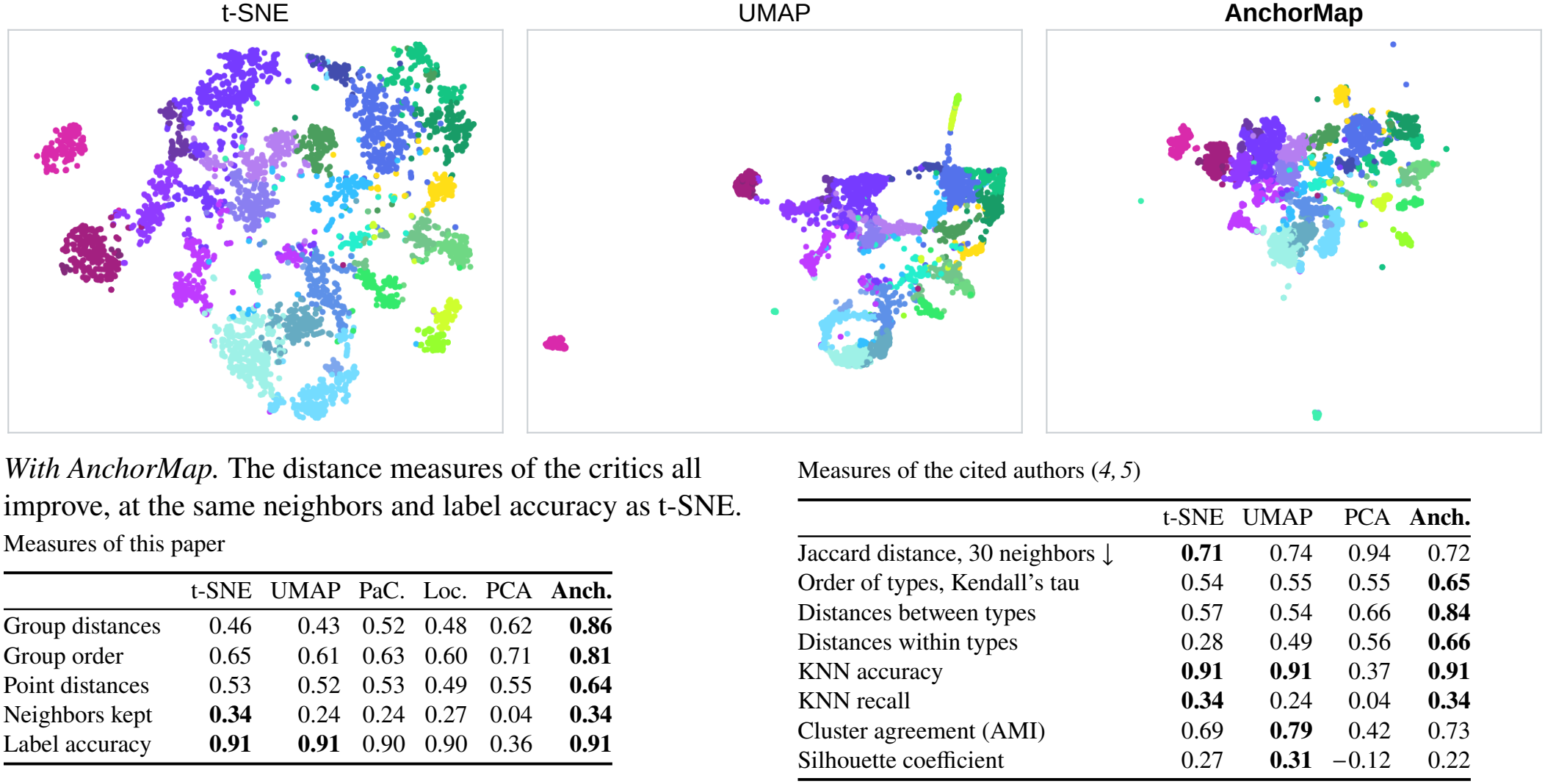

**Case 14. Influenza H3N2, 2016–2018.** 1,523 points (*40*), colored by clade.

*The complaint.* “Neither t-SNE nor UMAP maintain a linear relationship between pairwise Euclidean and genetic distances across the observed range of genetic distances.” (*40*) A map of virus genomes should show how far two clades have drifted apart.

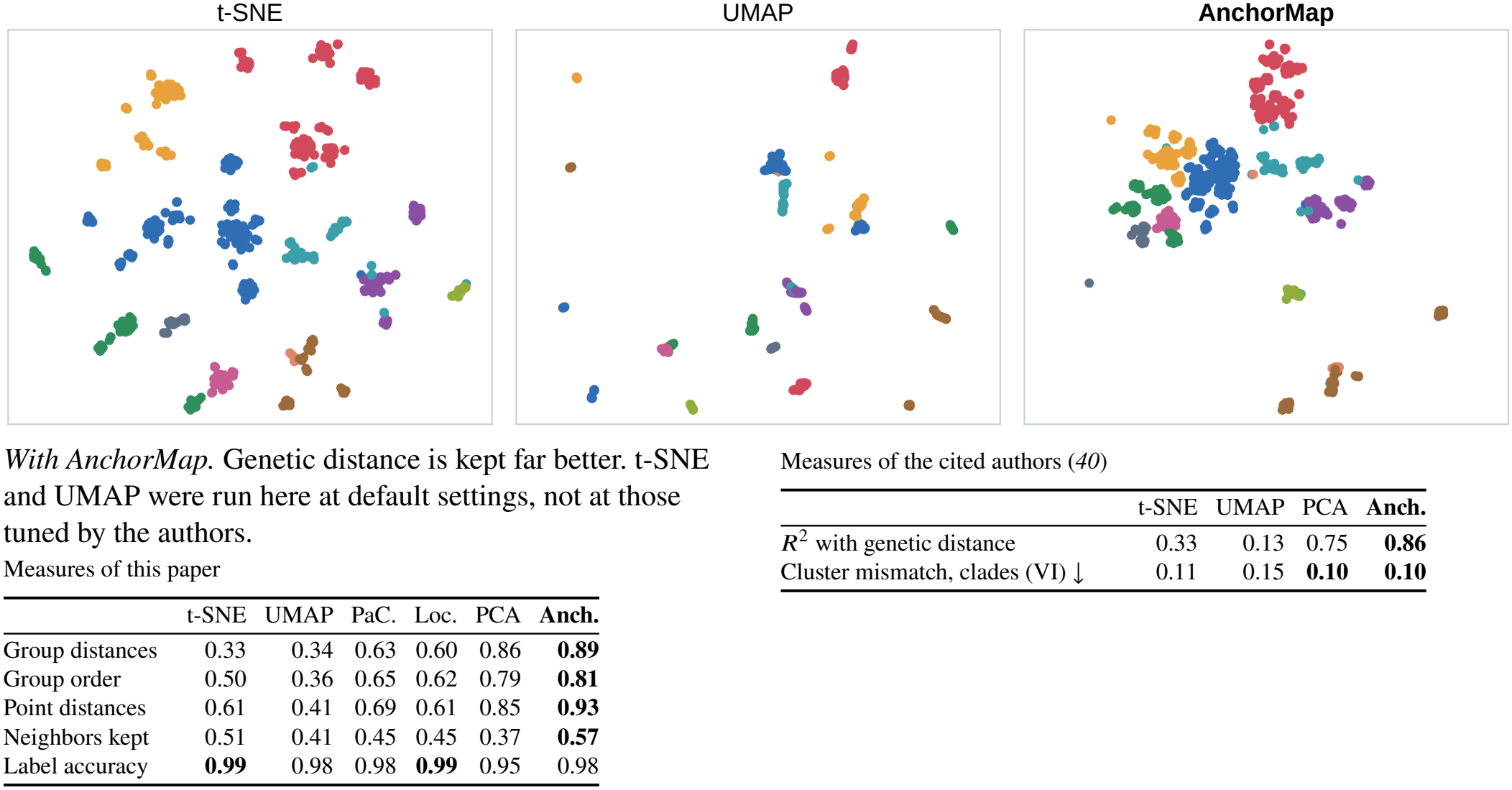

**Case 15. Influenza H3N2, 2018–2020.** 1,073 points (*40*), colored by clade.

*The complaint.* “Neither t-SNE nor UMAP maintain a linear relationship between pairwise Euclidean and genetic distances across the observed range of genetic distances.” (*40*) The same complaint for later influenza seasons.

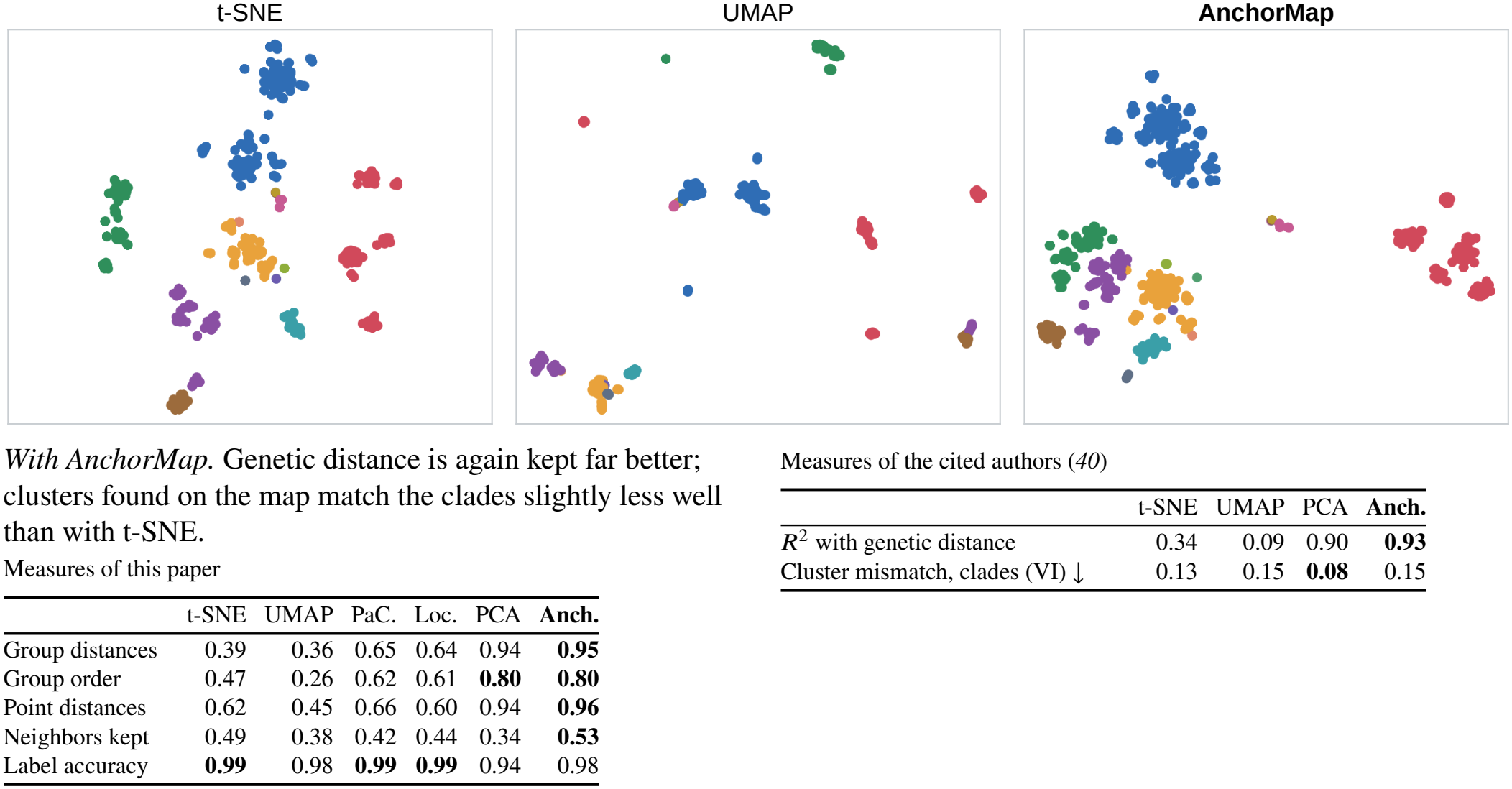

**Case 16. Motor cortex, MERFISH, all slices.** 280,327 points (*57*), colored by cell types.

*The complaint.* “Thus, Picasso can quantitatively represent these visually inferred characteristics similarly to, or better than, the respective t-SNE/UMAP embeddings, while producing arbitrary shapes.” (*4*) The critics used one slice; we repeat their test on all slices, 280,327 cells.

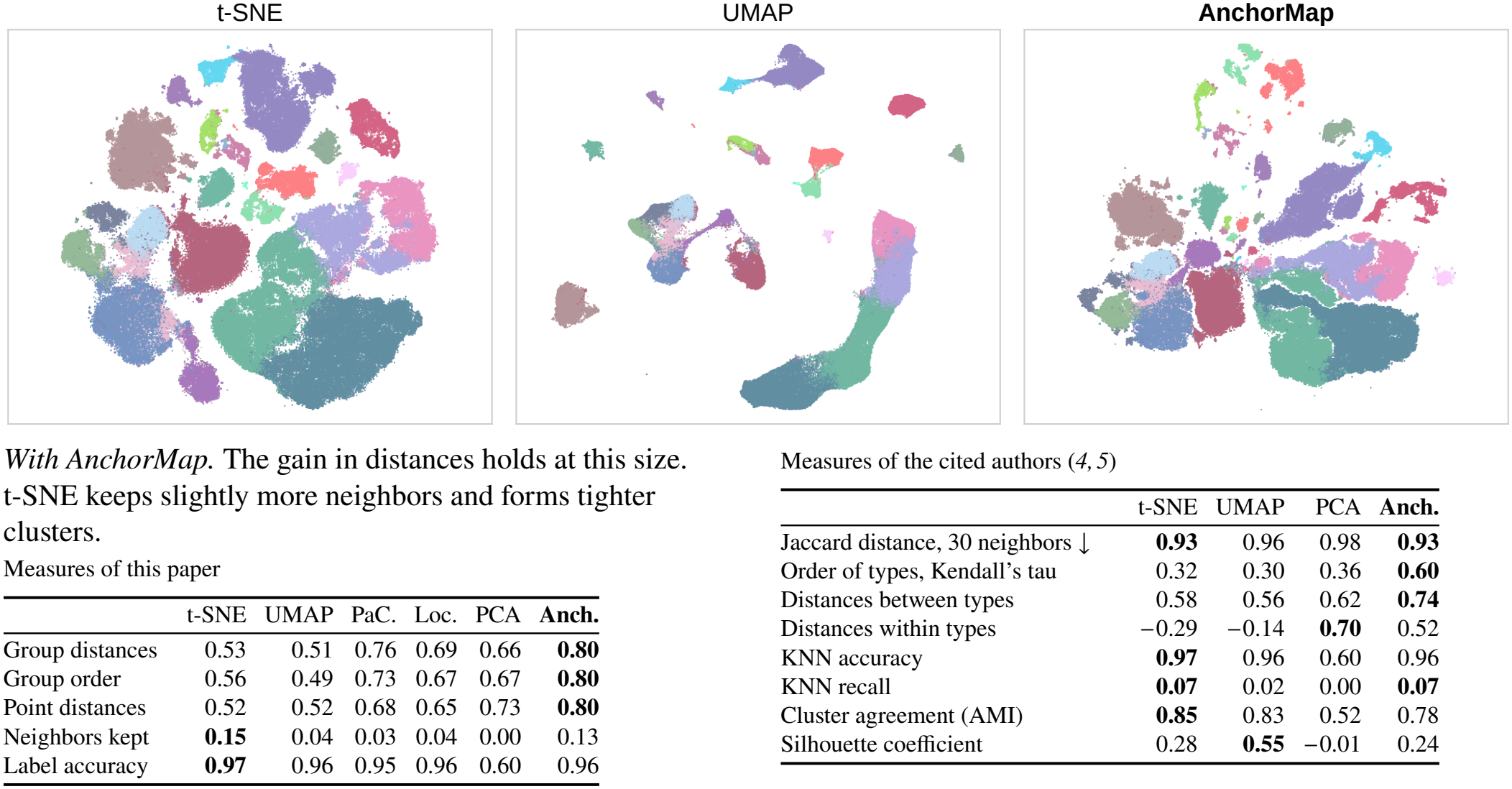

**Case 17. Motor cortex, MERFISH, one slice.** 6,963 points (*57*), colored by cell types.

*The complaint.* “Thus, Picasso can quantitatively represent these visually inferred characteristics similarly to, or better than, the respective t-SNE/UMAP embeddings, while producing arbitrary shapes.” (*4*) Distances between cell types are so distorted that a drawn shape scores as well as t-SNE or UMAP.

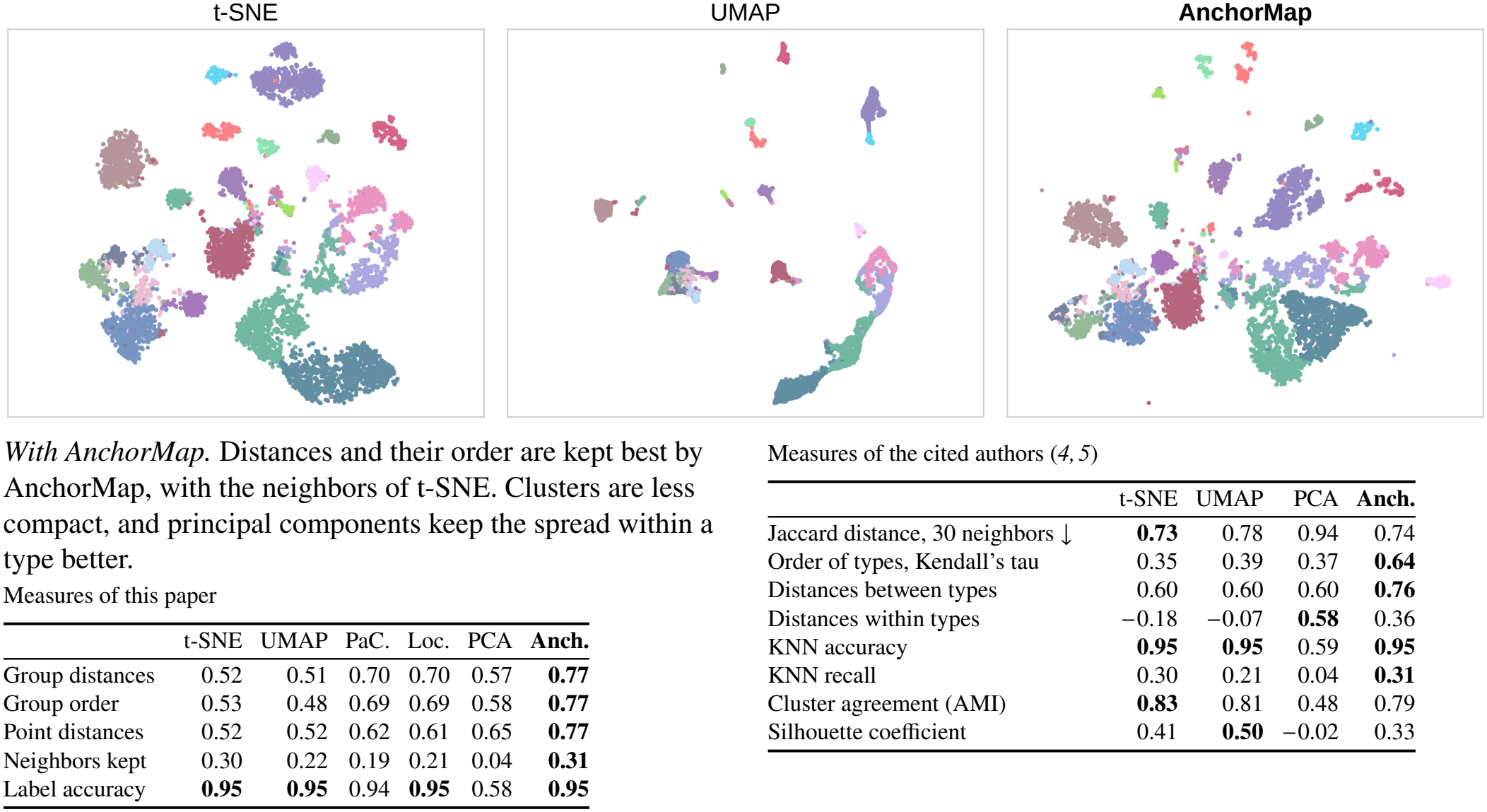

**Case 18. Mouse cortex.** 23,822 points (*43*), colored by cell types, in the colors of the study.

*The complaint.* “This means that the relative position of clusters on the t-SNE plot is almost arbitrary and depends on random initialisation more than on anything else.” (*3*) The classes of cortical cells are related by a known tree, which a map should show.

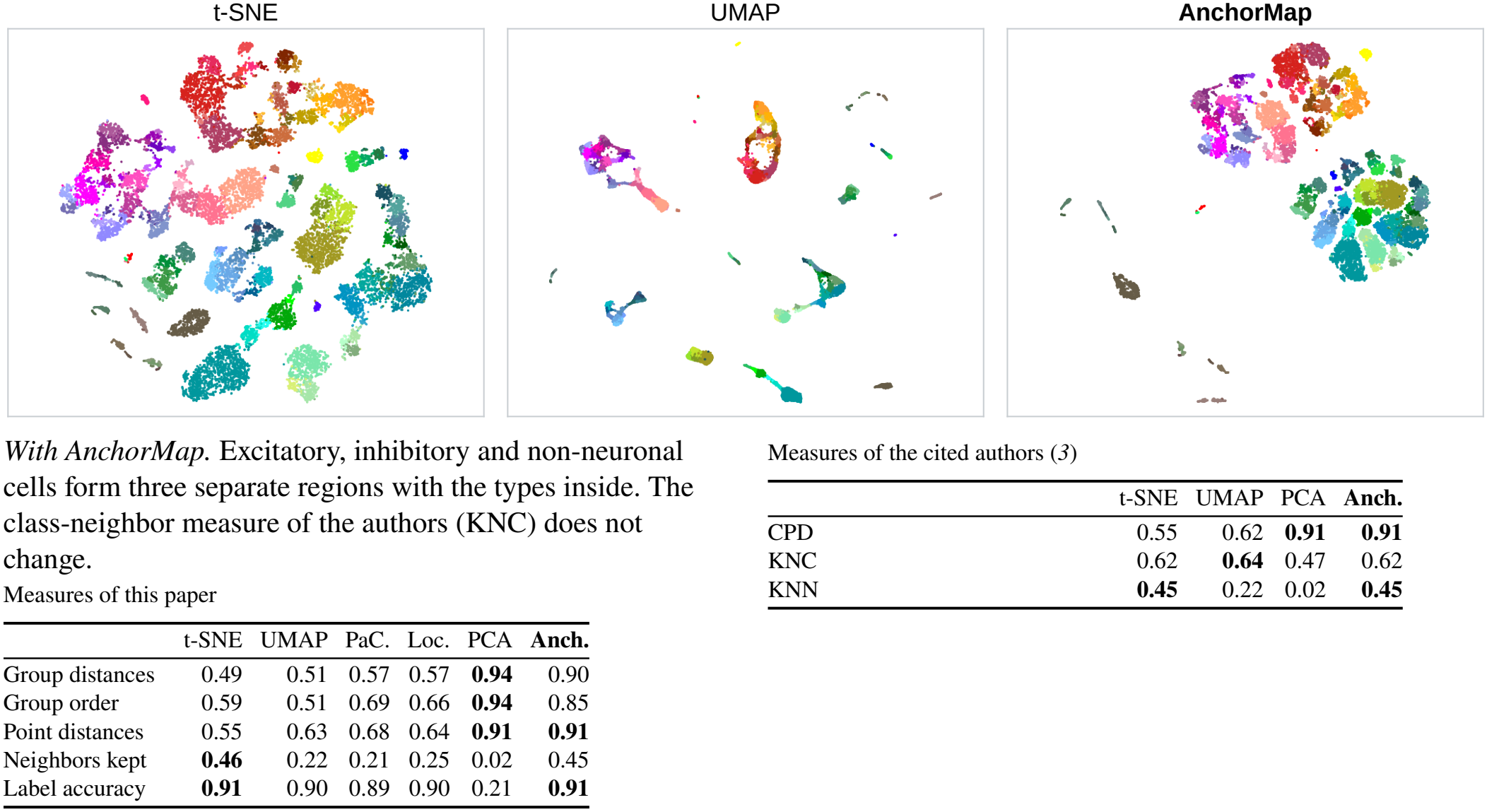

**Case 19. Mouse embryo, day 8.5.** 6,205 points (*63*), colored by cell types.

*The complaint.* “Thus, Picasso can quantitatively represent these visually inferred characteristics similarly to, or better than, the respective t-SNE/UMAP embeddings, while producing arbitrary shapes.” (*4*) The same complaint on the second dataset of that study.

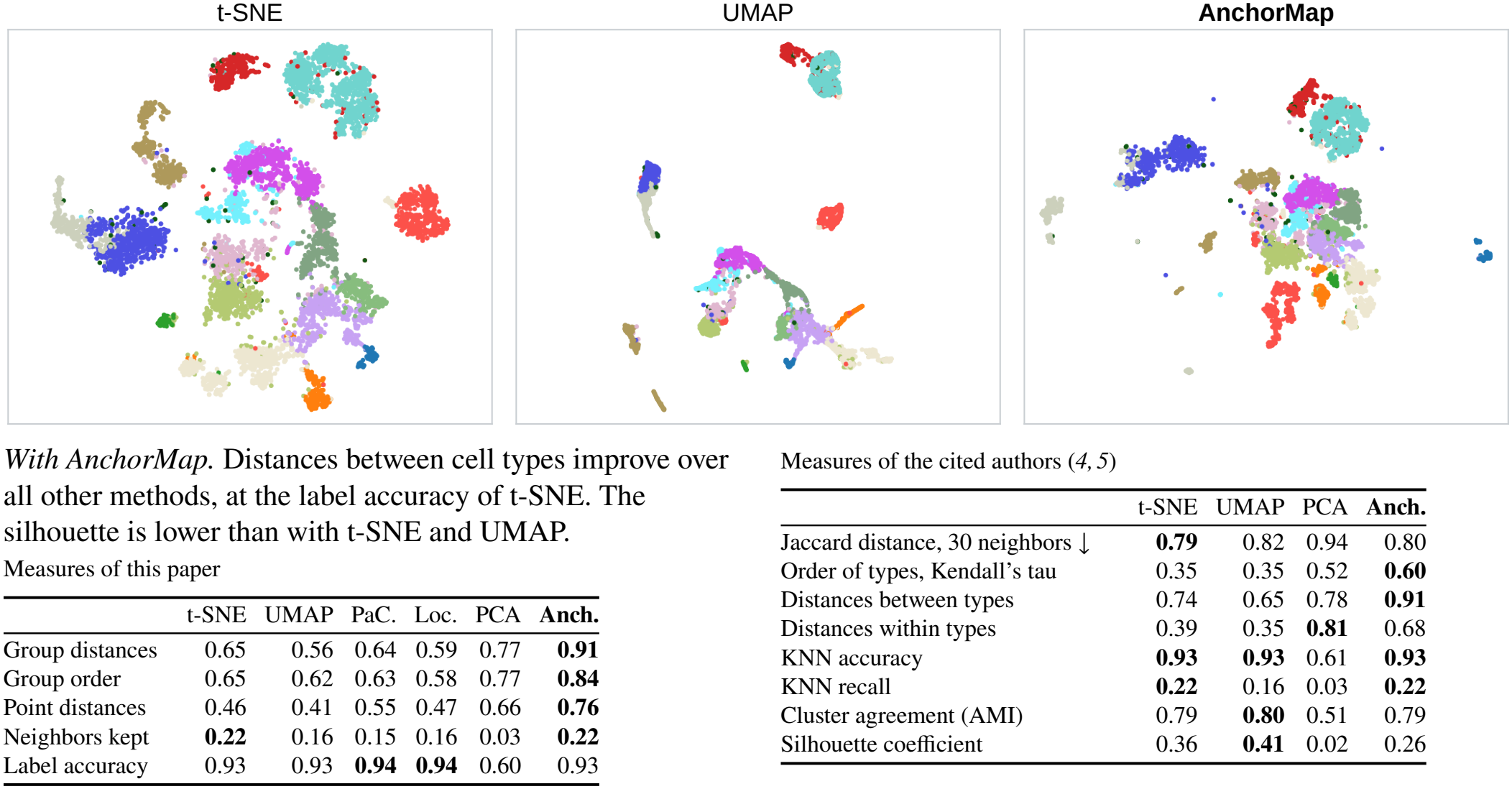

**Case 20. SARS-CoV-2, 2020–2022.** 1,736 points (*40*), colored by clade.

*The complaint.* “Neither t-SNE nor UMAP maintain a linear relationship between pairwise Euclidean and genetic distances across the observed range of genetic distances.” (*40*) The same complaint for the first two years of the pandemic.

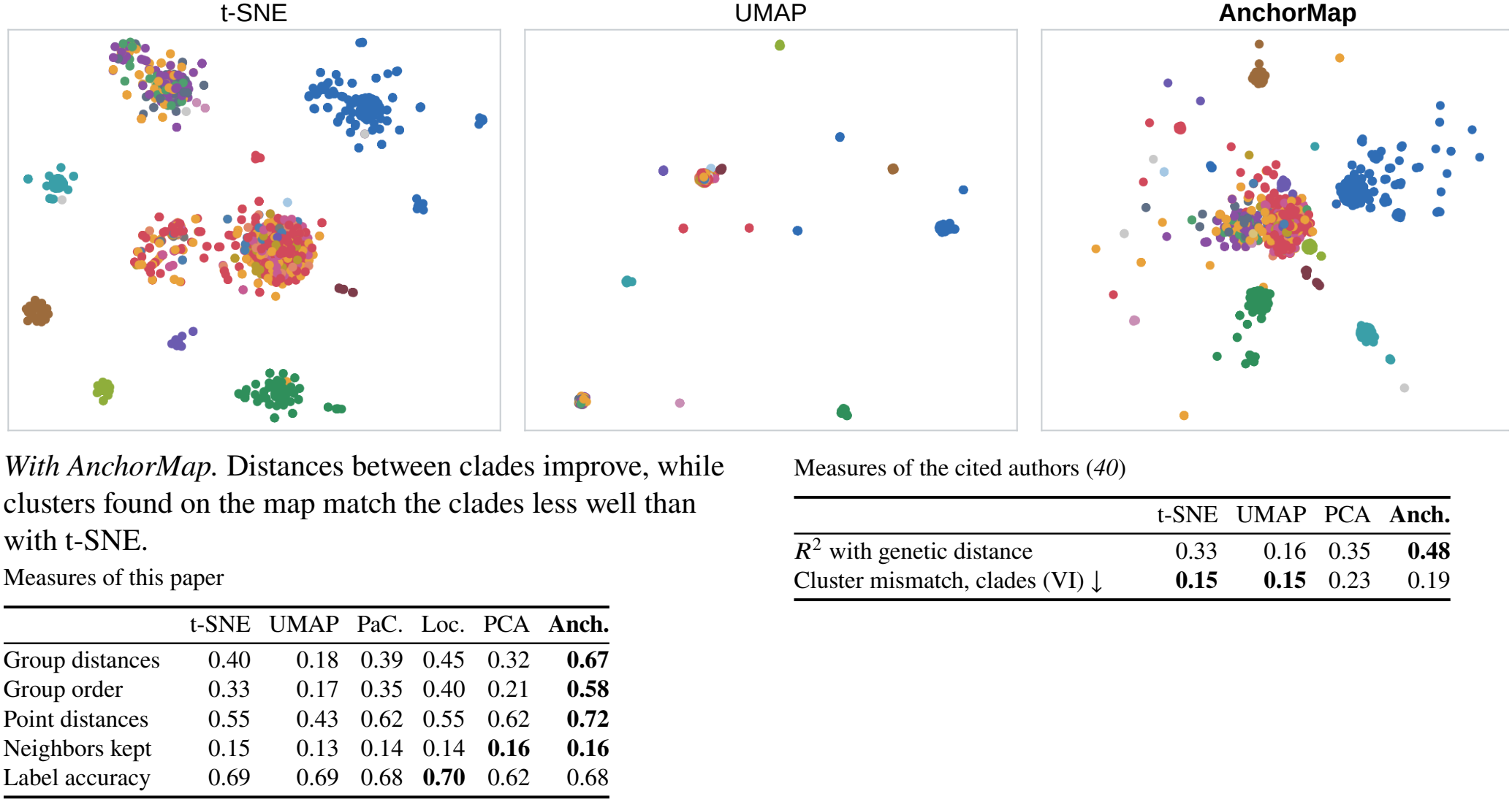

**Case 21. SARS-CoV-2, 2022–2023.** 2,464 points (*40*), colored by clade.

*The complaint.* “Neither t-SNE nor UMAP maintain a linear relationship between pairwise Euclidean and genetic distances across the observed range of genetic distances.” (*40*) The same complaint for the Omicron period, in which recombination blurs the clades.

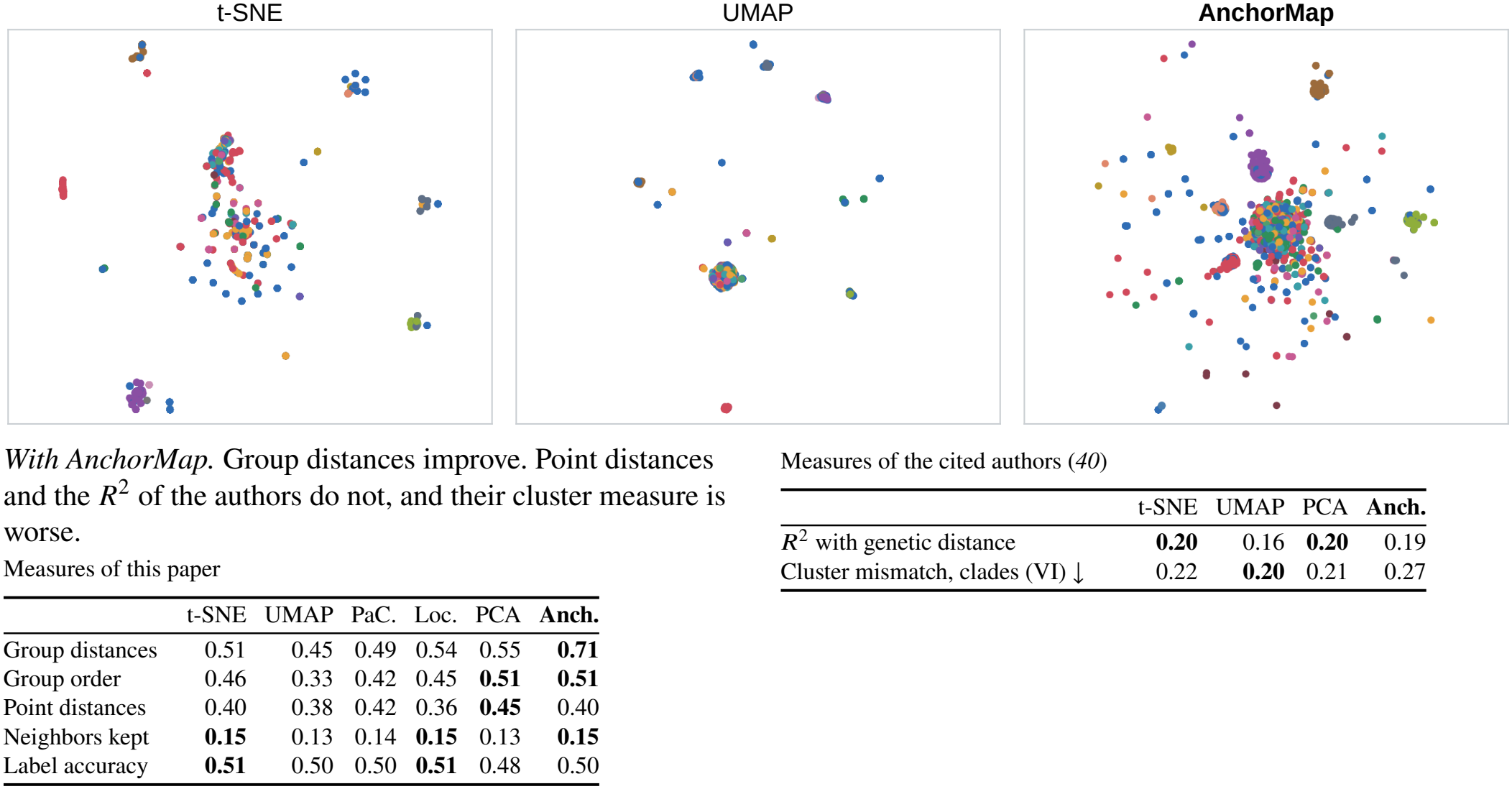

**Case 22. Simulated hierarchy.** 62,500 points (*9*), colored by clan (five clans of five families of five groups).

*The complaint.* “t-SNE, UMAP and TriMap do not perform well, since micro clusters from the same meso clusters are not placed together, whereas art-SNE and PacMAP perform better and ForceAtlas2 performs quite well.” (*9*) The right answer is known: groups nest in families, families in clans.

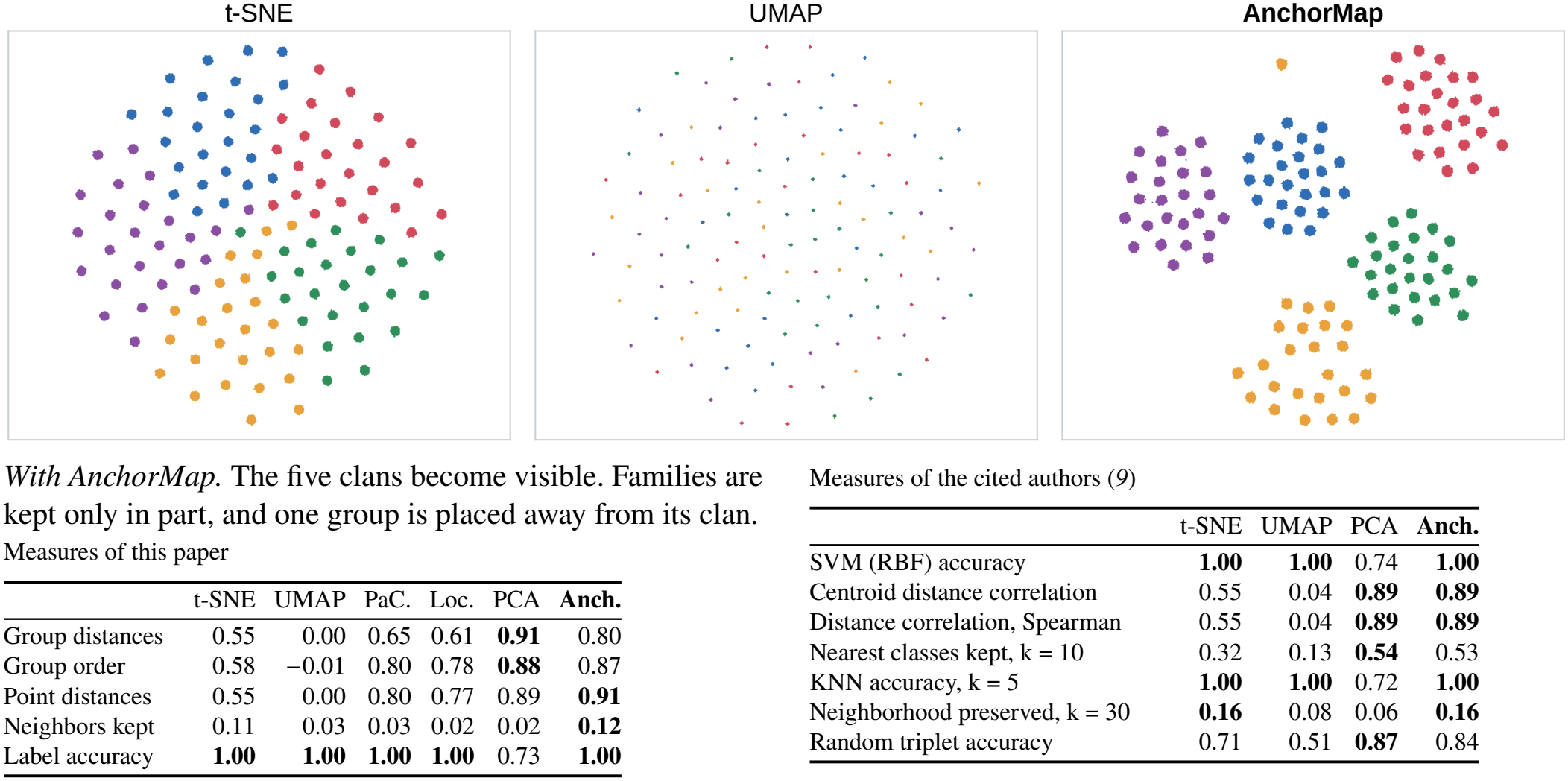

**Case 23. Bone marrow, mass cytometry.** 53,173 points (*47*), colored by lineage.

*The question.* In the cited study, distances between cell populations on a t-SNE correlated with the data at a median of 0.14. Our t-SNE, started from principal components, does better. (*48*)

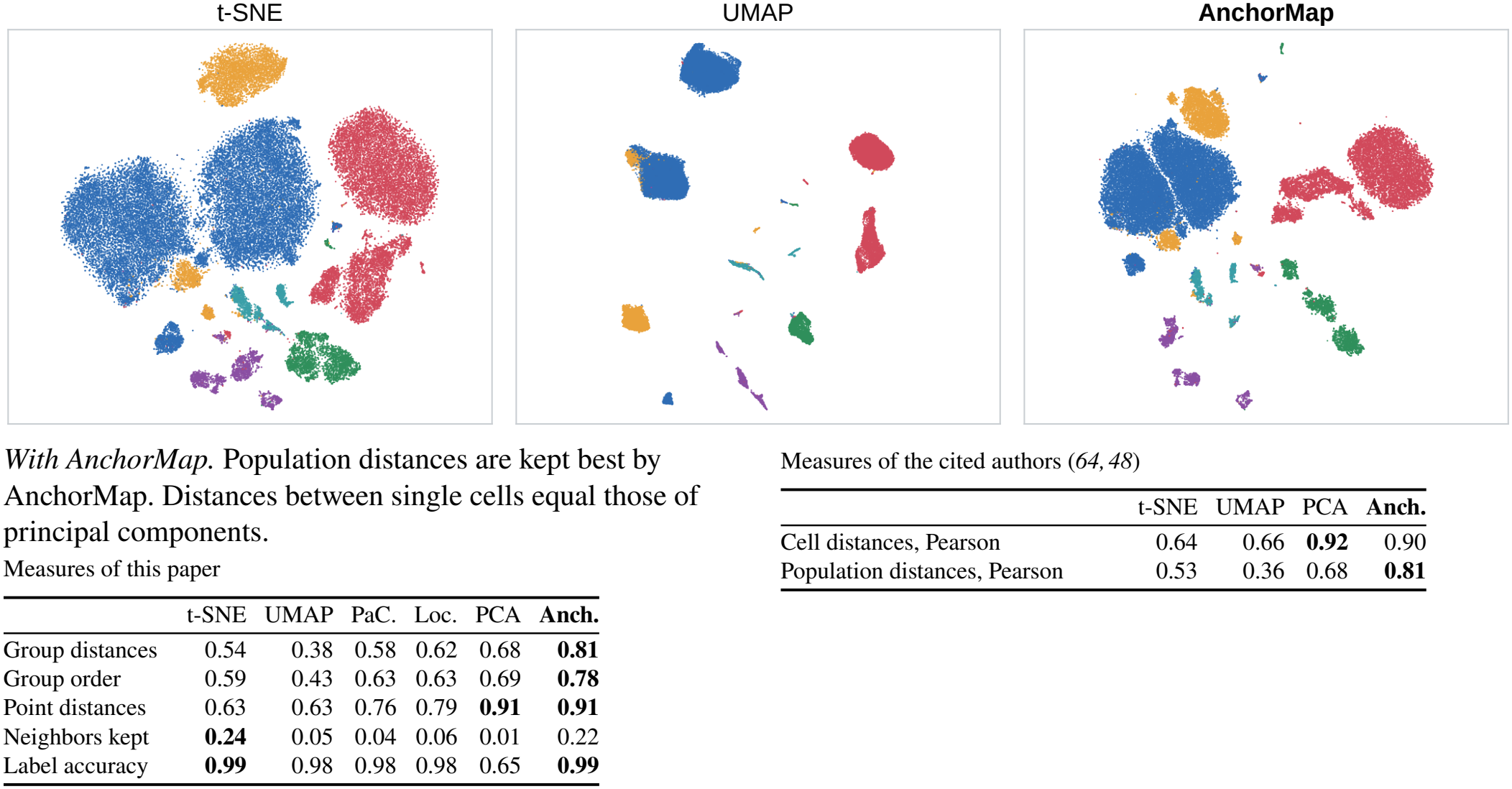

**Case 24. Cell cycle.** 288 points (*65*), colored by phase of the cell cycle.

*The question.* The cited study used these cells to compare maps by their silhouette. (*50*)

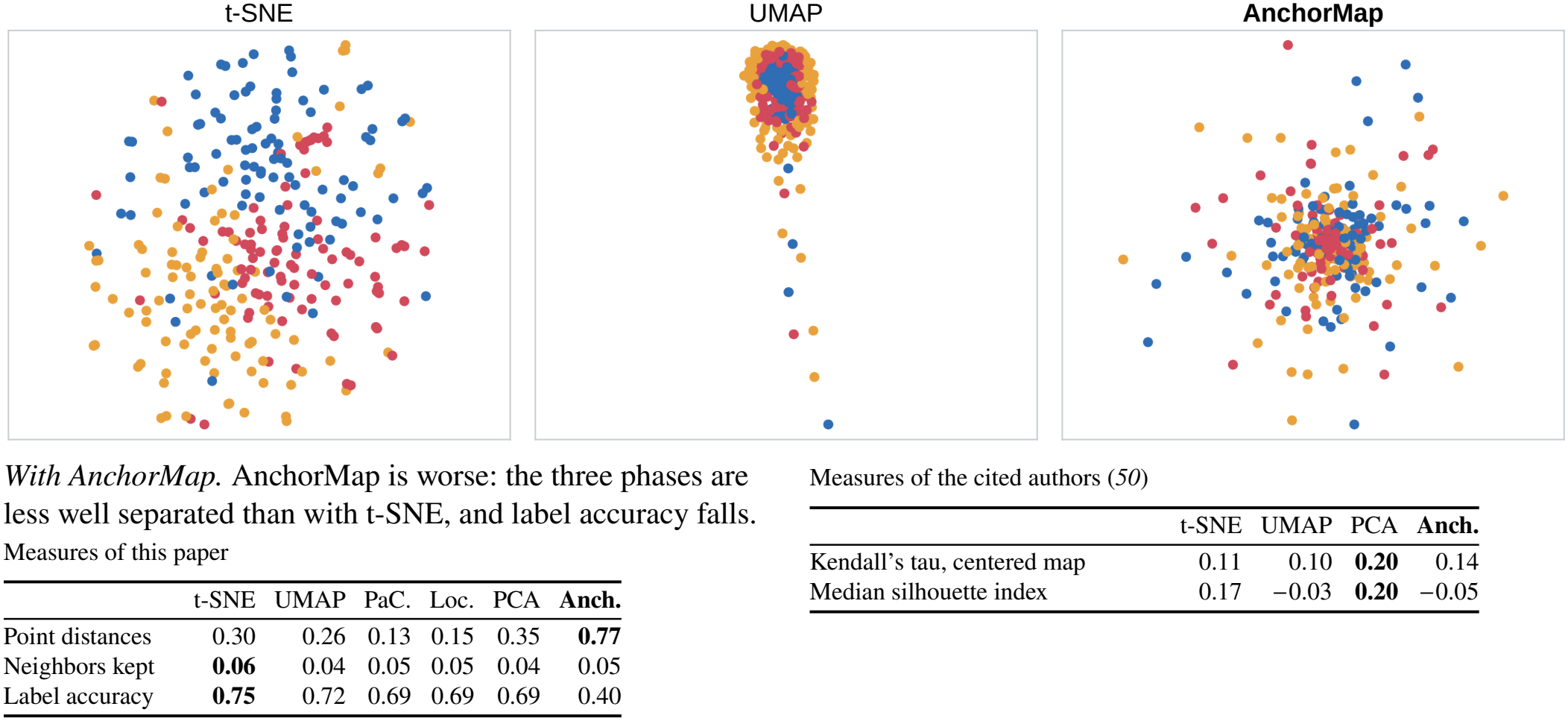

**Case 25. Keyboard microbiome.** 99 points (*66*), colored by person.

*The question.* The cited study used these samples to compare UMAP with principal coordinates. (*67*)

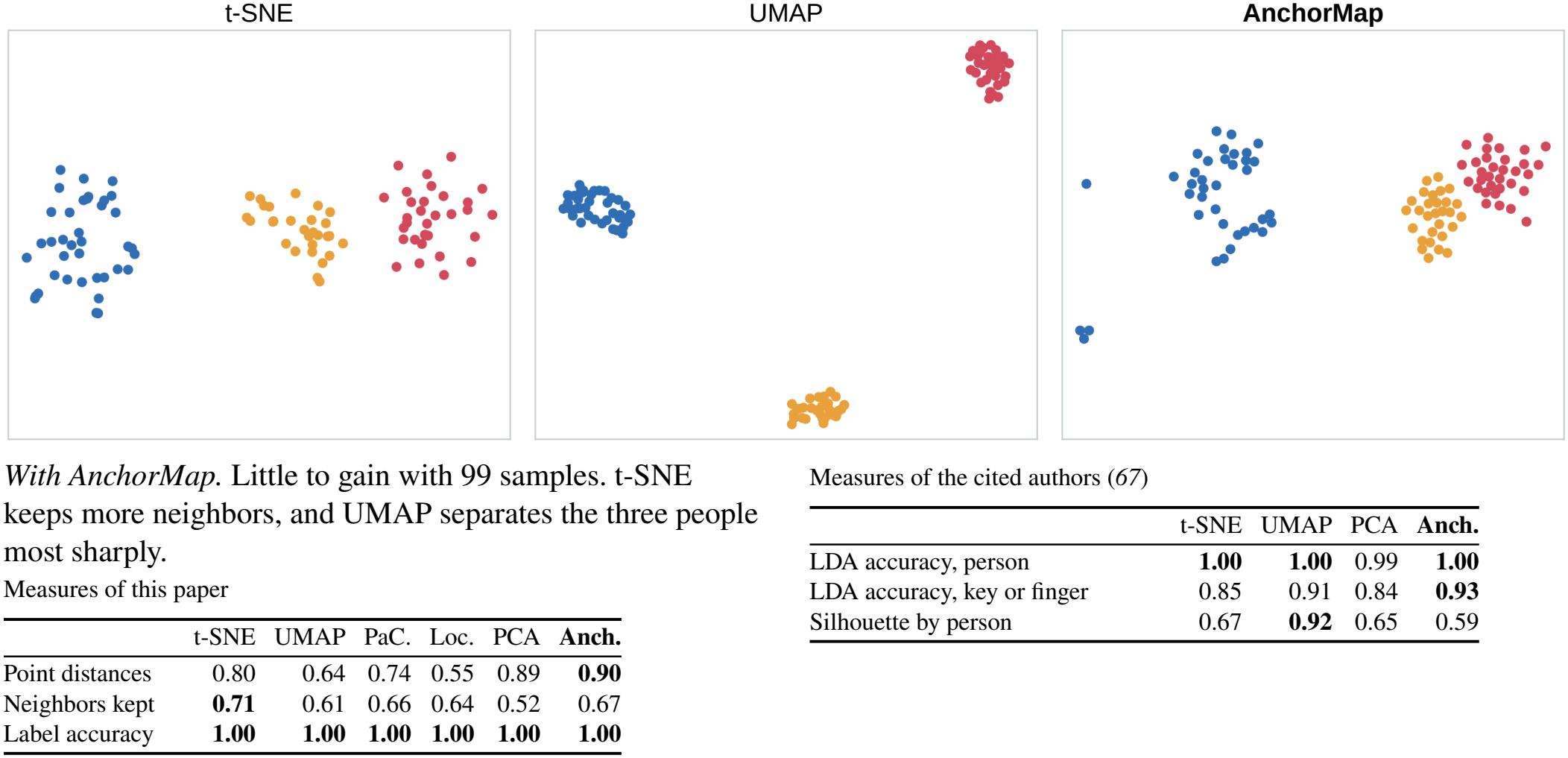

**Case 26. Rat hippocampus recording.** 10,178 points (*68*), colored by position on the track.

*The question.* The cited study asks whether a map of neural activity follows the position of the animal. (*69*)

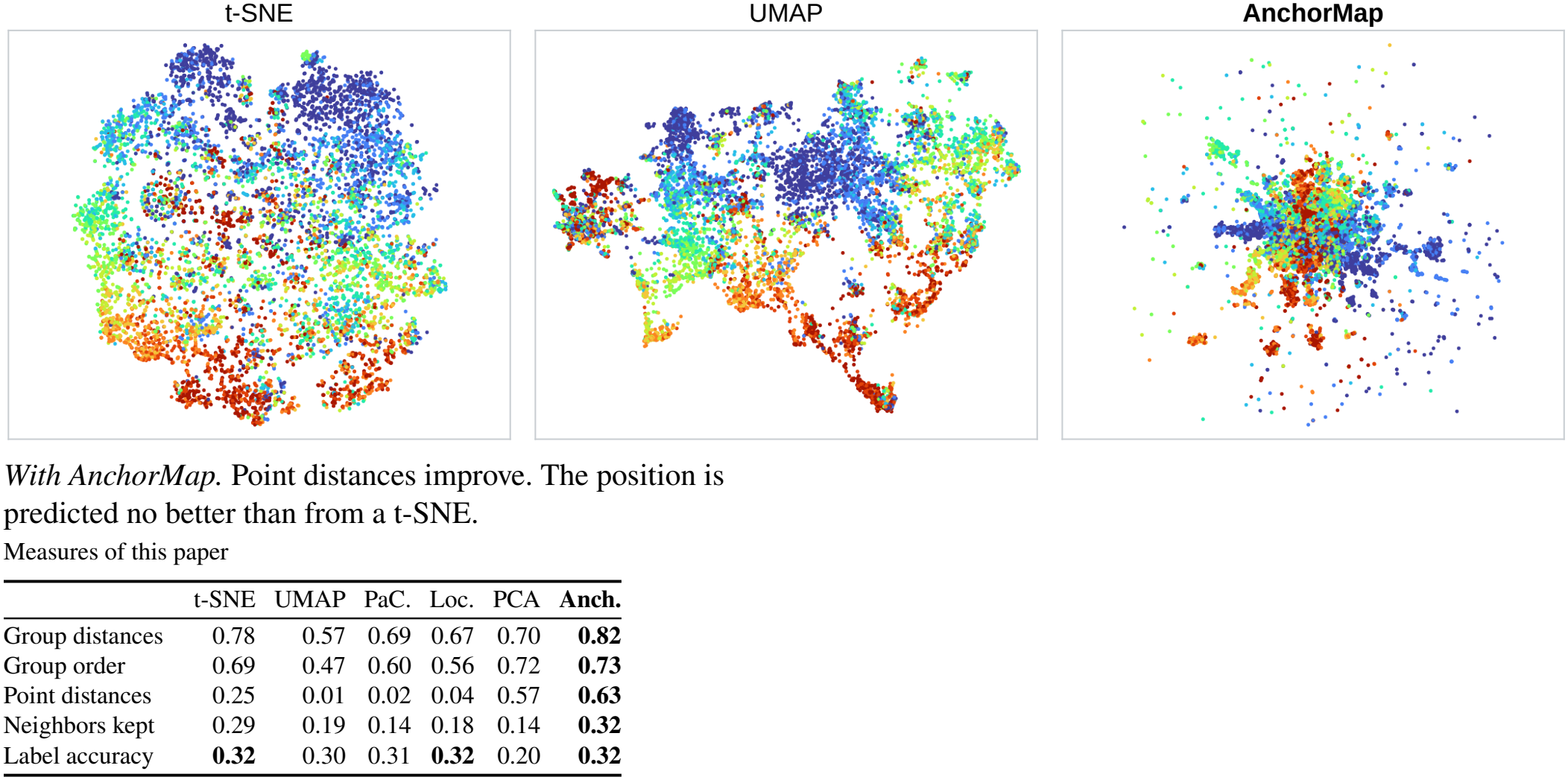

**Case 27. Soil microbiome.** 88 points (*70*), colored by acidity, blue (acid) to red.

*The question.* The cited study asked whether the first axis of a map follows soil acidity. (*67*)

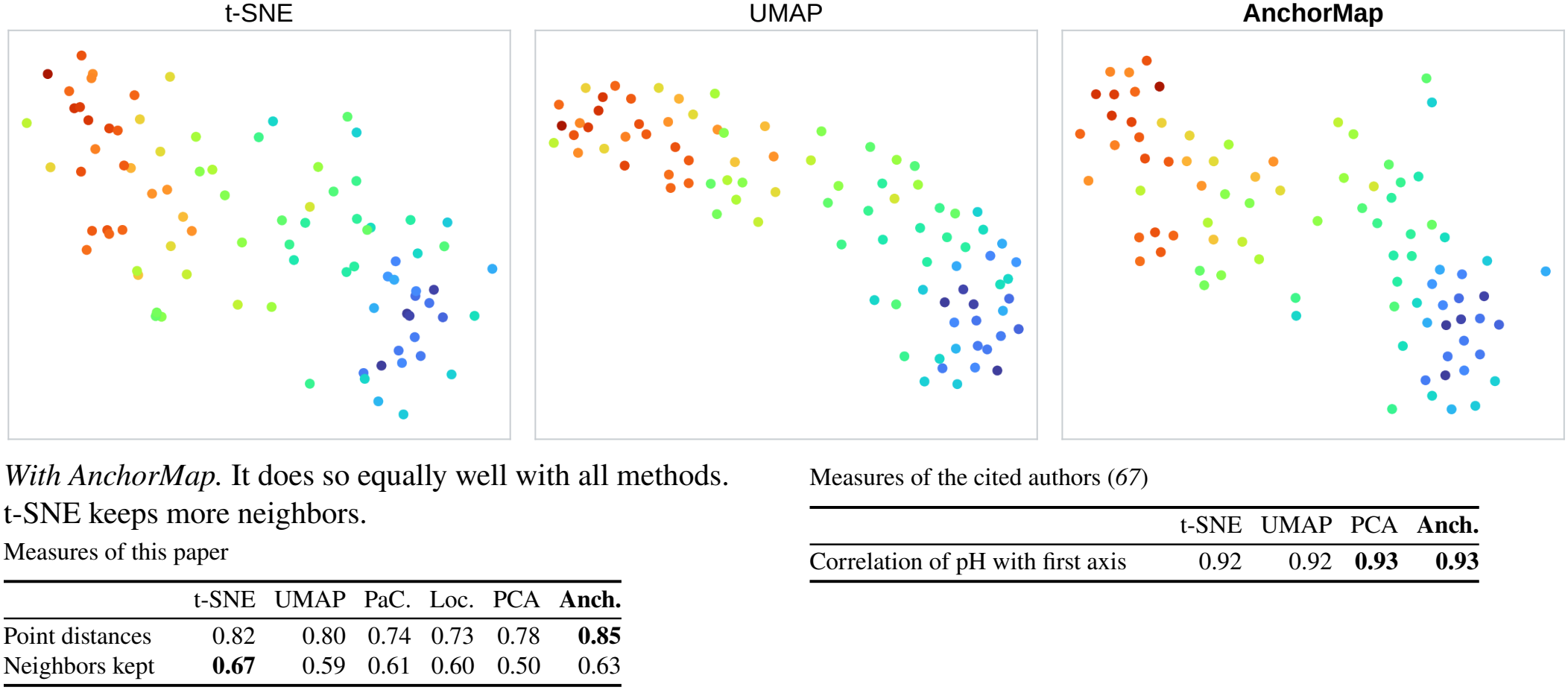

**Case 28. Stem-cell differentiation.** 421 points (*49*), colored by hours of differentiation, dark blue to dark red.

*The question.* The cited study asked whether a map orders the cells by time. (*50*)

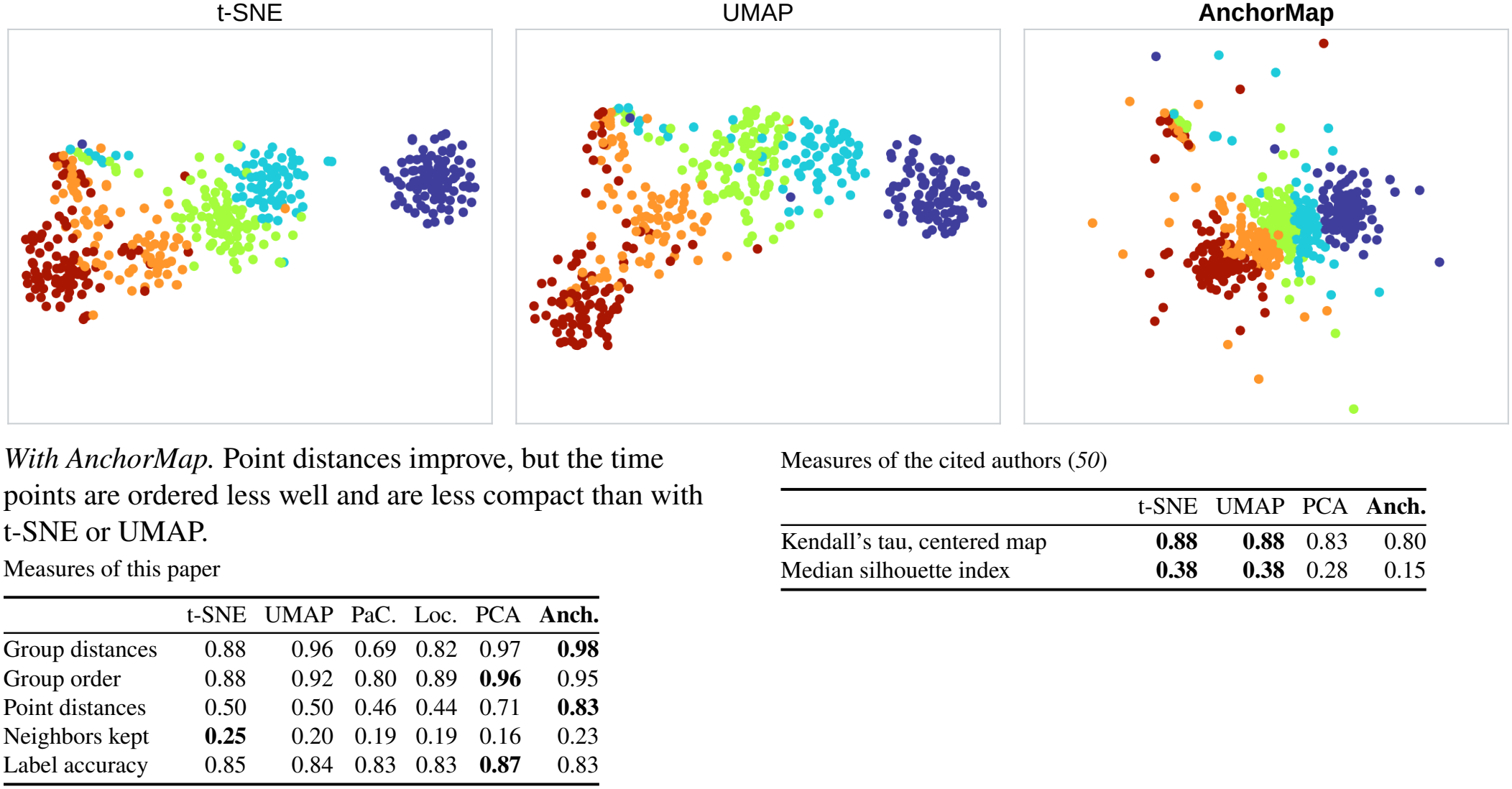

**Case 29. Cortical neurons by birth date.** 2,756 points (*71*), colored by time since the last division.

*The question.* No complaint about a map of these data is known to us; we ask whether groups that are close in the data are close on the map.

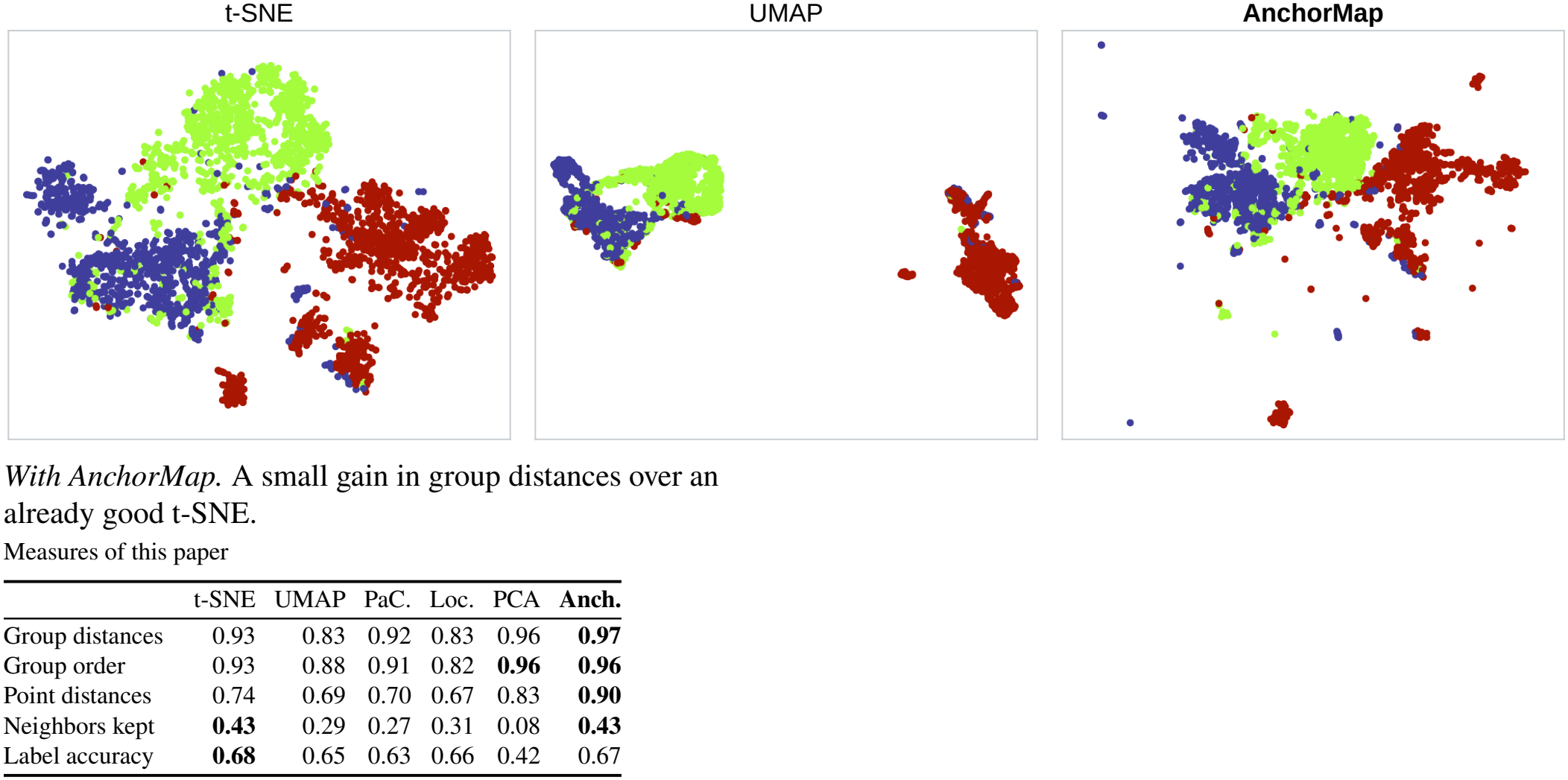

**Case 30. Embryoid bodies over time.** 16,821 points (*10*), colored by day of sampling, dark blue to dark red.

*The question.* No complaint about a map of these data is known to us; we ask whether groups that are close in the data are close on the map.

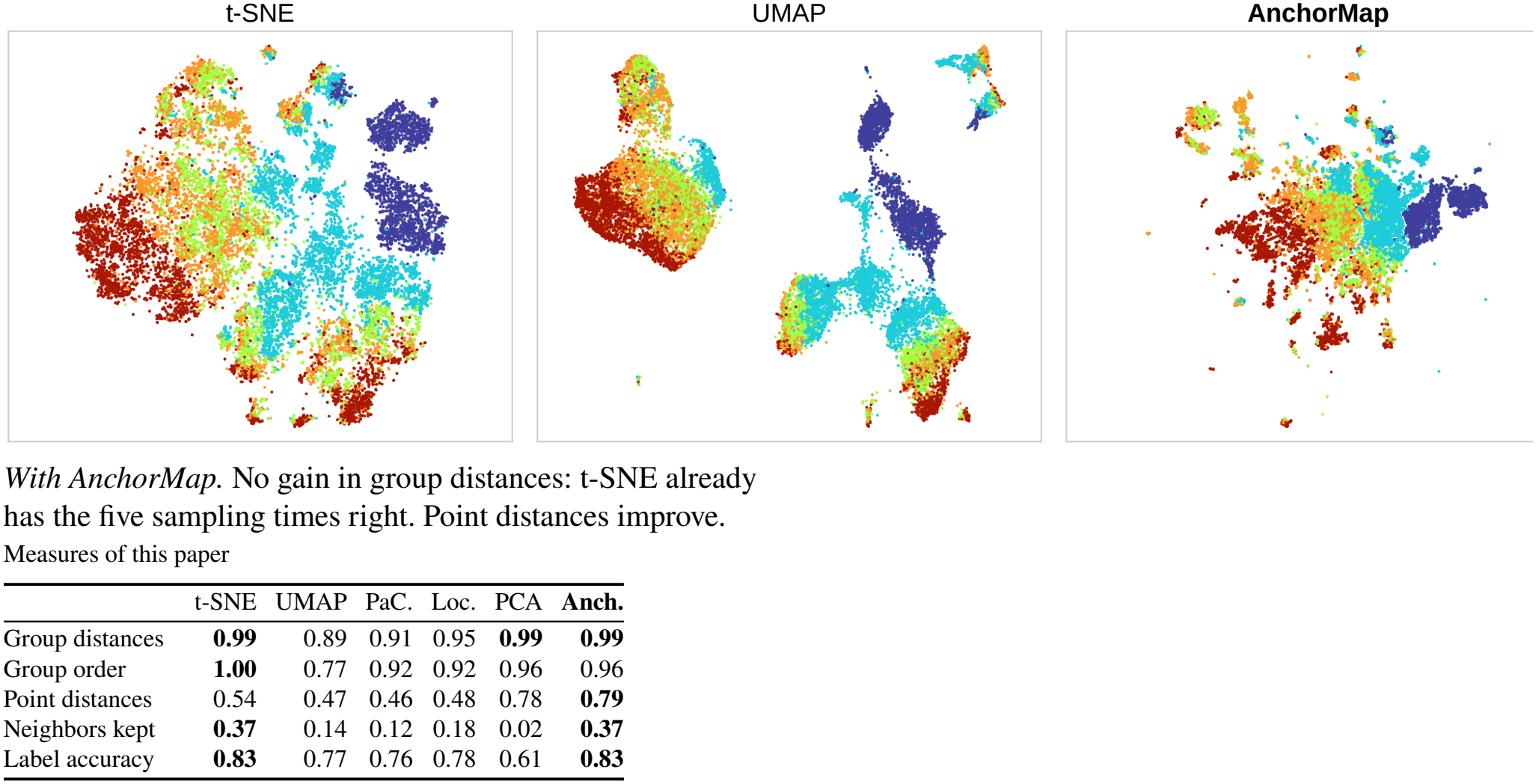

**Case 31. Human midbrain.** 33,794 points (*72*), colored by supercluster.

*The question.* No complaint about a map of these data is known to us; we ask whether groups that are close in the data are close on the map.

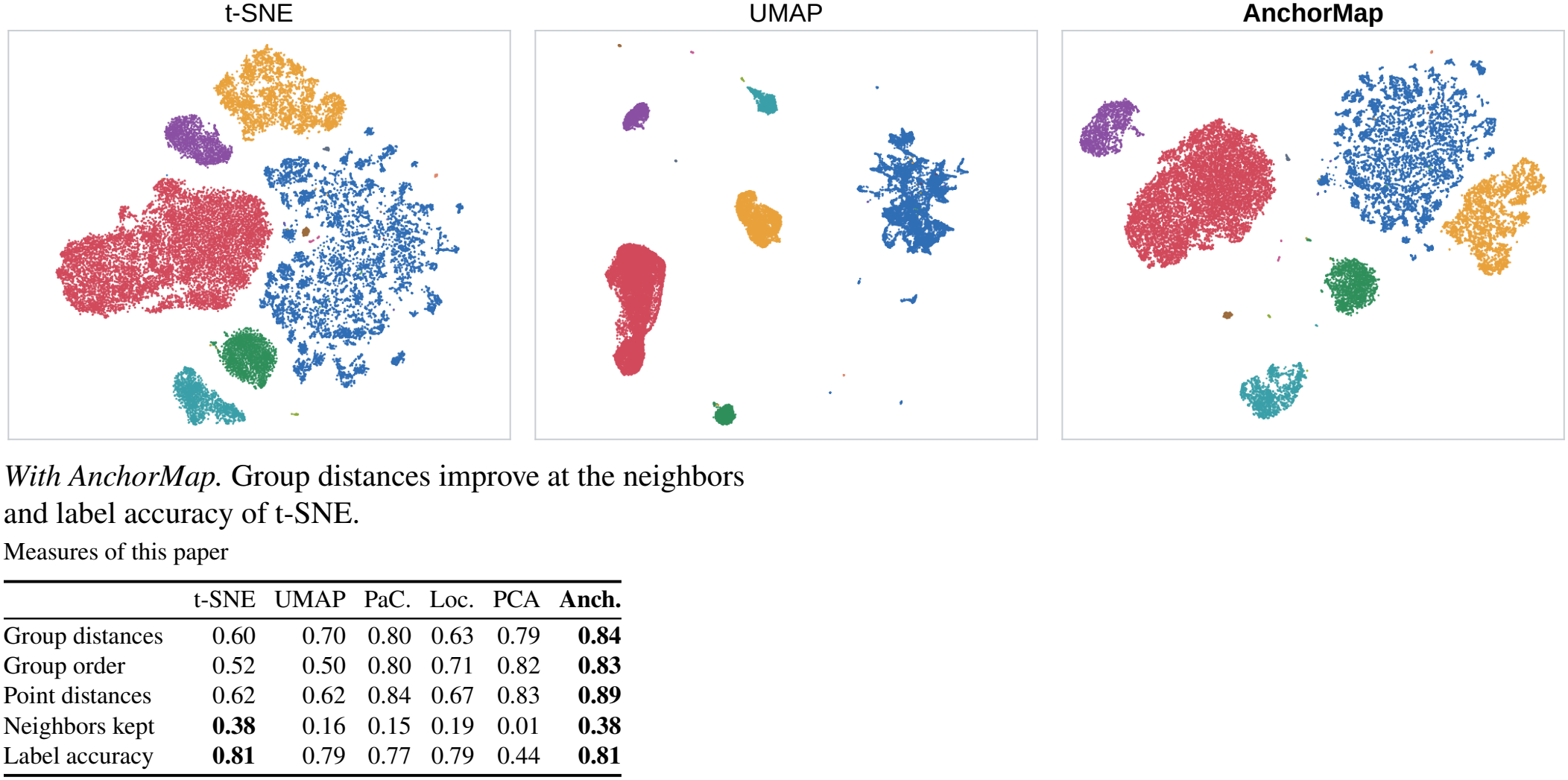

**Case 32. Human temporal cortex.** 15,603 points (*39*), colored by cell types.

*The question.* No complaint about a map of these data is known to us; we ask whether groups that are close in the data are close on the map.

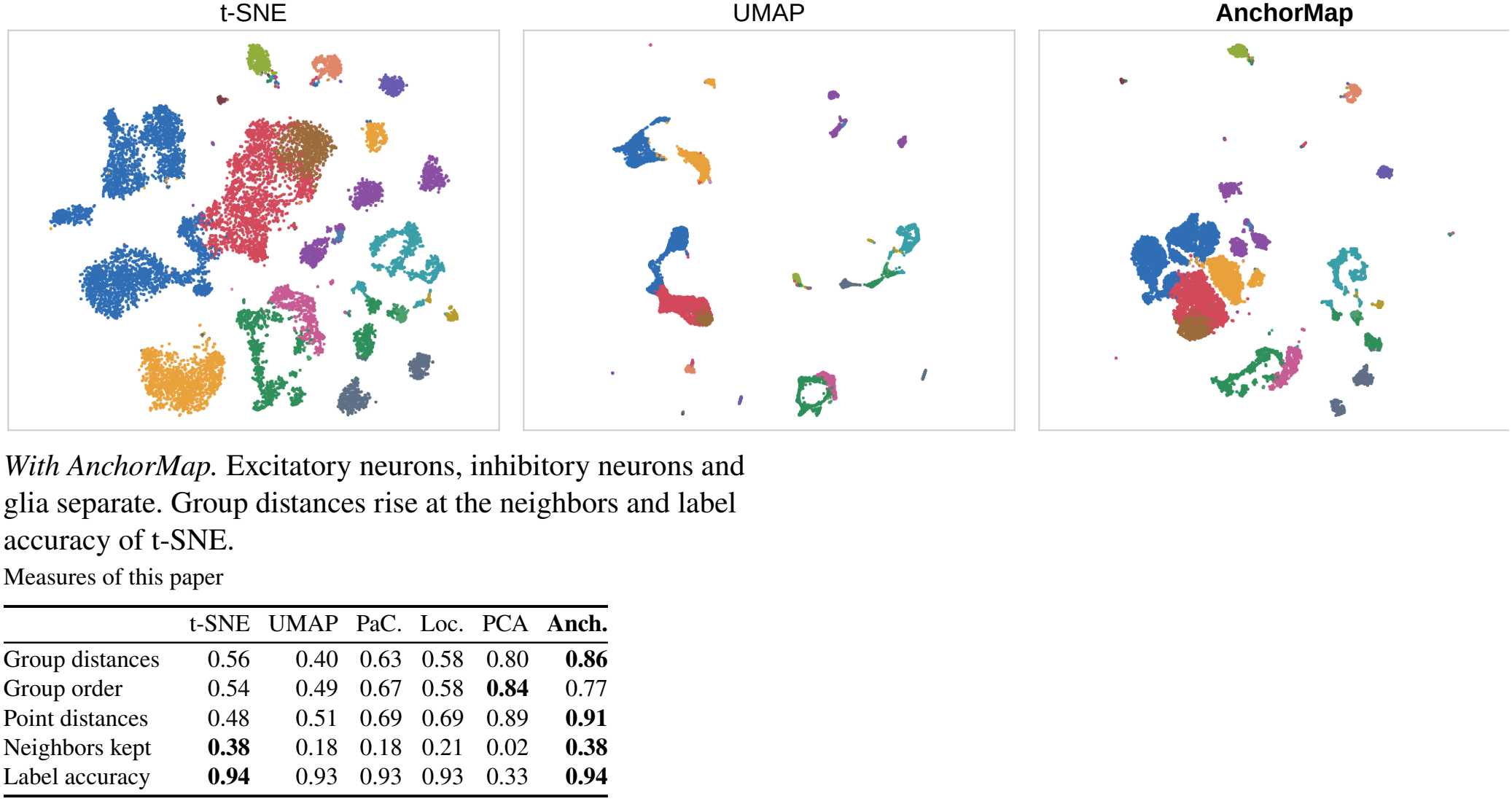

**Case 33. Motor cortex, Patch-seq.** 1,227 points (*73*), colored by cell types, in the colors of the study.

*The question.* No complaint about a map of these data is known to us; we ask whether groups that are close in the data are close on the map.

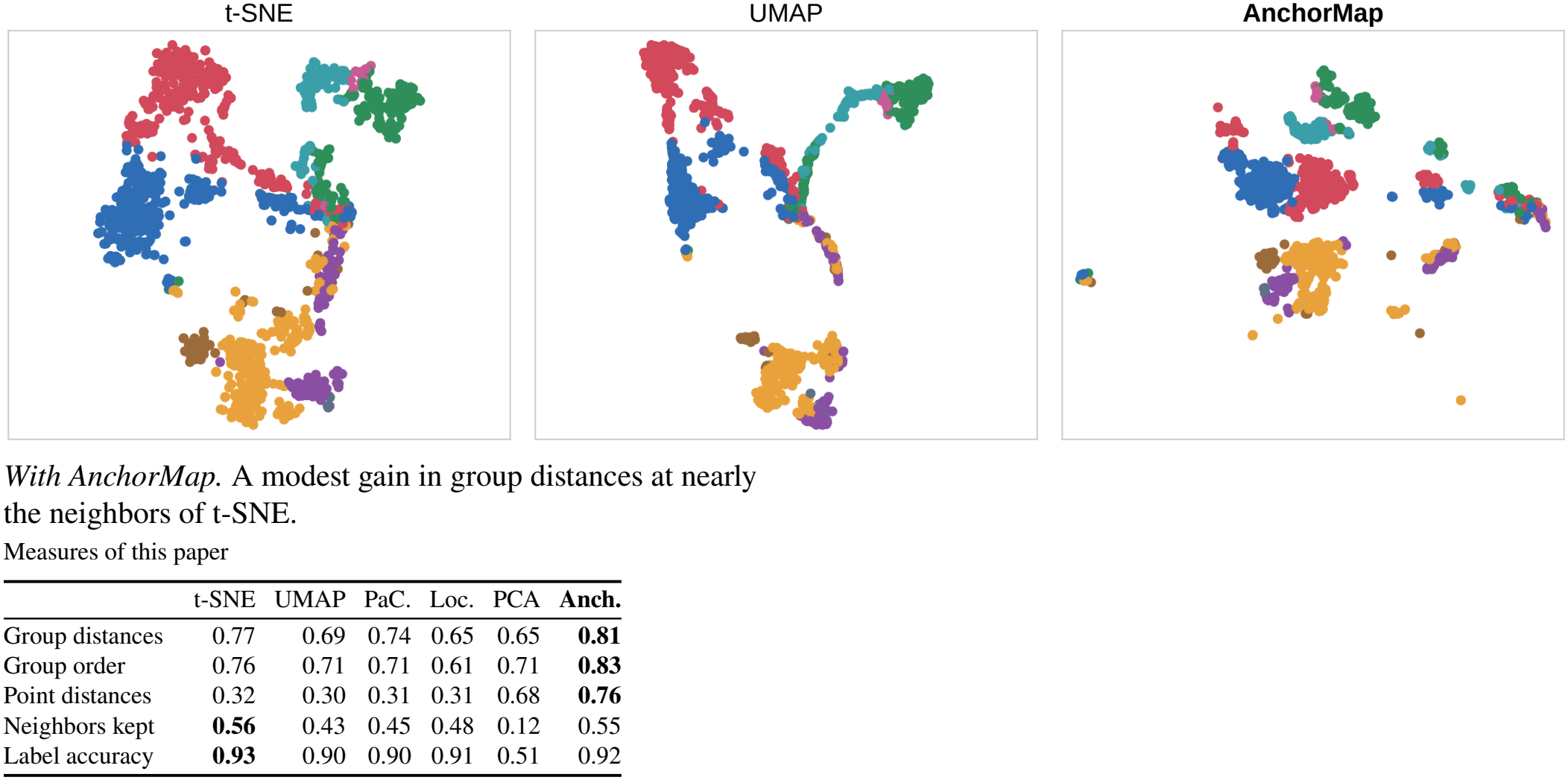

**Case 34. Mouse nervous system.** 159,976 points (*74*), colored by taxonomic group.

*The question.* No complaint about a map of these data is known to us; we ask whether groups that are close in the data are close on the map.

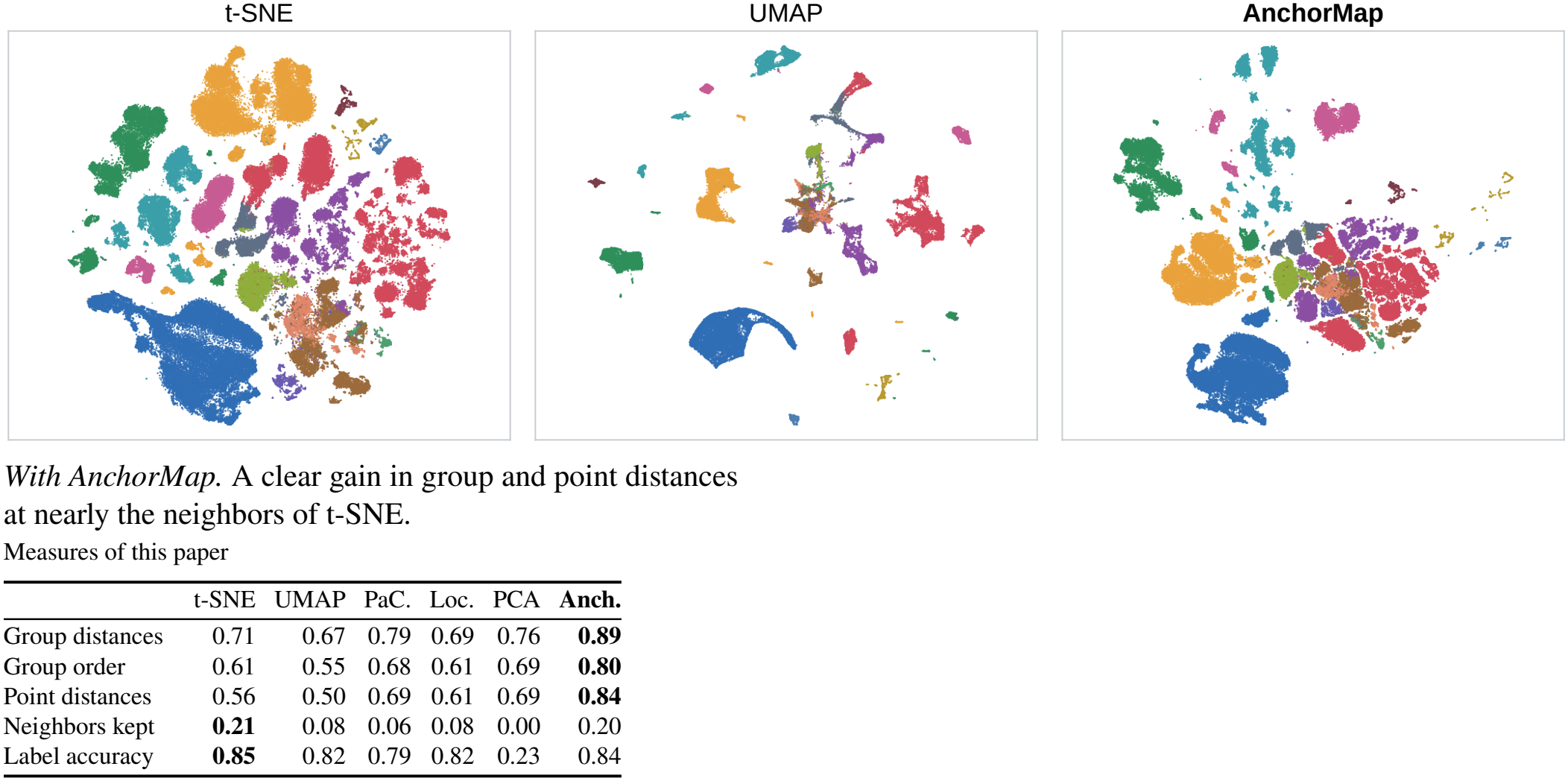

**Case 35. Mouse visual cortex.** 1,727 points (*75*), colored by cell types.

*The question.* No complaint about a map of these data is known to us; we ask whether groups that are close in the data are close on the map.

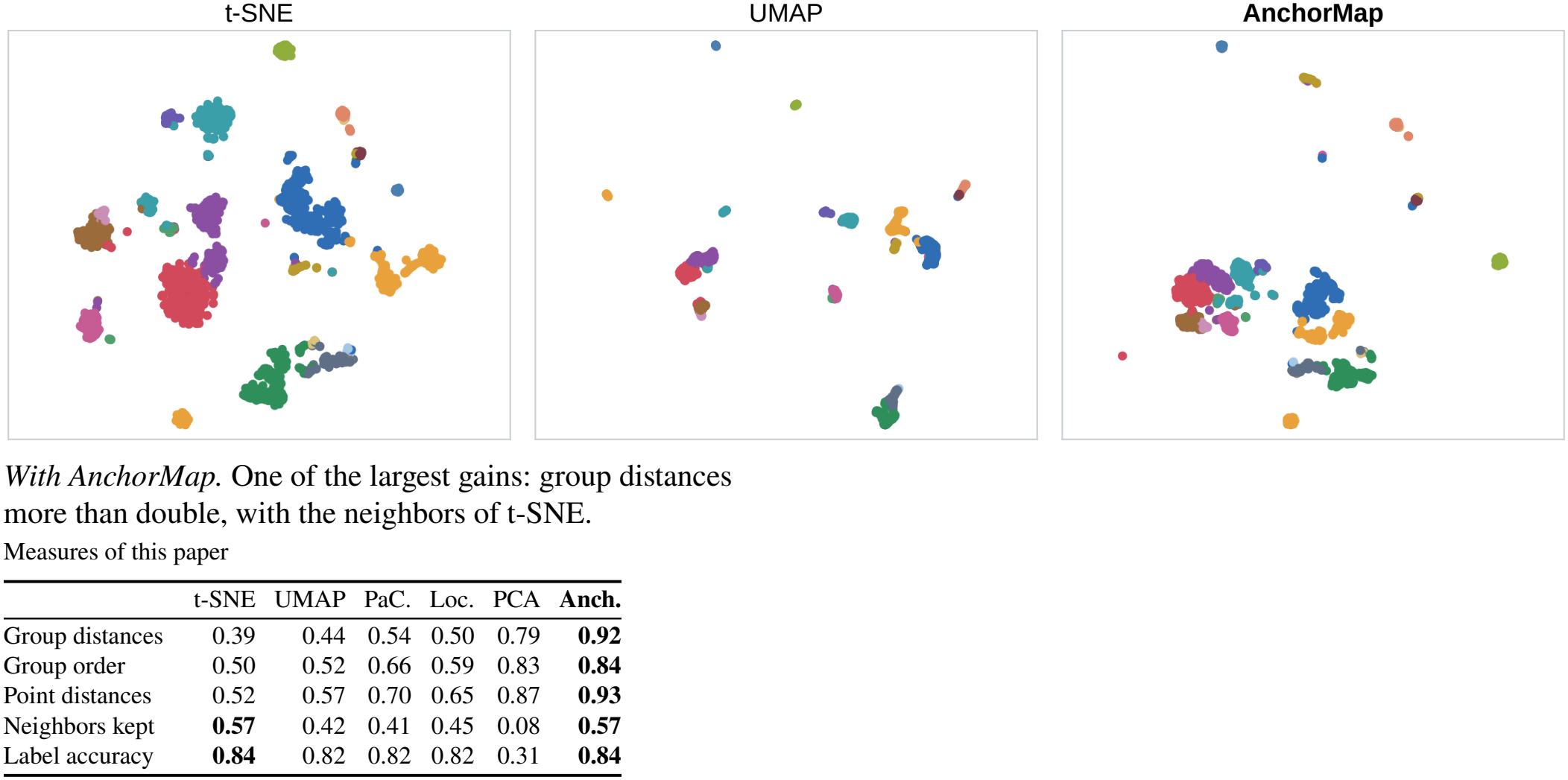

**Case 36. Prefrontal cortex, Visium.** 3,611 points (*76*), colored by cortical layer.

*The question.* No complaint about a map of these data is known to us; we ask whether groups that are close in the data are close on the map.

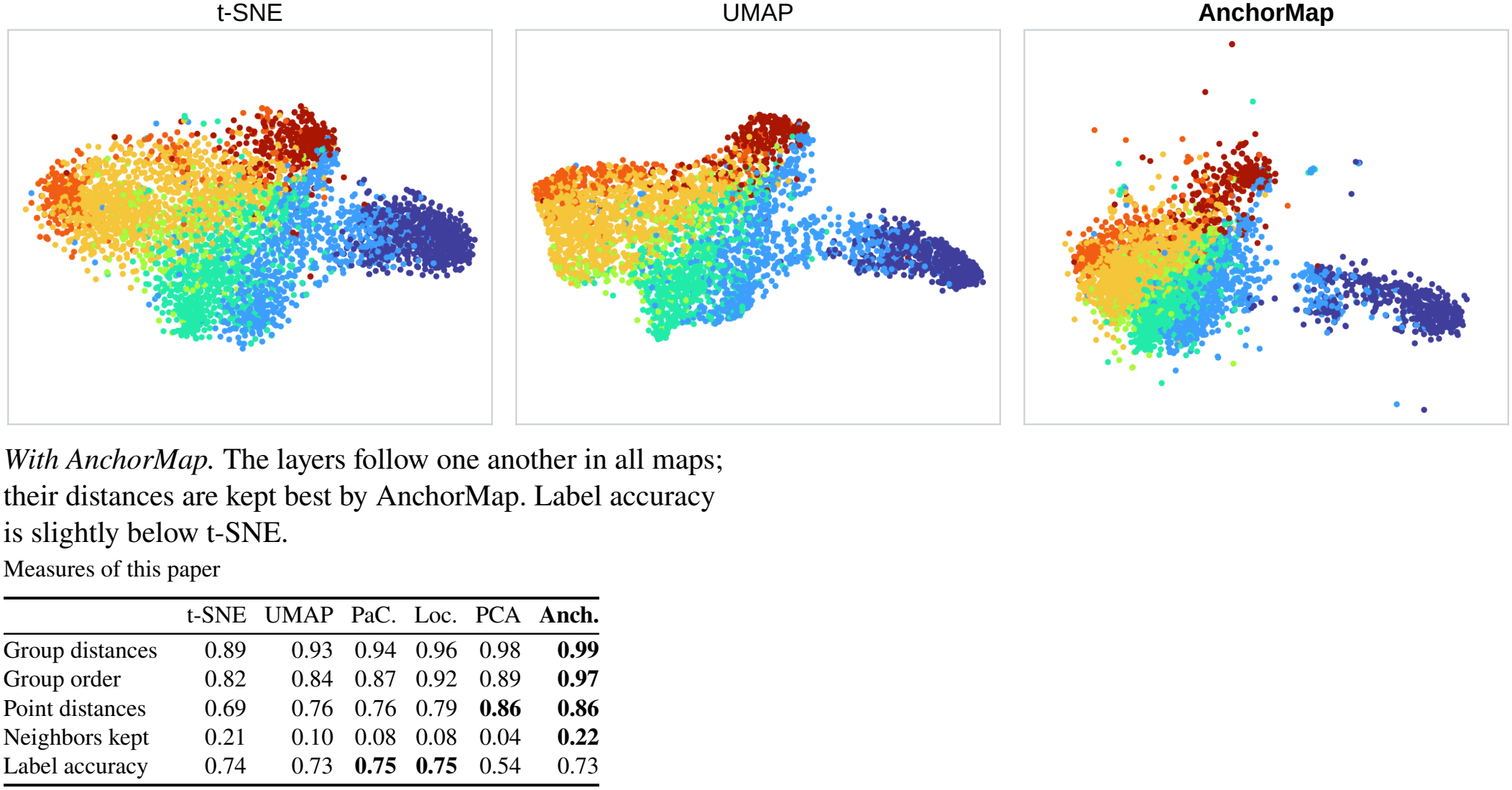

### Supplementary Tables

**Table S1:** Published concerns, representative tests and remaining limitations. Text in quotation marks is verbatim. The third column gives one measure for t-SNE, UMAP and AnchorMap on the data named; higher is better unless stated. All t-SNE maps start from principal components, following recommended practice and avoiding known artifacts of random initialization. A gain in the listed metric does not establish that the full concern is resolved. Some tests use related datasets (Methods). Case pages give the maps and additional measures.

| Published complaint | What it means for a reader | Test: t-SNE / UMAP / AnchorMap | With AnchorMap |
|---|---|---|---|
| **Distances between groups carry no meaning** |  |  |  |
| “The basic message is that distances between well-separated clusters in a t-SNE plot may mean nothing.” (*2*) | Two clusters side by side are taken for relatives | All 33 cases with groups, group distances: 0.62 / 0.57 / 0.87 | Metric improved |
| “Finally, as a general rule, the distances between the observed clusters are not as meaningful as the distances within the clusters.” (*46*) | A tumor between two known classes cannot be read as intermediate | Brain tumors, group distances: 0.57 / 0.44 / 0.82 | Metric improved |
| “. . . points that are distant in UMAP space are not necessarily very different in the original data.” (*28*) | Continuous ancestry looks like separate populations | 1000 Genomes, group distances: 0.61 / 0.24 / 0.94 | Metric improved |
| “However, global geometry appeared to be poorly preserved in t-SNE and UMAP latent spaces.” (*61*) | Geography is lost from maps of genomes | Human Genome Diversity Panel, group distances: 0.46 / 0.59 / 0.90 | Metric improved |
| Reported median correlation of population distances, t-SNE and data: 0.14 (*48*) | Relationships among blood-cell populations are obscured | Bone marrow, mass cytometry, group distances: 0.54 / 0.38 / 0.81 | Metric improved |
| “Thus, Picasso can quantitatively represent these visually inferred characteristics similarly to, or better than, the respective t-SNE/UMAP embeddings, while producing arbitrary shapes.” (*4*) | If an elephant scores as well, the layout is no evidence | Motor cortex, one slice, group distances: 0.52 / 0.51 / 0.77 | Metric improved |
| Distances on the maps “should not be blindly trusted” (*5*) | Even defenders of the maps advise against reading distances | Mouse embryo, group distances: 0.65 / 0.56 / 0.91 | Metric improved |
| **Positions are arbitrary** |  |  |  |
| “This means that the relative position of clusters on the t-SNE plot is almost arbitrary and depends on random initialisation more than on anything else.” (*3*) | Two runs tell two stories | Mouse cortex, group distances: 0.49 / 0.51 / 0.90 | Metric improved |
| “As a limitation, t-SNE often fails to preserve the global geometry of the data, meaning that the relative position of clusters on the t-SNE plot is arbitrary. . . ” (*55*) | Samples cannot be compared by their layout | Agreement of group distances between runs, mean: 0.96 / 0.78 / 0.97 | Stable for PCA-initialized t-SNE; improved over UMAP |
| “Such methods exhibit local optima, raising the possibility that apparent continuity only occurs for particular initialization conditions.” (*60*) | A bridge between two clusters may be an accident | Hippocampal interneurons, agreement between runs: 1.00 / 0.92 / 1.00 | Stable with PCA initialization in this test |
| **Continua become islands** |  |  |  |
| “Thus, these visualizations may exaggerate differences between cell populations and overlook potential connections between these populations.” (*56*) | Transitions are reported as separate cell types | Brain organoids, point distances: 0.66 / 0.64 / 0.90 | Distance gain; trajectory not established |
| “. . . stronger attraction (*ρ* = 30) better represented the developmental trajectory, whereas stronger repulsion (standard t-SNE) better represented the cluster structure. . . ” (*18*) | One has to choose between the trajectory and the clusters | Brain organoids, order of stages: 0.76 / 0.64 / 0.80 | Partly: early stages remain out of order |
| **Hierarchies are scattered** |  |  |  |
| “t-SNE, UMAP and TriMap do not perform well, since micro clusters from the same meso clusters are not placed together. . . ” (*9*) | Subtypes of one family are taken for unrelated | Simulated hierarchy, nearest groups from the same family: 18% / 8% / 38% | Partly: the larger clans are kept, families less so |
| Cell groups “were more spread in different parts of the t-SNE and UMAP representations” (*54*) | Classes of cells fall apart | Cortex and hippocampus, nearest types from the same class: 66% / 69% / 86% | Metric improved |
| “. . . they [trees] highlight the dominant hierarchical relationships which are less clear in UMAP representations.” (*32*) | A tree has to be drawn beside the map | Cortex and hippocampus, group distances: 0.22 / 0.36 / 0.85 | Metric improved |
| **A particular neighbor is misplaced** |  |  |  |
| “. . . cell types Prog_RBC and Prog_MK should be close to each other, but UMAP with 50 PCs places points belonging to these two cell types far away from each other.” (*9*) | A known lineage is contradicted | Human bone marrow, place of Prog_MK among the neighbors of Prog_RBC (1 is right): 1 / 1 / 5, 4, 4 | Worse: not reproduced with UMAP, but AnchorMap misplaces it |
| “. . . Macrophages lay between pDCs and ncm with approximately equal distances and were far away from mDCs. . . ” (*52*) | A specific cell-type relationship is misread | Bone marrow, place of mDCs among the neighbors of macrophages (2 in the data), three runs: 1 / 1 / 1, 1, 21 | Not reproduced; one AnchorMap seed fails |
| **Large distances all look alike** |  |  |  |
| “The low correlations in the t-SNE and UMAP embeddings result from the plateaus in large distances, which indicates that the global structures of data are not well preserved.” (*37*) | Far and very far cannot be told apart | Human brain regions, the authors’ distance correlation: 0.56 / 0.53 / 0.84 | Metric improved |
| “Neither t-SNE nor UMAP maintain a linear relationship between pairwise Euclidean and genetic distances across the observed range of genetic distances.” (*40*) | Genetic separation between viruses cannot be read reliably | Influenza 2016–2018, the authors’ *R*<sup>2</sup>: 0.33 / 0.13 / 0.86 | Metric improved |
| **Size and density mislead** |  |  |  |
| “. . . visual size of a cluster in t-SNE corresponds more closely to the number of cells in the cluster than to underlying variability.” (*24*) | A frequent cell type looks like a variable one | Order of group spreads, data and map, mean: 0.28 / 0.31 / 0.53 | Partly |
| “. . . t-SNE, should not be used for clustering, as [such methods] preserve neither distances nor densities. . . ” (*36*) | Clusters are artefacts of the map | Motor cortex, one slice, agreement of map clusters with cell types: 0.83 / 0.81 / 0.79 | Not solved: cluster the data, not the map |
| **Two dimensions are too few** |  |  |  |
| “Both linear (PCA) and nonlinear (t-SNE/UMAP) methods exhibit these distortions, and warp existing cell-cell relationships or suggest new ones not present in the underlying data. . . ” (*34*) | Patterns are found that the data do not hold | Embryonic forebrain, neighbors kept: 0.42 / 0.31 / 0.43 | Not solved |
| “. . . the prediction of a cell’s label (cell type or condition) based on its neighbors is consistently worse in the 2D embedding space than in higher dimensional representations. . . ” (*4*) | Labels should not be transferred on a map | Developing mouse brain, label accuracy: 0.42 / 0.29 / 0.41 | Not solved |
| Velocity arrows appear “longer than their true length in gene space” (*35*) | Speed of development is misjudged | Not tested | Open |
| “. . . results should not be formulated only on the basis of visual inspection of these representations, but should be combined with quantitative assessments.” (*33*) | A map is a starting point, not a result | General advice | Remains true |

**Table S2:**
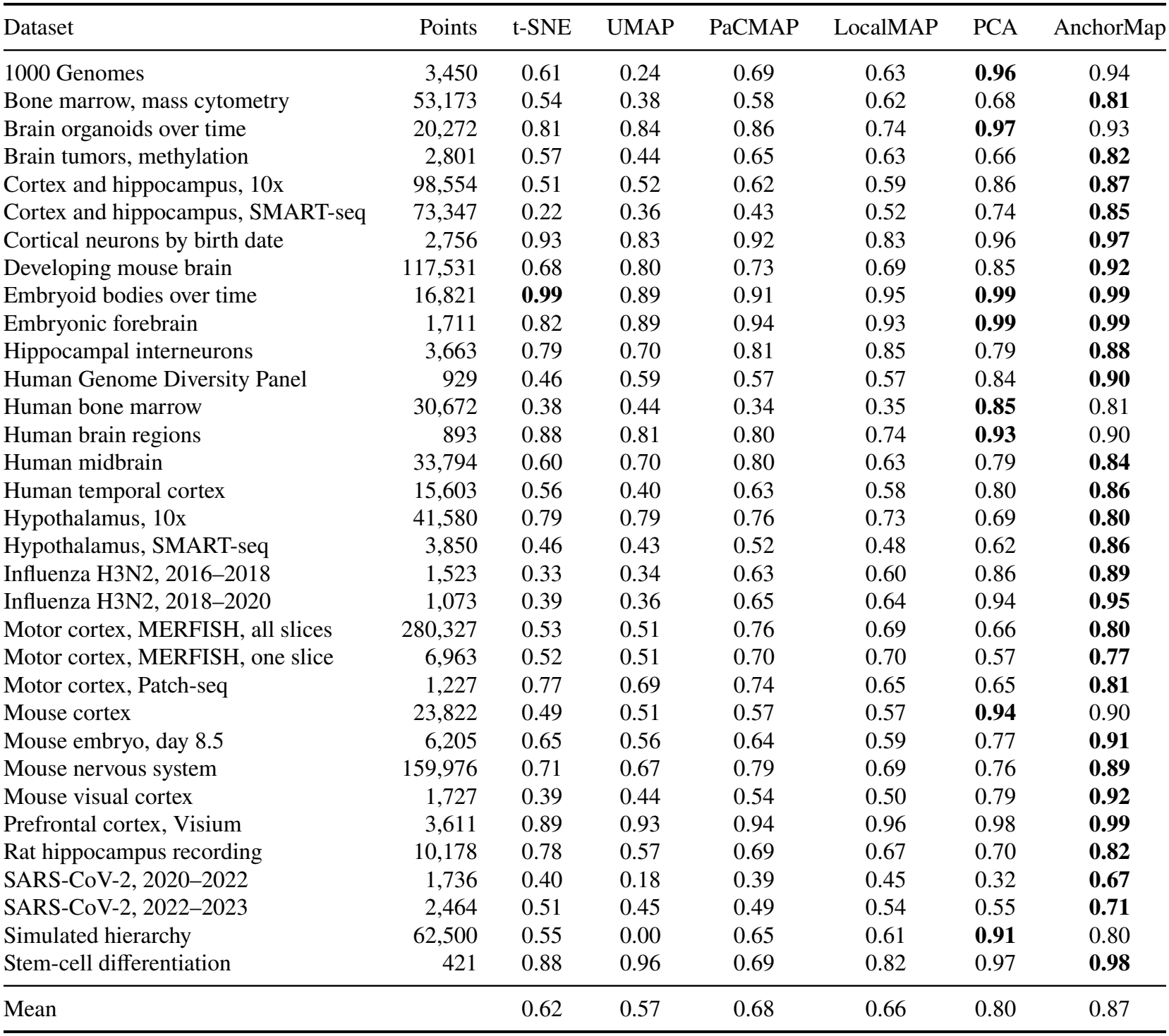
Group distances, all cases. Pearson correlation between the distances of group means in the data and on the map, mean of three runs. Best value in bold.

| Dataset | Points | t-SNE | UMAP | PaCMAP | LocalMAP | PCA | AnchorMap |
|---|---|---|---|---|---|---|---|
| 1000 Genomes | 3,450 | 0.61 | 0.24 | 0.69 | 0.63 | **0.96** | 0.94 |
| Bone marrow, mass cytometry | 53,173 | 0.54 | 0.38 | 0.58 | 0.62 | 0.68 | **0.81** |
| Brain organoids over time | 20,272 | 0.81 | 0.84 | 0.86 | 0.74 | **0.97** | 0.93 |
| Brain tumors, methylation | 2,801 | 0.57 | 0.44 | 0.65 | 0.63 | 0.66 | **0.82** |
| Cortex and hippocampus, 10x | 98,554 | 0.51 | 0.52 | 0.62 | 0.59 | 0.86 | **0.87** |
| Cortex and hippocampus, SMART-seq | 73,347 | 0.22 | 0.36 | 0.43 | 0.52 | 0.74 | **0.85** |
| Cortical neurons by birth date | 2,756 | 0.93 | 0.83 | 0.92 | 0.83 | 0.96 | **0.97** |
| Developing mouse brain | 117,531 | 0.68 | 0.80 | 0.73 | 0.69 | 0.85 | **0.92** |
| Embryoid bodies over time | 16,821 | **0.99** | 0.89 | 0.91 | 0.95 | **0.99** | **0.99** |
| Embryonic forebrain | 1,711 | 0.82 | 0.89 | 0.94 | 0.93 | **0.99** | **0.99** |
| Hippocampal interneurons | 3,663 | 0.79 | 0.70 | 0.81 | 0.85 | 0.79 | **0.88** |
| Human Genome Diversity Panel | 929 | 0.46 | 0.59 | 0.57 | 0.57 | 0.84 | **0.90** |
| Human bone marrow | 30,672 | 0.38 | 0.44 | 0.34 | 0.35 | **0.85** | 0.81 |
| Human brain regions | 893 | 0.88 | 0.81 | 0.80 | 0.74 | **0.93** | 0.90 |
| Human midbrain | 33,794 | 0.60 | 0.70 | 0.80 | 0.63 | 0.79 | **0.84** |
| Human temporal cortex | 15,603 | 0.56 | 0.40 | 0.63 | 0.58 | 0.80 | **0.86** |
| Hypothalamus, 10x | 41,580 | 0.79 | 0.79 | 0.76 | 0.73 | 0.69 | **0.80** |
| Hypothalamus, SMART-seq | 3,850 | 0.46 | 0.43 | 0.52 | 0.48 | 0.62 | **0.86** |
| Influenza H3N2, 2016–2018 | 1,523 | 0.33 | 0.34 | 0.63 | 0.60 | 0.86 | **0.89** |
| Influenza H3N2, 2018–2020 | 1,073 | 0.39 | 0.36 | 0.65 | 0.64 | 0.94 | **0.95** |
| Motor cortex, MERFISH, all slices | 280,327 | 0.53 | 0.51 | 0.76 | 0.69 | 0.66 | **0.80** |
| Motor cortex, MERFISH, one slice | 6,963 | 0.52 | 0.51 | 0.70 | 0.70 | 0.57 | **0.77** |
| Motor cortex, Patch-seq | 1,227 | 0.77 | 0.69 | 0.74 | 0.65 | 0.65 | **0.81** |
| Mouse cortex | 23,822 | 0.49 | 0.51 | 0.57 | 0.57 | **0.94** | 0.90 |
| Mouse embryo, day 8.5 | 6,205 | 0.65 | 0.56 | 0.64 | 0.59 | 0.77 | **0.91** |
| Mouse nervous system | 159,976 | 0.71 | 0.67 | 0.79 | 0.69 | 0.76 | **0.89** |
| Mouse visual cortex | 1,727 | 0.39 | 0.44 | 0.54 | 0.50 | 0.79 | **0.92** |
| Prefrontal cortex, Visium | 3,611 | 0.89 | 0.93 | 0.94 | 0.96 | 0.98 | **0.99** |
| Rat hippocampus recording | 10,178 | 0.78 | 0.57 | 0.69 | 0.67 | 0.70 | **0.82** |
| SARS-CoV-2, 2020–2022 | 1,736 | 0.40 | 0.18 | 0.39 | 0.45 | 0.32 | **0.67** |
| SARS-CoV-2, 2022–2023 | 2,464 | 0.51 | 0.45 | 0.49 | 0.54 | 0.55 | **0.71** |
| Simulated hierarchy | 62,500 | 0.55 | 0.00 | 0.65 | 0.61 | **0.91** | 0.80 |
| Stem-cell differentiation | 421 | 0.88 | 0.96 | 0.69 | 0.82 | 0.97 | **0.98** |
| Mean |  | 0.62 | 0.57 | 0.68 | 0.66 | 0.80 | 0.87 |

**Table S3:** Group order, all cases. For each group, the Spearman correlation between its distances to all others in the data and on the map; mean over groups and three runs.

| Dataset | Points | t-SNE | UMAP | PaCMAP | LocalMAP | PCA | AnchorMap |
|---|---|---|---|---|---|---|---|
| 1000 Genomes | 3,450 | 0.60 | 0.19 | 0.70 | 0.65 | **0.95** | 0.93 |
| Bone marrow, mass cytometry | 53,173 | 0.59 | 0.43 | 0.63 | 0.63 | 0.69 | **0.78** |
| Brain organoids over time | 20,272 | 0.75 | 0.77 | 0.83 | 0.66 | **0.95** | 0.84 |
| Brain tumors, methylation | 2,801 | 0.53 | 0.38 | 0.59 | 0.59 | 0.58 | **0.77** |
| Cortex and hippocampus, 10x | 98,554 | 0.54 | 0.52 | 0.64 | 0.61 | **0.82** | **0.82** |
| Cortex and hippocampus, SMART-seq | 73,347 | 0.32 | 0.32 | 0.51 | 0.55 | **0.68** | 0.67 |
| Cortical neurons by birth date | 2,756 | 0.93 | 0.88 | 0.91 | 0.82 | **0.96** | **0.96** |
| Developing mouse brain | 117,531 | 0.70 | 0.75 | 0.70 | 0.64 | 0.87 | **0.89** |
| Embryoid bodies over time | 16,821 | **1.00** | 0.77 | 0.92 | 0.92 | 0.96 | 0.96 |
| Embryonic forebrain | 1,711 | 0.92 | 0.96 | 0.98 | 0.95 | **0.99** | 0.96 |
| Hippocampal interneurons | 3,663 | 0.67 | 0.59 | 0.64 | 0.70 | 0.82 | **0.83** |
| Human Genome Diversity Panel | 929 | 0.68 | 0.63 | 0.76 | 0.74 | 0.72 | **0.89** |
| Human bone marrow | 30,672 | 0.45 | 0.52 | 0.42 | 0.47 | 0.63 | **0.71** |
| Human brain regions | 893 | 0.83 | 0.78 | 0.75 | 0.67 | **0.90** | 0.82 |
| Human midbrain | 33,794 | 0.52 | 0.50 | 0.80 | 0.71 | 0.82 | **0.83** |
| Human temporal cortex | 15,603 | 0.54 | 0.49 | 0.67 | 0.58 | **0.84** | 0.77 |
| Hypothalamus, 10x | 41,580 | 0.77 | **0.79** | 0.77 | 0.72 | 0.69 | **0.79** |
| Hypothalamus, SMART-seq | 3,850 | 0.65 | 0.61 | 0.63 | 0.60 | 0.71 | **0.81** |
| Influenza H3N2, 2016–2018 | 1,523 | 0.50 | 0.36 | 0.65 | 0.62 | 0.79 | **0.81** |
| Influenza H3N2, 2018–2020 | 1,073 | 0.47 | 0.26 | 0.62 | 0.61 | **0.80** | **0.80** |
| Motor cortex, MERFISH, all slices | 280,327 | 0.56 | 0.49 | 0.73 | 0.67 | 0.67 | **0.80** |
| Motor cortex, MERFISH, one slice | 6,963 | 0.53 | 0.48 | 0.69 | 0.69 | 0.58 | **0.77** |
| Motor cortex, Patch-seq | 1,227 | 0.76 | 0.71 | 0.71 | 0.61 | 0.71 | **0.83** |
| Mouse cortex | 23,822 | 0.59 | 0.51 | 0.69 | 0.66 | **0.94** | 0.85 |
| Mouse embryo, day 8.5 | 6,205 | 0.65 | 0.62 | 0.63 | 0.58 | 0.77 | **0.84** |
| Mouse nervous system | 159,976 | 0.61 | 0.55 | 0.68 | 0.61 | 0.69 | **0.80** |
| Mouse visual cortex | 1,727 | 0.50 | 0.52 | 0.66 | 0.59 | 0.83 | **0.84** |
| Prefrontal cortex, Visium | 3,611 | 0.82 | 0.84 | 0.87 | 0.92 | 0.89 | **0.97** |
| Rat hippocampus recording | 10,178 | 0.69 | 0.47 | 0.60 | 0.56 | 0.72 | **0.73** |
| SARS-CoV-2, 2020–2022 | 1,736 | 0.33 | 0.17 | 0.35 | 0.40 | 0.21 | **0.58** |
| SARS-CoV-2, 2022–2023 | 2,464 | 0.46 | 0.33 | 0.42 | 0.45 | **0.51** | **0.51** |
| Simulated hierarchy | 62,500 | 0.58 | −0.01 | 0.80 | 0.78 | **0.88** | 0.87 |
| Stem-cell differentiation | 421 | 0.88 | 0.92 | 0.80 | 0.89 | **0.96** | 0.95 |
| Mean |  | 0.63 | 0.55 | 0.69 | 0.66 | 0.77 | 0.82 |

**Table S4:** Neighbors kept, all cases. Share of the 10 nearest neighbors in the data that are among the 10 nearest on the map, mean of three runs.

| Dataset | Points | t-SNE | UMAP | PaCMAP | LocalMAP | PCA | AnchorMap |
|---|---|---|---|---|---|---|---|
| 1000 Genomes | 3,450 | 0.54 | 0.38 | 0.36 | 0.42 | 0.12 | **0.55** |
| Bone marrow, mass cytometry | 53,173 | **0.24** | 0.05 | 0.04 | 0.06 | 0.01 | 0.22 |
| Brain organoids over time | 20,272 | **0.38** | 0.20 | 0.18 | 0.21 | 0.02 | **0.38** |
| Brain tumors, methylation | 2,801 | 0.68 | 0.51 | 0.54 | 0.57 | 0.12 | **0.70** |
| Cell cycle | 288 | **0.06** | 0.04 | 0.05 | 0.05 | 0.04 | 0.05 |
| Cortex and hippocampus, 10x | 98,554 | **0.36** | 0.15 | 0.13 | 0.16 | 0.01 | 0.35 |
| Cortex and hippocampus, SMART-seq | 73,347 | **0.32** | 0.12 | 0.11 | 0.14 | 0.01 | 0.30 |
| Cortical neurons by birth date | 2,756 | **0.43** | 0.29 | 0.27 | 0.31 | 0.08 | **0.43** |
| Developing mouse brain | 117,531 | **0.25** | 0.06 | 0.05 | 0.08 | 0.00 | 0.24 |
| Embryoid bodies over time | 16,821 | **0.37** | 0.14 | 0.12 | 0.18 | 0.02 | **0.37** |
| Embryonic forebrain | 1,711 | 0.42 | 0.31 | 0.27 | 0.30 | 0.10 | **0.43** |
| Hippocampal interneurons | 3,663 | 0.35 | 0.27 | 0.23 | 0.26 | 0.07 | **0.38** |
| Human Genome Diversity Panel | 929 | **0.66** | 0.55 | 0.56 | 0.57 | 0.41 | **0.66** |
| Human bone marrow | 30,672 | 0.14 | 0.06 | 0.06 | 0.07 | 0.01 | **0.18** |
| Human brain regions | 893 | **0.63** | 0.48 | 0.52 | 0.56 | 0.20 | 0.62 |
| Human midbrain | 33,794 | **0.38** | 0.16 | 0.15 | 0.19 | 0.01 | **0.38** |
| Human temporal cortex | 15,603 | **0.38** | 0.18 | 0.18 | 0.21 | 0.02 | **0.38** |
| Hypothalamus, 10x | 41,580 | **0.27** | 0.07 | 0.06 | 0.09 | 0.01 | **0.27** |
| Hypothalamus, SMART-seq | 3,850 | **0.34** | 0.24 | 0.24 | 0.27 | 0.04 | **0.34** |
| Influenza H3N2, 2016–2018 | 1,523 | 0.51 | 0.41 | 0.45 | 0.45 | 0.37 | **0.57** |
| Influenza H3N2, 2018–2020 | 1,073 | 0.49 | 0.38 | 0.42 | 0.44 | 0.34 | **0.53** |
| Keyboard microbiome | 99 | **0.71** | 0.61 | 0.66 | 0.64 | 0.52 | 0.67 |
| Motor cortex, MERFISH, all slices | 280,327 | **0.15** | 0.04 | 0.03 | 0.04 | 0.00 | 0.13 |
| Motor cortex, MERFISH, one slice | 6,963 | 0.30 | 0.22 | 0.19 | 0.21 | 0.04 | **0.31** |
| Motor cortex, Patch-seq | 1,227 | **0.56** | 0.43 | 0.45 | 0.48 | 0.12 | 0.55 |
| Mouse cortex | 23,822 | **0.46** | 0.22 | 0.21 | 0.25 | 0.02 | 0.45 |
| Mouse embryo, day 8.5 | 6,205 | **0.22** | 0.16 | 0.15 | 0.16 | 0.03 | **0.22** |
| Mouse nervous system | 159,976 | **0.21** | 0.08 | 0.06 | 0.08 | 0.00 | 0.20 |
| Mouse visual cortex | 1,727 | **0.57** | 0.42 | 0.41 | 0.45 | 0.08 | **0.57** |
| Prefrontal cortex, Visium | 3,611 | 0.21 | 0.10 | 0.08 | 0.08 | 0.04 | **0.22** |
| Rat hippocampus recording | 10,178 | 0.29 | 0.19 | 0.14 | 0.18 | 0.14 | **0.32** |
| SARS-CoV-2, 2020–2022 | 1,736 | 0.15 | 0.13 | 0.14 | 0.14 | **0.16** | **0.16** |
| SARS-CoV-2, 2022–2023 | 2,464 | **0.15** | 0.13 | 0.14 | **0.15** | 0.13 | **0.15** |
| Simulated hierarchy | 62,500 | 0.11 | 0.03 | 0.03 | 0.02 | 0.02 | **0.12** |
| Soil microbiome | 88 | **0.67** | 0.59 | 0.61 | 0.60 | 0.50 | 0.63 |
| Stem-cell differentiation | 421 | **0.25** | 0.20 | 0.19 | 0.19 | 0.16 | 0.23 |
| Mean |  | 0.37 | 0.24 | 0.24 | 0.26 | 0.11 | 0.37 |

**Table S5:** Point distances, all cases. Spearman correlation of two million random point-to-point distances, data and map, mean of three runs.

| Dataset | Points | t-SNE | UMAP | PaCMAP | LocalMAP | PCA | AnchorMap |
|---|---|---|---|---|---|---|---|
| 1000 Genomes | 3,450 | 0.62 | 0.22 | 0.71 | 0.65 | **0.97** | 0.96 |
| Bone marrow, mass cytometry | 53,173 | 0.63 | 0.63 | 0.76 | 0.79 | **0.91** | **0.91** |
| Brain organoids over time | 20,272 | 0.66 | 0.64 | 0.72 | 0.66 | **0.90** | **0.90** |
| Brain tumors, methylation | 2,801 | 0.52 | 0.45 | 0.61 | 0.57 | 0.74 | **0.83** |
| Cell cycle | 288 | 0.30 | 0.26 | 0.13 | 0.15 | 0.35 | **0.77** |
| Cortex and hippocampus, 10x | 98,554 | 0.51 | 0.52 | 0.64 | 0.59 | 0.85 | **0.86** |
| Cortex and hippocampus, SMART-seq | 73,347 | 0.50 | 0.64 | 0.67 | 0.63 | 0.85 | **0.88** |
| Cortical neurons by birth date | 2,756 | 0.74 | 0.69 | 0.70 | 0.67 | 0.83 | **0.90** |
| Developing mouse brain | 117,531 | 0.59 | 0.74 | 0.66 | 0.59 | 0.85 | **0.88** |
| Embryoid bodies over time | 16,821 | 0.54 | 0.47 | 0.46 | 0.48 | 0.78 | **0.79** |
| Embryonic forebrain | 1,711 | 0.83 | 0.87 | 0.92 | 0.89 | **0.95** | **0.95** |
| Hippocampal interneurons | 3,663 | 0.65 | 0.54 | 0.64 | 0.63 | 0.76 | **0.81** |
| Human Genome Diversity Panel | 929 | 0.69 | 0.78 | 0.77 | 0.71 | 0.87 | **0.96** |
| Human bone marrow | 30,672 | 0.52 | 0.69 | 0.66 | 0.76 | 0.70 | **0.88** |
| Human brain regions | 893 | 0.59 | 0.56 | 0.61 | 0.53 | 0.78 | **0.88** |
| Human midbrain | 33,794 | 0.62 | 0.62 | 0.84 | 0.67 | 0.83 | **0.89** |
| Human temporal cortex | 15,603 | 0.48 | 0.51 | 0.69 | 0.69 | 0.89 | **0.91** |
| Hypothalamus, 10x | 41,580 | 0.39 | 0.42 | 0.38 | 0.31 | **0.68** | 0.64 |
| Hypothalamus, SMART-seq | 3,850 | 0.53 | 0.52 | 0.53 | 0.49 | 0.55 | **0.64** |
| Influenza H3N2, 2016–2018 | 1,523 | 0.61 | 0.41 | 0.69 | 0.61 | 0.85 | **0.93** |
| Influenza H3N2, 2018–2020 | 1,073 | 0.62 | 0.45 | 0.66 | 0.60 | 0.94 | **0.96** |
| Keyboard microbiome | 99 | 0.80 | 0.64 | 0.74 | 0.55 | 0.89 | **0.90** |
| Motor cortex, MERFISH, all slices | 280,327 | 0.52 | 0.52 | 0.68 | 0.65 | 0.73 | **0.80** |
| Motor cortex, MERFISH, one slice | 6,963 | 0.52 | 0.52 | 0.62 | 0.61 | 0.65 | **0.77** |
| Motor cortex, Patch-seq | 1,227 | 0.32 | 0.30 | 0.31 | 0.31 | 0.68 | **0.76** |
| Mouse cortex | 23,822 | 0.55 | 0.63 | 0.68 | 0.64 | **0.91** | **0.91** |
| Mouse embryo, day 8.5 | 6,205 | 0.46 | 0.41 | 0.55 | 0.47 | 0.66 | **0.76** |
| Mouse nervous system | 159,976 | 0.56 | 0.50 | 0.69 | 0.61 | 0.69 | **0.84** |
| Mouse visual cortex | 1,727 | 0.52 | 0.57 | 0.70 | 0.65 | 0.87 | **0.93** |
| Prefrontal cortex, Visium | 3,611 | 0.69 | 0.76 | 0.76 | 0.79 | **0.86** | **0.86** |
| Rat hippocampus recording | 10,178 | 0.25 | 0.01 | 0.02 | 0.04 | 0.57 | **0.63** |
| SARS-CoV-2, 2020–2022 | 1,736 | 0.55 | 0.43 | 0.62 | 0.55 | 0.62 | **0.72** |
| SARS-CoV-2, 2022–2023 | 2,464 | 0.40 | 0.38 | 0.42 | 0.36 | **0.45** | 0.40 |
| Simulated hierarchy | 62,500 | 0.55 | 0.00 | 0.80 | 0.77 | 0.89 | **0.91** |
| Soil microbiome | 88 | 0.82 | 0.80 | 0.74 | 0.73 | 0.78 | **0.85** |
| Stem-cell differentiation | 421 | 0.50 | 0.50 | 0.46 | 0.44 | 0.71 | **0.83** |
| Mean |  | 0.56 | 0.52 | 0.62 | 0.58 | 0.77 | 0.83 |

**Table S6:** Label accuracy, all cases. Leave-one-out accuracy of the 10 nearest neighbors on the map.

| Dataset | Points | t-SNE | UMAP | PaCMAP | LocalMAP | PCA | AnchorMap |
|---|---|---|---|---|---|---|---|
| 1000 Genomes | 3,450 | **0.91** | 0.89 | 0.90 | **0.91** | 0.62 | 0.90 |
| Bone marrow, mass cytometry | 53,173 | **0.99** | 0.98 | 0.98 | 0.98 | 0.65 | **0.99** |
| Brain organoids over time | 20,272 | **0.98** | 0.97 | 0.96 | 0.97 | 0.66 | **0.98** |
| Brain tumors, methylation | 2,801 | 0.95 | 0.94 | 0.95 | **0.96** | 0.32 | **0.96** |
| Cell cycle | 288 | **0.75** | 0.72 | 0.69 | 0.69 | 0.69 | 0.40 |
| Cortex and hippocampus, 10x | 98,554 | **0.79** | 0.73 | 0.68 | 0.74 | 0.06 | 0.78 |
| Cortex and hippocampus, SMART-seq | 73,347 | **0.98** | **0.98** | **0.98** | **0.98** | 0.49 | **0.98** |
| Cortical neurons by birth date | 2,756 | **0.68** | 0.65 | 0.63 | 0.66 | 0.42 | 0.67 |
| Developing mouse brain | 117,531 | **0.42** | 0.29 | 0.25 | 0.30 | 0.03 | 0.41 |
| Embryoid bodies over time | 16,821 | **0.83** | 0.77 | 0.76 | 0.78 | 0.61 | **0.83** |
| Embryonic forebrain | 1,711 | 0.84 | 0.84 | **0.85** | **0.85** | 0.79 | 0.84 |
| Hippocampal interneurons | 3,663 | **0.96** | **0.96** | **0.96** | **0.96** | 0.84 | **0.96** |
| Human Genome Diversity Panel | 929 | **0.55** | 0.50 | 0.52 | 0.52 | 0.45 | 0.52 |
| Human bone marrow | 30,672 | **0.85** | 0.84 | **0.85** | **0.85** | 0.43 | 0.84 |
| Human brain regions | 893 | **0.68** | 0.65 | 0.65 | 0.66 | 0.42 | 0.67 |
| Human midbrain | 33,794 | **0.81** | 0.79 | 0.77 | 0.79 | 0.44 | **0.81** |
| Human temporal cortex | 15,603 | **0.94** | 0.93 | 0.93 | 0.93 | 0.33 | **0.94** |
| Hypothalamus, 10x | 41,580 | **0.81** | 0.74 | 0.66 | 0.76 | 0.17 | 0.80 |
| Hypothalamus, SMART-seq | 3,850 | **0.91** | **0.91** | 0.90 | 0.90 | 0.36 | **0.91** |
| Influenza H3N2, 2016–2018 | 1,523 | **0.99** | 0.98 | 0.98 | **0.99** | 0.95 | 0.98 |
| Influenza H3N2, 2018–2020 | 1,073 | **0.99** | 0.98 | **0.99** | **0.99** | 0.94 | 0.98 |
| Keyboard microbiome | 99 | **1.00** | **1.00** | **1.00** | **1.00** | **1.00** | **1.00** |
| Motor cortex, MERFISH, all slices | 280,327 | **0.97** | 0.96 | 0.95 | 0.96 | 0.60 | 0.96 |
| Motor cortex, MERFISH, one slice | 6,963 | **0.95** | **0.95** | 0.94 | **0.95** | 0.58 | **0.95** |
| Motor cortex, Patch-seq | 1,227 | **0.93** | 0.90 | 0.90 | 0.91 | 0.51 | 0.92 |
| Mouse cortex | 23,822 | **0.91** | 0.90 | 0.89 | 0.90 | 0.21 | **0.91** |
| Mouse embryo, day 8.5 | 6,205 | 0.93 | 0.93 | **0.94** | **0.94** | 0.60 | 0.93 |
| Mouse nervous system | 159,976 | **0.85** | 0.82 | 0.79 | 0.82 | 0.23 | 0.84 |
| Mouse visual cortex | 1,727 | **0.84** | 0.82 | 0.82 | 0.82 | 0.31 | **0.84** |
| Prefrontal cortex, Visium | 3,611 | 0.74 | 0.73 | **0.75** | **0.75** | 0.54 | 0.73 |
| Rat hippocampus recording | 10,178 | **0.32** | 0.30 | 0.31 | **0.32** | 0.20 | **0.32** |
| SARS-CoV-2, 2020–2022 | 1,736 | 0.69 | 0.69 | 0.68 | **0.70** | 0.62 | 0.68 |
| SARS-CoV-2, 2022–2023 | 2,464 | **0.51** | 0.50 | 0.50 | **0.51** | 0.48 | 0.50 |
| Simulated hierarchy | 62,500 | **1.00** | **1.00** | **1.00** | **1.00** | 0.73 | **1.00** |
| Stem-cell differentiation | 421 | 0.85 | 0.84 | 0.83 | 0.83 | **0.87** | 0.83 |
| Mean |  | 0.83 | 0.81 | 0.81 | 0.82 | 0.52 | 0.82 |

**Table S7:** Dataset-level paired differences relative to t-SNE. Each difference is AnchorMap minus t-SNE on the same dataset; literature-case scores are averaged across runs first. The interquartile range (IQR) describes variation across datasets, not a confidence interval. The final three columns count differences above 0.01, within [−0.01, 0.01], and below −0.01. This threshold is descriptive; for neighbor retention, 0.01 is one percentage point. Group distances use Pearson correlation, point distances use Spearman correlation.

| Collection and measure | *n* | Mean | Median | IQR | > 0.01 | Within | < −0.01 |
|---|---|---|---|---|---|---|---|
| Literature: group distances | 33 | 0.252 | 0.246 | 0.098 to 0.360 | 31 | 2 | 0 |
| Literature: neighbors kept | 36 | 0.001 | 0.001 | -0.011 to 0.005 | 7 | 19 | 10 |
| General: point distances | 71 | 0.269 | 0.236 | 0.167 to 0.339 | 71 | 0 | 0 |
| General: neighbors kept | 71 | 0.006 | -0.000 | -0.009 to 0.007 | 17 | 39 | 15 |

**Table S8:** The measures used by the critics themselves. Each was re-implemented from the paper or its published code and applied to the same maps (run 0). An arrow marks measures for which lower is better; the best value is bold.

| Paper | Dataset | Measure | t-SNE | UMAP | PCA | Anch. |
|---|---|---|---|---|---|---|
| (*67*) | Keyboard microbiome | LDA training accuracy, host subject | **1.00** | **1.00** | 0.99 | **1.00** |
| (*67*) | Keyboard microbiome | LDA training accuracy, sample type within subject | 0.85 | 0.91 | 0.84 | **0.93** |
| (*67*) | Keyboard microbiome | Silhouette score by host subject | 0.67 | **0.92** | 0.65 | 0.59 |
| (*67*) | Soil microbiome | Absolute Spearman correlation of pH with axis 1 of the PCA-rotated map | 0.92 | 0.92 | **0.93** | **0.93** |
| (*61*) | Human Genome Diversity Panel | *R*<sup>2</sup> of pairwise map distance on geographic distance, Eurasian individuals | **0.61** | 0.47 | 0.56 | 0.59 |
| (*18*) | Brain organoids over time | KNN recall | 0.38 | 0.23 | 0.03 | **0.39** |
| (*4*) | Developing mouse brain | Accuracy of cell-type prediction from 50 nearest neighbors, 30% held out | **0.40** | 0.31 | 0.04 | **0.40** |
| (*4*) | Motor cortex, MERFISH, all slices | Jaccard distance of 30-NN sets to ambient ↓ | **0.93** | 0.96 | 0.98 | **0.93** |
| (*4*) | Motor cortex, MERFISH, all slices | Cell-type neighbor-ranking Kendall tau, mean over types | 0.32 | 0.30 | 0.36 | **0.60** |
| (*4*) | Motor cortex, MERFISH, all slices | Inter-type distance correlation | 0.58 | 0.56 | 0.62 | **0.74** |
| (*4*) | Motor cortex, MERFISH, all slices | Intra-type distance correlation | −0.29 | −0.14 | **0.70** | 0.52 |
| (*4*) | Mouse embryo, day 8.5 | Jaccard distance of 30-NN sets to ambient ↓ | **0.79** | 0.82 | 0.94 | 0.80 |
| (*4*) | Mouse embryo, day 8.5 | Cell-type neighbor-ranking Kendall tau, mean over types | 0.35 | 0.35 | 0.52 | **0.60** |
| (*4*) | Mouse embryo, day 8.5 | Inter-type distance correlation | 0.74 | 0.65 | 0.78 | **0.91** |
| (*4*) | Mouse embryo, day 8.5 | Intra-type distance correlation | 0.39 | 0.35 | **0.81** | 0.68 |
| (*4*) | Motor cortex, MERFISH, one slice | Jaccard distance of 30-NN sets to ambient ↓ | **0.73** | 0.78 | 0.94 | 0.74 |
| (*4*) | Motor cortex, MERFISH, one slice | Cell-type neighbor-ranking Kendall tau, mean over types | 0.35 | 0.39 | 0.37 | **0.64** |
| (*4*) | Motor cortex, MERFISH, one slice | Inter-type distance correlation | 0.60 | 0.60 | 0.60 | **0.76** |
| (*4*) | Motor cortex, MERFISH, one slice | Intra-type distance correlation | −0.18 | −0.07 | **0.58** | 0.36 |
| (*4*) | Hypothalamus, SMART-seq | Jaccard distance of 30-NN sets to ambient ↓ | **0.71** | 0.74 | 0.94 | 0.72 |
| (*4*) | Hypothalamus, SMART-seq | Cell-type neighbor-ranking Kendall tau, mean over types | 0.54 | 0.55 | 0.55 | **0.65** |
| (*4*) | Hypothalamus, SMART-seq | Inter-type distance correlation | 0.57 | 0.54 | 0.66 | **0.84** |
| (*4*) | Hypothalamus, SMART-seq | Intra-type distance correlation | 0.28 | 0.49 | 0.56 | **0.66** |
| (*34*) | Embryonic forebrain | Mean Jaccard distance of 150-NN sets (L1) to the count matrix ↓ | **0.72** | **0.72** | 0.75 | **0.72** |
| (*9*) | Simulated hierarchy | SVM (RBF) accuracy | **1.00** | **1.00** | 0.74 | **1.00** |
| (*9*) | Simulated hierarchy | Centroid distance correlation, Spearman | 0.55 | 0.04 | **0.89** | **0.89** |
| (*9*) | Simulated hierarchy | Distance Spearman correlation, 1,000 points | 0.55 | 0.04 | **0.89** | **0.89** |
| (*9*) | Simulated hierarchy | K-nearest classes preservation, k = 10 | 0.32 | 0.13 | **0.54** | 0.53 |
| (*9*) | Simulated hierarchy | KNN accuracy, k = 5 | **1.00** | **1.00** | 0.72 | **1.00** |
| (*9*) | Simulated hierarchy | Neighborhood preserved, k = 30 | **0.16** | 0.08 | 0.06 | **0.16** |
| (*9*) | Simulated hierarchy | Random triplet accuracy | 0.71 | 0.51 | **0.87** | 0.84 |
| (*9*) | Human bone marrow | SVM (RBF) accuracy | **0.84** | 0.83 | 0.46 | 0.82 |
| (*9*) | Human bone marrow | Centroid distance correlation, Spearman | 0.48 | 0.56 | **0.84** | 0.80 |
| (*9*) | Human bone marrow | Distance Spearman correlation, 1,000 points | 0.53 | 0.65 | 0.69 | **0.88** |
| (*9*) | Human bone marrow | K-nearest classes preservation, k = 7 | 0.60 | 0.59 | 0.54 | **0.68** |
| (*9*) | Human bone marrow | KNN accuracy, k = 5 | **0.85** | 0.83 | 0.42 | 0.83 |
| (*9*) | Human bone marrow | Neighborhood preserved, k = 30 | 0.16 | 0.10 | 0.02 | **0.17** |
| (*9*) | Human bone marrow | Random triplet accuracy | 0.70 | 0.75 | 0.73 | **0.78** |
| (*3*) | Mouse cortex | CPD | 0.55 | 0.62 | **0.91** | **0.91** |
| (*3*) | Mouse cortex | KNC | 0.62 | **0.64** | 0.47 | 0.62 |
| (*3*) | Mouse cortex | KNN | **0.45** | 0.22 | 0.02 | **0.45** |
| (*64*) | Bone marrow, mass cytometry | Pearson correlation of pairwise cell dis-tances, 10,000 random cells | 0.64 | 0.66 | **0.92** | 0.90 |
| (*5*) | Motor cortex, MERFISH, all slices | KNN accuracy | **0.97** | 0.96 | 0.60 | 0.96 |
| (*5*) | Motor cortex, MERFISH, all slices | KNN recall | **0.07** | 0.02 | 0.00 | **0.07** |
| (*5*) | Motor cortex, MERFISH, all slices | Max AMI across HDBSCAN parameters | **0.85** | 0.83 | 0.52 | 0.78 |
| (*5*) | Motor cortex, MERFISH, all slices | Silhouette coefficient | 0.28 | **0.55** | −0.01 | 0.24 |
| (*5*) | Mouse embryo, day 8.5 | KNN accuracy | **0.93** | **0.93** | 0.61 | **0.93** |
| (*5*) | Mouse embryo, day 8.5 | KNN recall | **0.22** | 0.16 | 0.03 | **0.22** |
| (*5*) | Mouse embryo, day 8.5 | Max AMI across HDBSCAN parameters | 0.79 | **0.80** | 0.51 | 0.79 |
| (*5*) | Mouse embryo, day 8.5 | Silhouette coefficient | 0.36 | **0.41** | 0.02 | 0.26 |
| (*5*) | Motor cortex, MERFISH, one slice | KNN accuracy | **0.95** | **0.95** | 0.59 | **0.95** |
| (*5*) | Motor cortex, MERFISH, one slice | KNN recall | 0.30 | 0.21 | 0.04 | **0.31** |
| (*5*) | Motor cortex, MERFISH, one slice | Max AMI across HDBSCAN parameters | **0.83** | 0.81 | 0.48 | 0.79 |
| (*5*) | Motor cortex, MERFISH, one slice | Silhouette coefficient | 0.41 | **0.50** | −0.02 | 0.33 |
| (*5*) | Hypothalamus, SMART-seq | KNN accuracy | **0.91** | **0.91** | 0.37 | **0.91** |
| (*5*) | Hypothalamus, SMART-seq | KNN recall | **0.34** | 0.24 | 0.04 | **0.34** |
| (*5*) | Hypothalamus, SMART-seq | Max AMI across HDBSCAN parameters | 0.69 | **0.79** | 0.42 | 0.73 |
| (*5*) | Hypothalamus, SMART-seq | Silhouette coefficient | 0.27 | **0.31** | −0.12 | 0.22 |
| (*50*) | Cell cycle | Kendall's tau, map centered first (our vari-ant) | 0.11 | 0.10 | **0.20** | 0.14 |
| (*50*) | Cell cycle | Median silhouette index | 0.17 | −0.03 | **0.20** | −0.05 |
| (*50*) | Stem-cell differentiation | Kendall's tau, map centered first (our vari-ant) | **0.88** | **0.88** | 0.83 | 0.80 |
| (*50*) | Stem-cell differentiation | Median silhouette index | **0.38** | **0.38** | 0.28 | 0.15 |
| (*40*) | Influenza H3N2, 2016–2018 | *R*<sup>2</sup> of Euclidean map distance on genetic (Hamming) distance | 0.33 | 0.13 | 0.75 | **0.86** |
| (*40*) | Influenza H3N2, 2016–2018 | Normalized VI of HDBSCAN clusters vs clade membership ↓ | 0.11 | 0.15 | **0.10** | **0.10** |
| (*40*) | Influenza H3N2, 2018–2020 | *R*<sup>2</sup> of Euclidean map distance on genetic (Hamming) distance | 0.34 | 0.09 | 0.90 | **0.93** |
| (*40*) | Influenza H3N2, 2018–2020 | Normalized VI of HDBSCAN clusters vs clade membership ↓ | 0.13 | 0.15 | **0.08** | 0.15 |
| (*40*) | SARS-CoV-2, 2020–2022 | *R*<sup>2</sup> of Euclidean map distance on genetic (Hamming) distance | 0.33 | 0.16 | 0.35 | **0.48** |
| (*40*) | SARS-CoV-2, 2020–2022 | Normalized VI of HDBSCAN clusters vs Nextstrain clade ↓ | **0.15** | **0.15** | 0.23 | 0.19 |
| (*40*) | SARS-CoV-2, 2022–2023 | *R*<sup>2</sup> of Euclidean map distance on genetic (Hamming) distance | **0.20** | 0.16 | **0.20** | 0.19 |
| (*40*) | SARS-CoV-2, 2022–2023 | Normalized VI of HDBSCAN clusters vs Nextstrain clade ↓ | 0.22 | **0.20** | 0.21 | 0.27 |
| (*48*) | Bone marrow, mass cytometry | Pearson correlation of gate-centroid dis-tances | 0.53 | 0.36 | 0.68 | **0.81** |
| (*37*) | Human brain regions | Pearson R of map distance on expression distance, all pairs | 0.56 | 0.53 | 0.72 | **0.84** |

**Table S9:** General benchmark, means over 71 datasets. Every method at its default settings, one run. LCMC, neighbors kept, trustworthiness and continuity measure the neighborhoods; distance correlation, DEMaP and class-center order measure the arrangement at long range. Class-center order is defined on the 55 datasets with at least three true classes. TorchDR is available at https://github.com/TorchDR/TorchDR.

|  | LCMC | Neighbors | Trustw. | Contin. | Distances | DEMaP | Centers |
|---|---|---|---|---|---|---|---|
| AnchorMap | **0.483** | **0.476** | 0.957 | 0.960 | **0.771** | **0.722** | **0.839** |
| DREAMS (*23*) | 0.455 | 0.463 | 0.961 | 0.957 | 0.617 | 0.629 | 0.808 |
| t-SNE (*16*) | 0.470 | 0.471 | **0.962** | 0.959 | 0.501 | 0.589 | 0.685 |
| t-SNE (cuML) (*77*) | 0.389 | 0.408 | 0.923 | 0.939 | 0.433 | 0.521 | 0.493 |
| UMAP (*17*) | 0.329 | 0.354 | 0.938 | 0.962 | 0.446 | 0.586 | 0.585 |
| UMAP (cuML) (*77*) | 0.339 | 0.361 | 0.936 | 0.965 | 0.448 | 0.608 | 0.629 |
| UMAP (TorchDR) | 0.358 | 0.378 | 0.941 | **0.966** | 0.497 | 0.608 | 0.713 |
| PaCMAP (*25*) | 0.303 | 0.328 | 0.932 | 0.955 | 0.519 | 0.593 | 0.732 |
| LocalMAP (*26*) | 0.346 | 0.372 | 0.946 | 0.949 | 0.490 | 0.542 | 0.704 |
| TriMap (*21*) | 0.289 | 0.315 | 0.926 | 0.958 | 0.557 | 0.623 | 0.773 |
| PHATE (*10*) | 0.231 | 0.240 | 0.875 | 0.954 | 0.458 | 0.575 | 0.656 |
| UMATO (*22*) | 0.201 | 0.225 | 0.892 | 0.949 | 0.633 | 0.643 | 0.774 |
| PCA | 0.122 | 0.132 | 0.824 | 0.937 | 0.695 | 0.628 | 0.812 |

**Table S10:** General benchmark, neighbors kept on each of the 71 datasets. Share of the 10 nearest neighbors in the data that are among the 10 nearest on the map. Best value in bold. The cuML and TorchDR versions of t-SNE and UMAP and TriMap are in Table S9 only.

| Dataset | t-SNE | UMAP | PaCMAP | LocalMAP | PHATE | UMATO | DREAMS | PCA | AnchorMap |
|---|---|---|---|---|---|---|---|---|---|
| artificial-characters | **0.74** | 0.65 | 0.62 | 0.64 | 0.43 | 0.41 | 0.73 | 0.26 | 0.72 |
| Bioresponse | 0.46 | 0.39 | 0.36 | 0.41 | 0.32 | 0.17 | 0.45 | 0.08 | **0.54** |
| Clusters of unequal density | **0.12** | 0.02 | 0.02 | 0.03 | 0.02 | 0.02 | 0.09 | 0.01 | **0.12** |
| cardiotocography | **0.65** | 0.50 | 0.50 | 0.57 | 0.39 | 0.30 | **0.65** | 0.16 | **0.65** |
| christine | 0.25 | 0.10 | 0.08 | 0.10 | 0.08 | 0.04 | 0.24 | 0.03 | **0.26** |
| CIFAR-10, ResNet-50 features | **0.19** | 0.10 | 0.08 | 0.10 | 0.05 | 0.07 | 0.18 | 0.01 | **0.19** |
| CIFAR-10, CLIP ViT-B/32 features | **0.23** | 0.13 | 0.10 | 0.14 | 0.09 | 0.09 | **0.23** | 0.02 | **0.23** |
| cnae-9 | 0.22 | 0.26 | 0.17 | 0.20 | 0.15 | 0.07 | 0.21 | 0.05 | **0.30** |
| COIL-20, object photographs | **0.80** | 0.65 | 0.71 | 0.73 | 0.37 | 0.38 | **0.80** | 0.36 | **0.80** |
| Forest cover types | **0.59** | 0.47 | 0.43 | 0.49 | 0.25 | 0.36 | 0.57 | 0.07 | 0.57 |
| Devnagari-Script | **0.39** | 0.26 | 0.23 | 0.30 | 0.17 | 0.11 | **0.39** | 0.02 | **0.39** |
| Digits, 8 x 8 pixels | 0.58 | 0.43 | 0.44 | 0.50 | 0.32 | 0.28 | **0.59** | 0.12 | 0.58 |
| dilbert | 0.52 | 0.30 | 0.31 | 0.39 | 0.30 | 0.12 | 0.51 | 0.04 | **0.54** |
| CIFAR-100, DINOv2-small features | 0.33 | 0.26 | 0.21 | 0.26 | 0.16 | 0.22 | 0.33 | 0.02 | **0.37** |
| eeg-eye-state | **0.52** | 0.30 | 0.23 | 0.27 | 0.14 | 0.17 | 0.38 | 0.06 | 0.51 |
| emnist_balanced | 0.29 | 0.16 | 0.16 | 0.21 | 0.07 | 0.06 | 0.29 | 0.02 | **0.30** |
| Fashion-MNIST | **0.33** | 0.21 | 0.19 | 0.24 | 0.15 | 0.15 | 0.32 | 0.05 | **0.33** |
| first-order-theorem-proving | **0.74** | 0.59 | 0.57 | 0.60 | 0.47 | 0.40 | 0.72 | 0.34 | **0.74** |
| gas-drift | **0.75** | 0.63 | 0.63 | 0.64 | 0.46 | 0.52 | 0.74 | 0.38 | 0.74 |
| Clusters on a line | **0.12** | 0.02 | 0.02 | 0.03 | 0.02 | 0.02 | 0.09 | 0.02 | **0.12** |
| har | 0.39 | 0.21 | 0.21 | 0.25 | 0.17 | 0.11 | 0.38 | 0.04 | **0.43** |
| Hierarchy with rare groups | **0.07** | 0.03 | 0.03 | 0.04 | 0.03 | 0.04 | 0.06 | 0.03 | **0.07** |
| Indian_pines | 0.27 | 0.11 | 0.09 | 0.09 | 0.08 | 0.08 | 0.27 | 0.07 | **0.28** |
| ionosphere | **0.54** | 0.46 | 0.43 | 0.44 | 0.42 | 0.30 | 0.53 | 0.41 | 0.53 |
| isolet | 0.40 | 0.20 | 0.19 | 0.26 | 0.17 | 0.13 | 0.39 | 0.03 | **0.42** |
| JapaneseVowels | 0.54 | 0.33 | 0.28 | 0.36 | 0.23 | 0.16 | 0.53 | 0.04 | **0.55** |
| Kuzushiji-MNIST | **0.33** | 0.23 | 0.21 | 0.26 | 0.16 | 0.15 | 0.32 | 0.02 | **0.33** |
| letter | **0.63** | 0.50 | 0.45 | 0.52 | 0.32 | 0.30 | 0.62 | 0.07 | 0.62 |
| AG News, Qwen3-Embedding-0.6B | 0.39 | 0.35 | 0.25 | 0.33 | 0.19 | 0.23 | 0.38 | 0.02 | **0.44** |
| Banking77, Qwen3-Embedding-0.6B | 0.59 | 0.48 | 0.45 | 0.48 | 0.35 | 0.40 | 0.58 | 0.05 | **0.63** |
| DBpedia, Qwen3-Embedding-0.6B | 0.23 | 0.17 | 0.13 | 0.17 | 0.11 | 0.14 | 0.23 | 0.02 | **0.29** |
| Emotion, Qwen3-Embedding-0.6B | 0.22 | 0.15 | 0.07 | 0.08 | 0.05 | 0.05 | 0.21 | 0.01 | **0.28** |
| 20 Newsgroups, Qwen3-Embedding-0.6B | 0.30 | 0.23 | 0.16 | 0.23 | 0.13 | 0.14 | 0.30 | 0.02 | **0.37** |
| AG News, Qwen2.5-0.5B hidden states | 0.33 | 0.19 | 0.15 | 0.21 | 0.13 | 0.11 | 0.32 | 0.02 | **0.34** |
| madelon | 0.03 | 0.04 | 0.01 | 0.01 | 0.01 | 0.01 | 0.03 | 0.01 | **0.08** |
| MagicTelescope | **0.44** | 0.26 | 0.21 | 0.27 | 0.14 | 0.13 | **0.44** | 0.05 | **0.44** |
| Mammoth, point cloud | **0.79** | 0.63 | 0.61 | 0.70 | 0.51 | 0.43 | 0.78 | 0.41 | 0.78 |
| mfeat-factors | **0.58** | 0.45 | 0.45 | 0.47 | 0.31 | 0.30 | **0.58** | 0.14 | **0.58** |
| mfeat-pixel | **0.55** | 0.42 | 0.42 | 0.46 | 0.30 | 0.28 | **0.55** | 0.11 | **0.55** |
| MiceProtein | **0.76** | 0.61 | 0.65 | 0.71 | 0.52 | 0.24 | 0.74 | 0.15 | 0.72 |
| micro-mass | **0.53** | 0.43 | 0.43 | 0.48 | 0.34 | 0.22 | 0.52 | 0.24 | 0.47 |
| MNIST | **0.32** | 0.20 | 0.18 | 0.21 | 0.12 | 0.12 | 0.31 | 0.03 | 0.31 |
| 20 Newsgroups, word counts | 0.25 | 0.20 | 0.13 | 0.19 | 0.09 | 0.12 | 0.24 | 0.01 | **0.32** |
| Olivetti_Faces | **0.59** | 0.49 | 0.57 | 0.58 | 0.46 | 0.25 | **0.59** | 0.28 | 0.58 |
| optdigits | **0.49** | 0.33 | 0.28 | 0.35 | 0.23 | 0.19 | 0.48 | 0.06 | **0.49** |
| ozone-level-8hr | 0.39 | 0.27 | 0.21 | 0.23 | 0.18 | 0.17 | 0.39 | 0.13 | **0.40** |
| Blood cells, 10k | **0.28** | 0.14 | 0.12 | 0.14 | 0.10 | 0.10 | 0.27 | 0.04 | **0.28** |
| Blood cells, 3k | 0.20 | 0.10 | 0.07 | 0.10 | 0.06 | 0.06 | 0.20 | 0.04 | **0.21** |
| pendigits | **0.56** | 0.40 | 0.35 | 0.41 | 0.29 | 0.28 | **0.56** | 0.09 | **0.56** |
| one-hundred-plants-texture | **0.64** | 0.54 | 0.51 | 0.57 | 0.27 | 0.25 | **0.64** | 0.14 | **0.64** |
| qsar-biodeg | **0.63** | 0.53 | 0.53 | 0.55 | 0.38 | 0.26 | **0.63** | 0.19 | 0.61 |
| Linked rings | **0.67** | 0.50 | 0.42 | 0.50 | 0.43 | 0.45 | 0.66 | 0.47 | **0.67** |
| satimage | **0.47** | 0.32 | 0.27 | 0.33 | 0.24 | 0.19 | 0.46 | 0.14 | **0.47** |
| S-curve | **0.69** | 0.64 | 0.64 | 0.68 | 0.37 | 0.35 | **0.69** | 0.09 | 0.68 |
| segment | **0.73** | 0.63 | 0.58 | 0.62 | 0.44 | 0.48 | **0.73** | 0.15 | 0.72 |
| semeion | **0.51** | 0.38 | 0.39 | 0.42 | 0.26 | 0.20 | 0.50 | 0.09 | 0.50 |
| shuttle | **0.75** | 0.60 | 0.64 | 0.66 | 0.26 | 0.64 | 0.74 | 0.55 | 0.68 |
| spambase | **0.53** | 0.40 | 0.35 | 0.40 | 0.27 | 0.20 | 0.52 | 0.10 | **0.53** |
| Nested spheres | 0.05 | 0.02 | 0.02 | 0.03 | 0.01 | 0.02 | 0.04 | 0.01 | **0.06** |
| 20 Newsgroups, all-MiniLM-L6-v2 | 0.29 | 0.21 | 0.14 | 0.21 | 0.11 | 0.13 | 0.28 | 0.01 | **0.36** |
| steel-plates-fault | **0.67** | 0.56 | 0.52 | 0.57 | 0.30 | 0.35 | **0.67** | 0.16 | **0.67** |
| Swiss roll | **0.79** | 0.71 | 0.69 | 0.78 | 0.47 | 0.43 | 0.78 | 0.14 | 0.77 |
| texture | **0.59** | 0.46 | 0.41 | 0.45 | 0.30 | 0.26 | **0.59** | 0.18 | **0.59** |
| Torus | **0.58** | 0.45 | 0.39 | 0.56 | 0.32 | 0.37 | **0.58** | 0.32 | 0.57 |
| Branching tree | **0.99** | 0.86 | 0.90 | 0.94 | 0.45 | 0.93 | **0.99** | 0.96 | 0.98 |
| usps | 0.45 | 0.24 | 0.22 | 0.28 | 0.17 | 0.14 | 0.44 | 0.05 | **0.46** |
| vehicle | **0.61** | 0.55 | 0.48 | 0.52 | 0.32 | 0.28 | **0.61** | 0.25 | 0.60 |
| wall-robot-navigation | **0.76** | 0.61 | 0.60 | 0.63 | 0.47 | 0.42 | 0.75 | 0.18 | 0.75 |
| waveform-5000 | **0.21** | 0.05 | 0.03 | 0.02 | 0.02 | 0.03 | 0.20 | 0.02 | 0.20 |
| wdbc | **0.48** | 0.41 | 0.37 | 0.40 | 0.30 | 0.21 | 0.47 | 0.24 | 0.46 |
| yeast | **0.52** | 0.42 | 0.35 | 0.42 | 0.27 | 0.21 | **0.52** | 0.13 | 0.51 |
| Mean | 0.47 | 0.35 | 0.33 | 0.37 | 0.24 | 0.22 | 0.46 | 0.13 | 0.48 |

**Table S11:** General benchmark, distances on each of the 71 datasets. Spearman correlation between the distances of random pairs of points in the data and on the map.

| Dataset | t-SNE | UMAP | PaCMAP | LocalMAP | PHATE | UMATO | DREAMS | PCA | AnchorMap |
|---|---|---|---|---|---|---|---|---|---|
| artificial-characters | 0.58 | 0.30 | 0.50 | 0.52 | 0.29 | 0.79 | 0.68 | 0.79 | **0.84** |
| Bioresponse | 0.14 | 0.14 | 0.31 | 0.22 | 0.24 | 0.14 | 0.54 | 0.80 | **0.81** |
| Clusters of unequal density | 0.67 | 0.40 | 0.74 | 0.71 | 0.44 | 0.63 | 0.54 | 0.56 | **0.88** |
| cardiotocography | 0.52 | 0.52 | 0.56 | 0.56 | 0.44 | 0.71 | 0.64 | 0.73 | **0.85** |
| christine | 0.55 | 0.57 | 0.53 | 0.51 | 0.57 | 0.61 | 0.61 | 0.75 | **0.78** |
| CIFAR-10, ResNet-50 features | 0.46 | 0.42 | 0.43 | 0.37 | 0.43 | 0.46 | 0.48 | 0.54 | **0.59** |
| CIFAR-10, CLIP ViT-B/32 features | 0.53 | 0.60 | 0.64 | 0.55 | 0.68 | 0.65 | 0.64 | 0.70 | **0.71** |
| cnae-9 | 0.01 | −0.13 | 0.00 | −0.02 | 0.25 | 0.44 | 0.07 | 0.38 | **0.73** |
| COIL-20, object photographs | 0.50 | 0.14 | 0.44 | 0.44 | 0.22 | 0.74 | 0.72 | 0.80 | **0.82** |
| Forest cover types | 0.25 | 0.41 | 0.57 | 0.65 | 0.46 | 0.56 | 0.34 | 0.39 | **0.84** |
| Devnagari-Script | 0.34 | 0.38 | 0.36 | 0.29 | 0.43 | 0.46 | 0.38 | 0.55 | **0.64** |
| Digits, 8 x 8 pixels | 0.51 | 0.37 | 0.49 | 0.48 | 0.43 | 0.56 | 0.53 | 0.58 | **0.64** |
| dilbert | 0.42 | 0.37 | 0.38 | 0.38 | 0.45 | 0.58 | 0.68 | **0.81** | 0.77 |
| CIFAR-100, DINOv2-small features | 0.36 | 0.35 | 0.29 | 0.29 | 0.44 | 0.34 | 0.19 | 0.14 | **0.50** |
| eeg-eye-state | 0.72 | 0.86 | 0.84 | 0.81 | 0.34 | 0.86 | 0.80 | 0.82 | **0.89** |
| emnist_balanced | 0.22 | 0.17 | 0.10 | 0.06 | 0.22 | 0.26 | 0.29 | 0.42 | **0.67** |
| Fashion-MNIST | 0.65 | 0.59 | 0.59 | 0.55 | 0.62 | 0.84 | 0.80 | **0.87** | 0.85 |
| first-order-theorem-proving | 0.28 | 0.25 | 0.39 | 0.42 | 0.39 | 0.67 | 0.66 | 0.77 | **0.90** |
| gas-drift | 0.51 | 0.20 | 0.58 | 0.57 | 0.53 | 0.83 | 0.90 | **0.96** | 0.93 |
| Clusters on a line | 0.71 | 0.77 | 0.87 | 0.83 | 0.90 | **0.99** | 0.98 | **0.99** | 0.98 |
| har | 0.60 | 0.65 | 0.74 | 0.65 | 0.79 | 0.77 | 0.87 | **0.93** | 0.91 |
| Hierarchy with rare groups | 0.55 | 0.16 | 0.75 | 0.72 | 0.09 | 0.82 | 0.93 | 0.94 | **0.97** |
| Indian_pines | 0.83 | 0.86 | 0.95 | 0.96 | 0.94 | 0.98 | 0.97 | **0.99** | 0.97 |
| ionosphere | 0.47 | 0.43 | 0.49 | 0.51 | 0.45 | 0.20 | 0.47 | 0.59 | **0.83** |
| isolet | 0.63 | 0.64 | 0.70 | 0.64 | 0.66 | 0.69 | 0.67 | 0.74 | **0.80** |
| JapaneseVowels | 0.44 | 0.36 | 0.36 | 0.35 | 0.40 | 0.74 | 0.64 | **0.76** | 0.75 |
| Kuzushiji-MNIST | 0.32 | 0.33 | 0.37 | 0.34 | 0.39 | 0.48 | 0.34 | 0.50 | **0.61** |
| letter | 0.45 | 0.31 | 0.49 | 0.50 | 0.38 | 0.71 | 0.61 | **0.73** | 0.71 |
| AG News, Qwen3-Embedding-0.6B | 0.37 | 0.40 | 0.35 | 0.29 | 0.39 | 0.42 | 0.43 | **0.46** | 0.43 |
| Banking77, Qwen3-Embedding-0.6B | 0.41 | 0.32 | 0.45 | 0.45 | 0.40 | 0.53 | 0.44 | 0.49 | **0.63** |
| DBpedia, Qwen3-Embedding-0.6B | 0.38 | 0.39 | 0.38 | 0.35 | 0.37 | 0.42 | 0.40 | 0.41 | **0.44** |
| Emotion, Qwen3-Embedding-0.6B | 0.09 | 0.14 | −0.02 | −0.03 | 0.10 | 0.25 | 0.17 | 0.21 | **0.49** |
| 20 Newsgroups, Qwen3-Embedding-0.6B | 0.44 | 0.47 | 0.46 | 0.42 | 0.49 | 0.52 | 0.49 | 0.50 | **0.53** |
| AG News, Qwen2.5-0.5B hidden states | 0.56 | 0.55 | 0.49 | 0.45 | 0.61 | 0.59 | 0.64 | **0.72** | 0.70 |
| madelon | 0.21 | 0.13 | 0.24 | 0.23 | 0.21 | 0.21 | 0.22 | 0.25 | **0.44** |
| MagicTelescope | 0.62 | 0.69 | 0.64 | 0.50 | 0.74 | 0.87 | 0.82 | **0.89** | **0.89** |
| Mammoth, point cloud | 0.80 | 0.86 | 0.88 | 0.81 | 0.32 | 0.95 | 0.97 | **0.99** | 0.97 |
| mfeat-factors | 0.55 | 0.47 | 0.42 | 0.47 | 0.60 | 0.64 | 0.64 | 0.75 | **0.77** |
| mfeat-pixel | 0.54 | 0.48 | 0.48 | 0.49 | 0.58 | 0.63 | 0.62 | 0.69 | **0.72** |
| MiceProtein | 0.48 | 0.35 | 0.38 | 0.38 | 0.16 | 0.52 | 0.55 | **0.77** | 0.71 |
| micro-mass | 0.26 | 0.15 | 0.13 | 0.17 | 0.15 | 0.13 | 0.25 | 0.42 | **0.75** |
| MNIST | 0.33 | 0.31 | 0.31 | 0.30 | 0.27 | 0.49 | 0.37 | 0.49 | **0.63** |
| 20 Newsgroups, word counts | 0.18 | 0.21 | 0.22 | 0.20 | 0.21 | 0.26 | 0.17 | 0.15 | **0.32** |
| Olivetti_Faces | 0.65 | 0.68 | 0.50 | 0.40 | 0.49 | 0.74 | 0.70 | 0.82 | **0.83** |
| optdigits | 0.38 | 0.35 | 0.43 | 0.45 | 0.47 | 0.59 | 0.56 | 0.67 | **0.73** |
| ozone-level-8hr | 0.72 | 0.67 | 0.58 | 0.42 | 0.72 | 0.85 | 0.79 | **0.91** | 0.89 |
| Blood cells, 10k | 0.61 | 0.66 | 0.75 | 0.72 | 0.67 | 0.86 | 0.86 | 0.90 | **0.92** |
| Blood cells, 3k | 0.67 | 0.61 | 0.68 | 0.76 | 0.68 | 0.69 | 0.69 | 0.80 | **0.82** |
| pendigits | 0.65 | 0.51 | 0.73 | 0.71 | 0.67 | 0.82 | 0.79 | 0.84 | **0.86** |
| one-hundred-plants-texture | 0.54 | 0.48 | 0.50 | 0.44 | 0.61 | 0.55 | 0.60 | 0.63 | **0.82** |
| qsar-biodeg | 0.43 | 0.38 | 0.40 | 0.29 | 0.48 | 0.32 | 0.54 | 0.73 | **0.84** |
| Linked rings | 0.77 | 0.29 | 0.83 | 0.82 | −0.13 | 0.98 | 0.97 | **0.99** | 0.96 |
| satimage | 0.71 | 0.72 | 0.84 | 0.83 | 0.87 | 0.96 | 0.95 | **0.98** | 0.96 |
| S-curve | 0.77 | 0.62 | 0.91 | 0.84 | 0.60 | 0.89 | 0.93 | **0.97** | 0.93 |
| segment | 0.61 | 0.46 | 0.64 | 0.61 | 0.52 | 0.81 | 0.85 | 0.84 | **0.93** |
| semeion | 0.39 | 0.36 | 0.31 | 0.27 | 0.42 | 0.40 | 0.43 | 0.48 | **0.53** |
| shuttle | 0.56 | 0.10 | 0.70 | 0.73 | 0.08 | **0.96** | 0.88 | 0.89 | 0.93 |
| spambase | 0.38 | 0.33 | 0.30 | 0.34 | 0.54 | 0.34 | 0.43 | 0.57 | **0.79** |
| Nested spheres | −0.15 | 0.04 | −0.22 | −0.28 | 0.02 | **0.62** | −0.15 | −0.05 | 0.42 |
| 20 Newsgroups, all-MiniLM-L6-v2 | 0.35 | 0.39 | 0.36 | 0.32 | 0.37 | **0.42** | 0.36 | 0.36 | 0.39 |
| steel-plates-fault | 0.53 | 0.45 | 0.57 | 0.53 | 0.38 | 0.71 | 0.69 | 0.74 | **0.83** |
| Swiss roll | 0.61 | 0.44 | 0.75 | 0.71 | 0.34 | **0.86** | 0.82 | 0.85 | 0.84 |
| texture | 0.71 | 0.52 | 0.66 | 0.65 | 0.64 | 0.92 | 0.93 | **0.96** | 0.95 |
| Torus | 0.95 | **0.99** | **0.99** | 0.91 | 0.81 | **0.99** | 0.98 | **0.99** | 0.98 |
| Branching tree | 0.70 | 0.63 | 0.77 | 0.75 | 0.03 | **0.95** | 0.92 | 0.92 | 0.93 |
| usps | 0.35 | 0.29 | 0.26 | 0.25 | 0.23 | 0.46 | 0.50 | 0.71 | **0.81** |
| vehicle | 0.83 | 0.77 | 0.70 | 0.63 | 0.87 | 0.83 | 0.86 | **0.93** | **0.93** |
| wall-robot-navigation | 0.43 | 0.50 | 0.52 | 0.48 | 0.50 | 0.69 | 0.69 | 0.75 | **0.81** |
| waveform-5000 | 0.67 | 0.70 | 0.72 | 0.60 | 0.70 | 0.70 | 0.70 | **0.77** | 0.74 |
| wdbc | 0.69 | 0.67 | 0.67 | 0.65 | 0.74 | 0.54 | 0.68 | **0.90** | 0.88 |
| yeast | 0.64 | 0.71 | 0.68 | 0.59 | 0.75 | 0.59 | 0.67 | 0.73 | **0.84** |
| Mean | 0.50 | 0.45 | 0.52 | 0.49 | 0.46 | 0.63 | 0.62 | 0.69 | 0.77 |

**Table S12:** Sources of the 71 datasets of the general benchmark. OpenML sets carry their name on openml.org (version 1). Points and variables are those embedded: identical rows and constant variables were removed from the OpenML sets and some large sets were subsampled. Classes of the S-curve, Swiss roll, mammoth and torus are bands of position.

| Dataset | Source | Points | Variables | Classes |
|---|---|---|---|---|
| 20 Newsgroups, all-MiniLM-L6-v2 | scikit-learn | 18,221 | 384 | 20 |
| 20 Newsgroups, Qwen3-Embedding-0.6B | scikit-learn | 18,221 | 1,024 | 20 |
| 20 Newsgroups, word counts | scikit-learn; TF-IDF, 100 singular vectors | 18,279 | 100 | 20 |
| AG News, Qwen2.5-0.5B hidden states | Hugging Face, fancyzhx/ag_news | 30,000 | 896 | 4 |
| AG News, Qwen3-Embedding-0.6B | Hugging Face, fancyzhx/ag_news | 30,000 | 1,024 | 4 |
| artificial-characters | OpenML | 4,863 | 7 | 10 |
| Banking77, Qwen3-Embedding-0.6B | Hugging Face, mteb/banking77 | 13,069 | 1,024 | 77 |
| Bioresponse | OpenML | 3,751 | 1,776 | 2 |
| Blood cells, 10k | 10x Genomics, pbmc_10k_v3; 50 PCs | 11,769 | 50 | – |
| Blood cells, 3k | 10x Genomics; processed version of Scanpy, 50 PCs | 2,638 | 50 | 8 |
| cardiotocography | OpenML | 2,115 | 35 | 10 |
| christine | OpenML | 5,418 | 1,611 | 2 |
| CIFAR-10, CLIP ViT-B/32 features | CIFAR-10 images | 50,000 | 512 | 10 |
| CIFAR-10, ResNet-50 features | CIFAR-10 images | 60,000 | 2,048 | 10 |
| CIFAR-100, DINOv2-small features | CIFAR-100 images | 50,000 | 384 | 100 |
| cnae-9 | OpenML | 1,052 | 856 | 9 |
| COIL-20, object photographs | Columbia University, processed images | 1,440 | 16,384 | 20 |
| DBpedia, Qwen3-Embedding-0.6B | Hugging Face, fancyzhx/dbpedia_14 | 30,000 | 1,024 | 14 |
| Devnagari-Script | OpenML | 29,998 | 784 | 46 |
| Digits, 8 x 8 pixels | scikit-learn | 1,797 | 64 | 10 |
| dilbert | OpenML | 10,000 | 2,000 | 5 |
| eeg-eye-state | OpenML | 14,980 | 14 | 2 |
| emnist_balanced | OpenML | 40,000 | 720 | 47 |
| Emotion, Qwen3-Embedding-0.6B | Hugging Face, dair-ai/emotion | 16,000 | 1,024 | 6 |
| Fashion-MNIST | original files | 70,000 | 784 | 10 |
| first-order-theorem-proving | OpenML | 5,502 | 51 | 6 |
| Forest cover types | scikit-learn | 50,000 | 54 | 7 |
| gas-drift | OpenML | 13,910 | 128 | 6 |
| har | OpenML | 10,299 | 561 | 6 |
| Indian_pines | OpenML | 9,144 | 220 | 8 |
| ionosphere | OpenML | 350 | 33 | 2 |
| isolet | OpenML | 7,797 | 617 | 26 |
| JapaneseVowels | OpenML | 9,961 | 14 | 9 |
| Kuzushiji-MNIST | OpenML | 70,000 | 784 | 10 |
| letter | OpenML | 20,000 | 16 | 26 |
| madelon | OpenML | 2,600 | 500 | 2 |
| MagicTelescope | OpenML | 18,905 | 10 | 2 |
| Mammoth, point cloud | three-dimensional scan, distributed as JSON | 10,000 | 3 | 8 |
| mfeat-factors | OpenML | 1,994 | 216 | 10 |
| mfeat-pixel | OpenML | 1,994 | 240 | 10 |
| MiceProtein | OpenML | 1,080 | 77 | 8 |
| micro-mass | OpenML | 360 | 1,087 | 10 |
| MNIST | original files | 70,000 | 784 | 10 |
| Olivetti_Faces | OpenML | 400 | 4,096 | 40 |
| one-hundred-plants-texture | OpenML | 1,599 | 64 | 100 |
| optdigits | OpenML | 5,620 | 62 | 10 |
| ozone-level-8hr | OpenML | 2,526 | 72 | 2 |
| pendigits | OpenML | 10,992 | 16 | 10 |
| qsar-biodeg | OpenML | 1,052 | 41 | 2 |
| satimage | OpenML | 6,430 | 36 | 6 |
| segment | OpenML | 2,086 | 18 | 7 |
| semeion | OpenML | 1,593 | 256 | 10 |
| shuttle | OpenML | 58,000 | 9 | 7 |
| spambase | OpenML | 4,207 | 57 | 2 |
| steel-plates-fault | OpenML | 1,941 | 33 | 2 |
| texture | OpenML | 5,473 | 40 | 11 |
| usps | OpenML | 9,298 | 256 | 10 |
| vehicle | OpenML | 846 | 18 | 4 |
| wall-robot-navigation | OpenML | 5,456 | 24 | 4 |
| waveform-5000 | OpenML | 5,000 | 40 | 3 |
| wdbc | OpenML | 569 | 30 | 2 |
| yeast | OpenML | 1,453 | 8 | 10 |
| Branching tree | simulated, random paths | 24,000 | 100 | 12 |
| Clusters of unequal density | simulated | 20,000 | 50 | 8 |
| Clusters on a line | simulated | 20,000 | 50 | 10 |
| Hierarchy with rare groups | simulated | 100,000 | 50 | 24 |
| Linked rings | simulated, in 50 dimensions | 20,000 | 50 | 3 |
| Nested spheres | simulated, ten spheres inside a larger one | 20,000 | 101 | 11 |
| S-curve | simulated, scikit-learn | 20,000 | 3 | 8 |
| Swiss roll | simulated, scikit-learn | 20,000 | 3 | 8 |
| Torus | simulated, in 50 dimensions | 20,000 | 50 | 8 |

**Table S13:** Sources of the literature cases. “Complaint or test” names the paper that reports the problem, or whose measure is used, for this dataset; a dash marks datasets we added without a published complaint. Of the motor cortex, only the single slice was used there; the full set is our extension. The soil samples were a test of UMAP in the cited paper, not a complaint. Points are those left after the filtering of the study we followed; the developing mouse brain and the 10x atlas of cortex and hippocampus were subsampled within cell types. Groups with fewer than five points are not counted.

| Dataset | Points | Groups | Data | Complaint or test |
|---|---|---|---|---|
| 1000 Genomes | 3,450 | 26 | (*29*) | (*28*) |
| Bone marrow, mass cytometry | 53,173 | 23 | (*47*) | (*48*) |
| Brain organoids over time | 20,272 | 7 | (*44*) | (*18*) |
| Brain tumors, methylation | 2,801 | 91 | (*45*) | (*46*) |
| Cell cycle | 288 | 3 | (*65*) | (*50*) |
| Cortex and hippocampus, 10x | 98,554 | 385 | (*32*) | (*32*) |
| Cortex and hippocampus, SMART-seq | 73,347 | 42 | (*32*) | (*32*) |
| Cortical neurons by birth date | 2,756 | 12 | (*71*) | — |
| Developing mouse brain | 117,531 | 745 | (*58*) | (*4*) |
| Embryoid bodies over time | 16,821 | 5 | (*10*) | — |
| Embryonic forebrain | 1,711 | 7 | (*59*) | (*34*) |
| Hippocampal interneurons | 3,663 | 7 | (*60*) | (*60*) |
| Human Genome Diversity Panel | 929 | 54 | (*41*) | (*61*) |
| Human bone marrow | 30,672 | 27 | (*42*) | (*9*) |
| Human brain regions | 893 | 16 | (*38*) | (*37*) |
| Human midbrain | 33,794 | 90 | (*72*) | — |
| Human temporal cortex | 15,603 | 75 | (*39*) | — |
| Hypothalamus, 10x | 41,580 | 30 | (*62*) | (*4*) |
| Hypothalamus, SMART-seq | 3,850 | 28 | (*62*) | (*4*) |
| Influenza H3N2, 2016–2018 | 1,523 | 11 | (*40*) | (*40*) |
| Influenza H3N2, 2018–2020 | 1,073 | 10 | (*40*) | (*40*) |
| Keyboard microbiome | 99 | 3 | (*66*) | (*67*) |
| Motor cortex, MERFISH, all slices | 280,327 | 25 | (*57*) | (*4*) |
| Motor cortex, MERFISH, one slice | 6,963 | 25 | (*57*) | (*4*) |
| Motor cortex, Patch-seq | 1,227 | 9 | (*73*) | — |
| Mouse cortex | 23,822 | 132 | (*43*) | (*3*) |
| Mouse embryo, day 8.5 | 6,205 | 19 | (*63*) | (*4*) |
| Mouse nervous system | 159,976 | 265 | (*74*) | — |
| Mouse visual cortex | 1,727 | 49 | (*75*) | — |
| Prefrontal cortex, Visium | 3,611 | 7 | (*76*) | — |
| Rat hippocampus recording | 10,178 | 20 | (*68*) | (*69*) |
| SARS-CoV-2, 2020–2022 | 1,736 | 19 | (*40*) | (*40*) |
| SARS-CoV-2, 2022–2023 | 2,464 | 17 | (*40*) | (*40*) |
| Simulated hierarchy | 62,500 | 125 | (*9*) | (*9*) |
| Soil microbiome | 88 | – | (*70*) | (*67*) |
| Stem-cell differentiation | 421 | 5 | (*49*) | (*50*) |

### Supplementary Movie

**Movie S1. From sampling place to genome map.** 3,450 people from 26 populations of the 1000 Genomes Project (*29*) start at their sampling places on the world map and move to their positions on the AnchorMap of their genomes (Fig. 1H). Color shows ancestry, as in Fig. 1. Names in bold mark the ten populations that were sampled outside their ancestral region or have recent ancestry from several continents. The movement between the two layouts is interpolated and carries no meaning. File: movie_S1.mp4.

